# Antibody-Epitope-Masking May Explain How Germinal Centre Selection Can Be Stringent Yet Permissive

**DOI:** 10.64898/2026.12.21.775716

**Authors:** Amar Kumar Garg, Michael Meyer-Hermann

## Abstract

The generation of B cells and associated antibodies targeting diverse or conserved antigenic epitopes can provide broad immunity against fast-evolving viruses such as HIV, influenza and SARS-CoV-2. However, such immune responses can exhibit weaker antigen binding, causing them to be outcompeted in germinal centres (GCs), which are microanatomical sites where, through Darwinian-like selection, high affinity antigen-specific B cells are generated. Paradoxically, GCs support low affinity B cells, exemplified by the survival and clonal expansion of naive B cells that invade GCs a few days after their onset. In this work, using mathematical modelling, we show that stringent selection of GC B cells and antibody-epitope-masking can explain this contradiction. Based on this, our simulations recapitulate observations from multiple independent experiments and predict scenarios that can enable robust subdominant GC B cell responses, including those belonging to rare broadly neutralizing antibody lineages, thus having implications for designing vaccines with broad reactivity.

## INTRODUCTION

High affinity B cells and associated antibodies are crucial for immunity against pathogens such as viruses^1^ and are mainly generated through affinity maturation that occurs within microanatomical sites of secondary lymphoid organs called germinal centres (GCs)^2–7^. An important challenge for such immune responses is the targeting of fast-evolving pathogens, e.g., viruses like influenza, SARS-CoV-2 and HIV, as these can acquire mutations in their surface proteins, especially at sites targeted by antibodies (antigenic epitopes), thus supporting viral immune escape^8–12^. Therefore, in addition to affinity, the epitope specificity and clonal composition of B cells generated by the GC response are also crucial^7,13^. B cells and associated antibodies that bind to diverse antigenic epitopes can show improved targeting of viral mutants, as simultaneous escape mutations at the targeted sites would be needed for viral escape^14–19^. Moreover, multiple works have profiled rare B cell clones that can generate broadly neutralizing antibodies (bnAbs), which target highly conserved viral epitopes with exceptional potency^11,20–25^.

However, elicitation of B cell responses that target diverse or conserved epitopes is challenging, as natural infections and vaccinations can preferentially generate responses against a few epitopes that are prone to variation upon viral mutations^11,12,26^. Induction of bnAb-producing B cells is even harder, as it happens very rarely in natural infections and vaccines have so far been unable to achieve this in humans despite extensive research^22,27–32^. This hierarchical generation of B cell responses post exposure, where a restricted repertoire of B cell clones targeting a limited set of epitopes predominates, is commonly referred to as immunodominance^33–36^ and mitigating this phenomenon is an important challenge for vaccine design.

Immunodominance is partly a consequence of affinity maturation due to the associated selection of B cells with higher antigen-binding affinities^34,36^. Naive B cell clones targeting diverse or conserved epitopes can have weaker antigen-binding, making their GC responses inferior to other clones that target immunodominant epitopes^35,37–43^. These subdominant B cell responses can be rescued when their antigen-binding is improved, e.g., by making suitable antigenic modifications^24,39,41,44–46^. Thus, an ideal GC response that is capable of targeting multiple viral variants is paradoxically required to be both selective for affinity and permissive to such subdominant B cells. Notably, experimental evidence suggests that despite strong evidence for stringent affinity-based selection^47^, lower affinity B cells in the GC pool are frequently observed^48–50^. A striking example of this is the survival and affinity maturation of antigen-specific naive B cells that enter GCs after the initial seeding, i.e., a few days post GC onset (termed “invader B cells”) upon immunization with complex protein antigens^51–53^. Importantly, such invasion can occur despite invader B cells having lower antigen-binding affinities compared to already present GC B cells that were derived from clones that initially seeded the GC reaction (termed “GC founder B cells”). The above suggests that despite the overall selection pressure associated with affinity maturation, GCs may indeed be permissive to competitively disadvantaged B cells. However, a mechanistic basis for the survival of these cells is lacking, thus being an important unresolved problem. Addressing this will improve our understanding of interclonal competition between GC B cells, particularly in the context of immunodominance, as B cells that recognize diverse or conserved epitopes can be similarly disadvantaged during the GC reaction^24,34–36,39,41^ and potentially inform the design of vaccine strategies aimed at eliciting such responses.

To elucidate the simultaneous maturation of B cell clones with different competitiveness within GCs, we carefully considered the associated processes. Post antigen exposure, naive B cells within the follicles of secondary lymphoid organs compete for activation through the acquisition of antigen and CD4^+^ T cell signals^6,54–56^. Following this, activated B cells can establish GCs where, similar to the earlier stage, B cell survival requires affinity-dependent acquisition and subsequent internalisation of antigen presented on follicular dendritic cells (FDCs), followed by its presentation to T follicular helper (Tfh) cells^5,7^. Importantly, B cells that present higher amounts of antigen to Tfh cells, e.g., higher affinity B cells, preferentially receive signals that drive their proliferation^57–59^. As these proliferations within GCs occur with somatic hypermutation (SHM), some B cells may acquire improved affinities. The cyclic repetition of GC B cell selection with proliferations and mutations drives affinity maturation^4–7^.

As B cell survival in GCs requires antigen acquisition, increased antigen availability can strongly improve GC longevity and outputs (reviewed in^60–62^). One strategy to achieve this is to use escalating dose immunisation (ED), which mimics antigen kinetics in natural infections and involves delivering multiple immunizations with increasing antigen doses within a few days, e.g., the two-week ED involving 7 doses with exponentially increasing amounts of antigen spread over two weeks^60,63–67^. Another example is the two-dose ED immunisation involving two antigen doses containing 20% and 80% of the total antigen that are administered at days 0 and 7, respectively^68^. Both immunisations have been demonstrated to vastly improve antigen availability on FDCs and correspondingly improve the magnitude of GC responses, compared to bolus immunisation, despite the overall amount of antigen delivered being the same.

In addition to modulation by available antigen on FDCs, GC B cell responses are also subject to feedback from antibodies^69–71^, including those generated by concurrent GC-exiting plasma cells^72–74^. These antibodies can traffic into the GC and replace pre-existing lower affinity antibodies from antigen-containing immune complexes (ICs) on FDCs, thereby increasing immune-complex stability^70^. In addition, serum antibodies may also mask their cognate epitope on ICs. Both events effectively reduce B cell access to antigen^74–79^. These effects are subsequently referred to as antibody-epitope-masking (AEM).

Based on the above, we hypothesized that a B cell’s competitiveness or fitness within GCs, instead of being static, evolves dynamically over time. Initially, GC selection would be stringent, with the fittest B cell clones, i.e., those that efficiently acquire antigen and Tfh cell signaling (e.g., B cells with relatively higher affinities) dominating the GC. However, as a consequence of the GC reaction, plasma cells of shared clonality would emerge and generate antibodies. Once this antibody pool is substantial, AEM would limit antigen access to GC B cells with shared epitope specificities^72–74^. As this constraint would be absent for B cells targeting alternate epitopes that were initially subdominant due to subpar fitness, they would gain a competitive advantage^78^. Invader B cells specific for these epitopes would similarly benefit from AEM. Consequently, such subdominant B cell responses would be enhanced, provided GCs in the late phase contain sufficient FDC antigen. The use of ED strategies may be needed to achieve such antigen abundance, as these enable highly efficient antigen trafficking to FDCs^60,63–68^. Importantly, GC B cell affinity maturation is expected to remain robust, as overall selection based on the acquisition of antigen and Tfh cell signals would be intact.

We tested this selection framework using a multi-scale mathematical model that incorporated the trafficking of antigen to FDCs coupled with stochastic simulations of the GC reaction. The inherent biological complexity of GCs makes computational approaches a powerful approach for their systematic investigation. Several past works have successfully used such models to develop and test hypotheses on B cell selection^77,80–84^, AEM^85–89^, immunodominance^90^ and bnAb lineage evolution^74,78,91–93^. In this work, we modelled B cell responses by considering naive B cell clones characterized by predefined properties, such as antigen affinity, epitope specificity and clonal abundance (subsequently referred to as frequency). By suitably assigning these properties, a naive B cell repertoire with clones specific for immunodominant and subdominant epitopes, as well as those capable of establishing bnAb lineages, could be represented. Subsequently, we used our modelling framework to calculate the trafficking of antigen administered with bolus or ED immunisation strategies from systemic circulation to FDCs, based on which simulations of the GC reaction were performed. These simulations mechanistically recapitulated^94,95^ and synthesised observations from multiple independent experiments^51,53,64,65,72,73^, therefore validating our model. Finally, our simulations identified scenarios that are potentially permissive to the generation of subdominant B cell responses, thus having implications for designing improved vaccines.

## RESULTS

An *in silico* framework (Fig.1 was developed to simulate the generation of B cell responses following immunization. This framework contained two main modules: (i) antigen trafficking and (ii) the GC reaction (see STAR METHODS). The antigen trafficking module included the rapid appearance and clearance of free antigen from systemic circulation^62–64,66^, followed by IC formation through antigen-binding to low affinity natural IgMs (*IC*_nIgM_)^96–98^. These ICs were then transported to subcapsular macrophages (SCS-MΦ) within secondary lymph nodes (*IC*_SCM_), following which they were acquired by cognate naive B cells or transported to the FDC network (*IC*_FDC_)^99,100^. B cells that acquired ICs could activate and become GC founder B cells or short-lived extrafollicular plasma cells (*PC*_EF_)^6,56^. Naive B cell clones that were likely to acquire antigen (e.g., cells with high, physiologically relevant affinities (*K*_D_ > 0.01 *μ*M) or higher frequencies) were more likely to activate and thus, better represented in both plasma and GC B cell fates^55,72,94,101–103^. *PC*_EF_ could also generate antibodies (*Ab*_EF_) that could, based on earlier works, bind to available antigen, and thus amplify IC formation (*IC*_EF_) and consequently its trafficking to SCS-Mφ and FDCs^63,68^. Analogously, antibodies from GC-derived plasma cells (*Ab*_GC_) could also lead to IC formation (*IC*_GC_). These events were represented using ODE equations (eq. 1 to 10, see STAR METHODS) with parameter values that were assumed based on physiological considerations or, where possible, obtained from the literature (Table:S1).

**Figure 1:**
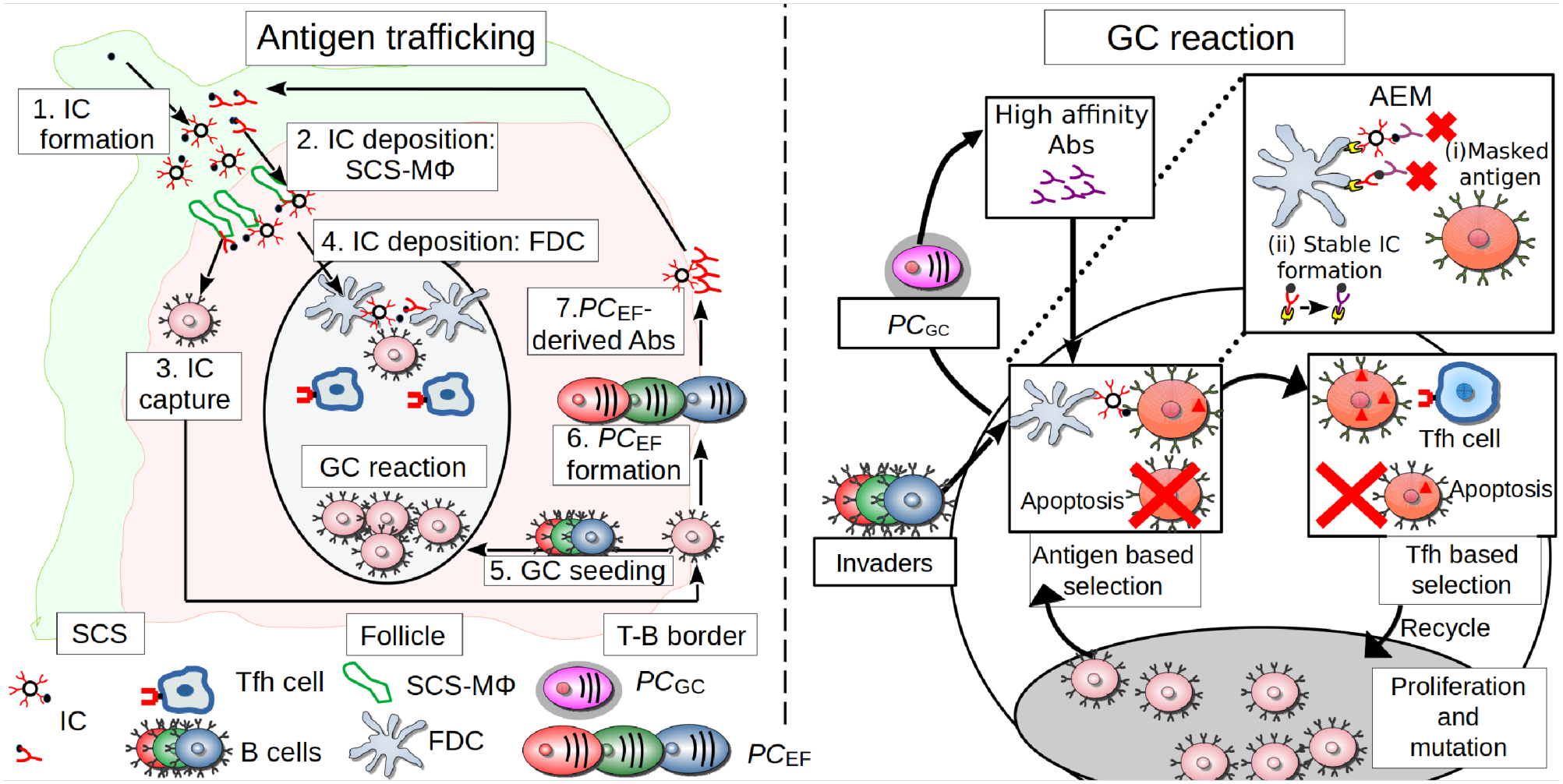
Model schematic of antigen trafficking and GC reaction post immunisation. (Left) Antigen trafficking module. 1. ICs are formed by free antigen and nIgMs or other antigen-specific antibodies. 2. SCS-Mφ can internalize and display ICs. 3. Cognate naive B cells acquire ICs. 4. ICs are transported to the FDC network. 5. Activated naive B cells can seed GCs or 6. become *PC*_EF_. Their clonal composition depends on their ability to acquire activation signals. 7. *PC*_EF_ generate antibodies that can also form ICs. (Right) GC reaction module: B cells cyclically compete for obtaining antigen and Tfh cell signalling, followed by proliferation with mutations leading to improved B cell affinities or affinity maturation. After the initial seeding, naive B cells can still enter and compete within GCs. GC-exiting plasma cells *PC*_GC_ produce higher affinity antibodies that can traffic back to GCs and mediate AEM, which reduces B cell access to antigen in an epitope-specific manner, either by direct masking or by forming more stable ICs. Acronyms used: AEM - antibody-epitope-masking; FDC - follicular dendritic cell; GC - germinal centre; IC - immune complex; nIgMs - natural IgMs; Tfh cell - T follicular helper cell; *PC*_EF_ - short-lived extrafollicular plasma cell; *PC*_GC_ - GC-derived plasma cell; SCS - subcapsular sinus; Mφ - macrophage.

The above events happen primarily before the establishment of productive GCs. Therefore, the associated outputs, namely the composition of GC founder B cells and the amount of antigen deposited on FDCs, served as inputs to the second module, which simulated the germinal centre (GC) reaction using a spatio-temporal agent-based model. This model represented the various constituent cell types, such as FDCs, B cells and Tfh cells, as objects with appropriate attributes that encode the biologically relevant cellular behaviour^78,82,104^. Examples of these attributes were: FDCs present antigen as ICs; Tfh cells signal to B cells with higher amounts of antigen^57,58^; B cells search for antigen and Tfh cell signals and proliferate with mutations upon success; selected B cells may start differentiation to plasma cells, leave the GC and generate antibodies^5,7,57,105,106^. Based on experimental data, such as from two-photon microscopy experiments^59,95,107,108^, the model incorporated GC morphology^4,109^, including its division between the light zone (LZ; where B cells compete for selection) and the dark zone (DZ; where B cells proliferate with mutations), chemokine gradients and associated B cell migration^110,111^. Additionally, antibodies generated by GC-exiting plasma cells could become both abundant and enriched for higher affinities over the course of the GC reaction and thus mediate AEM^70,72,73^. AEM was modelled by the blocking of epitopes based on the affinity and concentration of cognate antibodies. These antibodies may also form more stable ICs, which was phenomenologically represented by scaling down the probability of B cells acquiring antigen with the average antibody affinity^70,74,77,78^.

Experimentally, invader B cells, i.e., naive B cells that enter the LZ of productive GCs, have been noted to compete for FDC antigen like other GC B cells^95^. Upon successful antigen acquisition, invader B cells can participate and mature in the GC response^95,112^. We modelled this by including a constant flux of naive B cells in the GC LZ which initiated after the entry of founder B cells is complete. These invader B cells were then assigned clonotypes in proportion to clone-specific naive B cell frequencies, following which these cells attempted to acquire FDC antigen and Tfh signalling based on principles that were also imposed on other LZ GC B cells. Successful invader B cells then migrated to the DZ, where they proliferated just as other GC founder B cells. The simulations tracked the clonal origins of B cells and whether they entered the GC as early founders or late-stage invaders. Thus, by mechanistically capturing the various biological processes associated with the evolution of GC B cell responses, the above framework allowed comprehensive assessment of intraclonal B cell competition.

### Simulations recapitulate stringent selection seen for single epitope GC B cell responses

We first implemented the above framework to simulate B cell responses that target a singular antigenic epitope region, similar to responses generated by hapten-based antigens and other engineered epitope-focused immunogens^41,113,114^. To assess B cell interclonal competition, we assumed that the antigen-specific naive B cell repertoire was composed of a few distinct clones with differing properties (e.g., frequency and affinity) that modulated the cell’s competitiveness or fitness^34,36^. Comparable mouse models^45,46,55,94,95,115^ are widely used and generated through adoptive B cell transfers to achieve a naive B cell repertoire with precisely calibrated properties. Similar to experiments, these properties can be varied *in silico*, following which the evolution of B cell clonal lineages can be tracked^74^, allowing the elucidation of immunodominance patterns.

Accordingly, for model validation, we considered the experiments by Shih et al.^94^, as they assessed the interclonal competition between high and low affinity B cells following bolus immunisation with 4-hydroxy-3-nitrophenylacetyl–chicken *γ*-globulin (NP-CGG), focusing primarily on NP-specific B cells. Specifically, C57BL/6 mice received 2 × 10^7^ cells each of high (B1 − 8^hi^) and low affinity (B1 − 8^lo^) naive B cells one day prior to immunisation (Fig.2A). In addition, the mice also contained ∼ 1 endogenous NP-specific naive B cell per 5, 000 naive B cells (frequency: 1 in 5, 000)^116,117^. The affinities of these cells, in decreasing order as measured by their equilibrium dissociation constants, were 0.2 *μ*M (B1 − 8^hi^), 2 *μ*M (endogenous: B1 − 8) and 8 *μ*M (B1 − 8^lo^)^55,118^.

**Figure 2:**
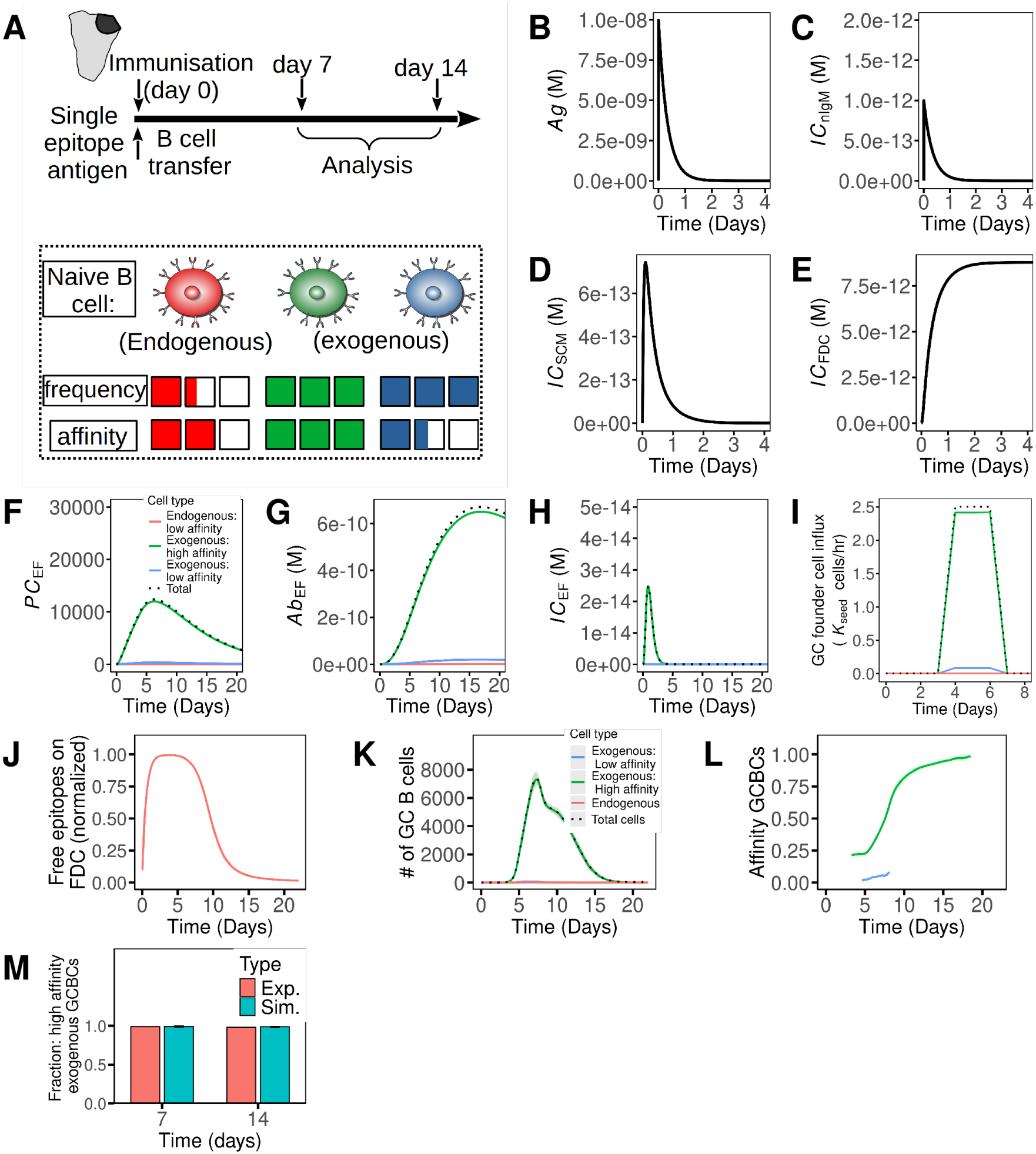
Dynamics of *in silico* antigen trafficking and GC B cell selection based on adoptive transfer experiments^94^ (single epitope setting). (A) Schematic of experiments from^94^, which were replicated *in silico*. Exogenous B cells with high (B1 − 8^hi^: 0.2 *μ*M) and low (B1 − 8^lo^:8 *μ*M) affinity were transferred (2 × 10^7^ cells each) into C57BL/6 mice and subsequently tracked following bolus immunisation with NP-CGG. Simulation outputs: (B) Free antigen in circulation,(C) ICs formed with nIgMs (*IC*_nIgM_), (D) ICs presented by SCS-Mφ (*IC*_SCM_), (E) ICs localised on FDCs (*IC*_FDC_), (F) Number of B cells in the extrafollicular plasma cell state (*PC*_EF_), (G) Antibodies generated by *PC*_EF_ (*Ab*_EF_), (H) ICs formed with *Ab*_EF_ (*IC*_EF_), (I) Influx rate of GC founder B cells (*K*_seed_). F-I also show the clone-specific partitions of the relevant variables. (J) Normalized free FDC epitopes over the course of the GC reaction, (K) Number of GC B cells, (L) Average affinity of GC B cells calculated as their average antigen binding probability (*b* in Eq.14), and (M) Fraction of GC B cells derived from high affinity exogenous cells (experimental data from^94^). Means (bars and lines) and standard deviations (shaded areas and error bars) were calculated across 48 simulations. Colored boxes in A represent classes of the frequencies and affinities of naive B cells and do not reflect actual values or scale.

Upon replicating the above experiment *in silico*, our simulation results, including the kinetics of antigen trafficking, were consistent with observations from several independent experiments. Specifically, free antigen entered and was removed rapidly from circulation (Fig. 2B; consistent with^63,64,66,68^) and was mainly retained as *IC*_nIgM_ (Fig. 2C; consistent with^96–98^). Following this, ICs transitioned to the *IC*_SCM_ compartment and rapidly deposited as *IC*_FDC_ within 3 days post immunisation (Fig. 2D and E; consistent with^66,68,100,119^). In addition, *PC*_EF_ (which generated *Ab*_EF_) peaked around 1 week post immunisation, following which they waned (Fig. 2F)^102,103^. *IC*_EF_ formed by *Ab*_EF_ was nominal as by the time sufficient *Ab*_EF_ were generated, free antigen was largely depleted (Fig. 2G and H).

Based on the kinetics of IC trafficking, the GC founder B cell influx was estimated as 2.5 cells per hour from day 3 to day 6 post immunisation, resulting in ∼ 180 founder B cells per GC (Fig. 2I), consistent with earlier experiments^49,112^. As higher affinity B cells are more likely to acquire antigen and associated Tfh cell signals, B1 − 8^hi^ B cells were better represented in both extrafollicular and GC founder cell fates (Fig. 2F and I; consistent with^55,95,101–103^).

Simulations of the GC reaction showed that the free FDC antigen, normalized by subtracting its end-of-simulation value and scaling by the difference between its maximum and end-of-simulation values during the GC response, depleted rapidly over time (Fig.2J). Importantly, GC B cell selection was highly stringent, resulting in the preferential enrichment of cells derived from higher-affinity B1 − 8^hi^ clones (Fig. 2K). The GC reaction peaked at ∼ 7, 000 cells and terminated in under 3 weeks, with B1 − 8^hi^ B cells undergoing affinity maturation (Fig. 2L). The fraction of GC B cells originating from B1 − 8^hi^ cells was close to 1 at day 7 and 14 in simulation and experiment (Fig. 2M), with overall GC kinetics being consistent with different experiments^59,120,121^. Notably, the dominance of GCs by cells derived from naive B cell clones with higher affinities is also observed for other single epitope scenarios with different immunogens and mouse models^24,45,46,55,115^. Thus, our GC simulations recapitulated the fast kinetics of antigen trafficking associated with bolus immunisation, followed by stringent GC B cell selection typical for the single epitope setting.

### Selection of invader B cells is stringent, similar to other GC B cells under single epitope conditions

After the initial seeding by founder B cells and the establishment of productive GCs, invader B cells can enter the LZ, access FDC antigen and consequently compete within GCs^95^. We next sought to determine whether the selection of these invader B cells was compatible with the overall stringent GC B cell selection, as observed in the previous section. For this, we considered the experiments by Schwickert et al.^95^. Here, large numbers (10^7^ cells) of high affinity (B1−8^hi^) naïve B cells were transferred exogenously into wild-type C57BL/6 mice at an early (0 d), intermediate (6 d) or late (9 d) time point post bolus immunisation with NP-OVA (Fig. 3A), with analysis of the GC B cell population performed on day 12. Notably, since the initial GC seeding typically concludes by about day 6 post immunisation^112^, the presence of any exogenously derived cells in GCs when transfers occurred close to or beyond this time point was expected to be a consequence of B cell invasion. Moreover, for the previous section’s stringent selection model to hold, delaying the transfer of exogenous B cells would allow the GC reaction additional time to progress. Therefore, the competitiveness of exogenous naive B cells relative to existing GC B cells and their consequent ability to invade and colonise GCs would decrease.

**Figure 3:**
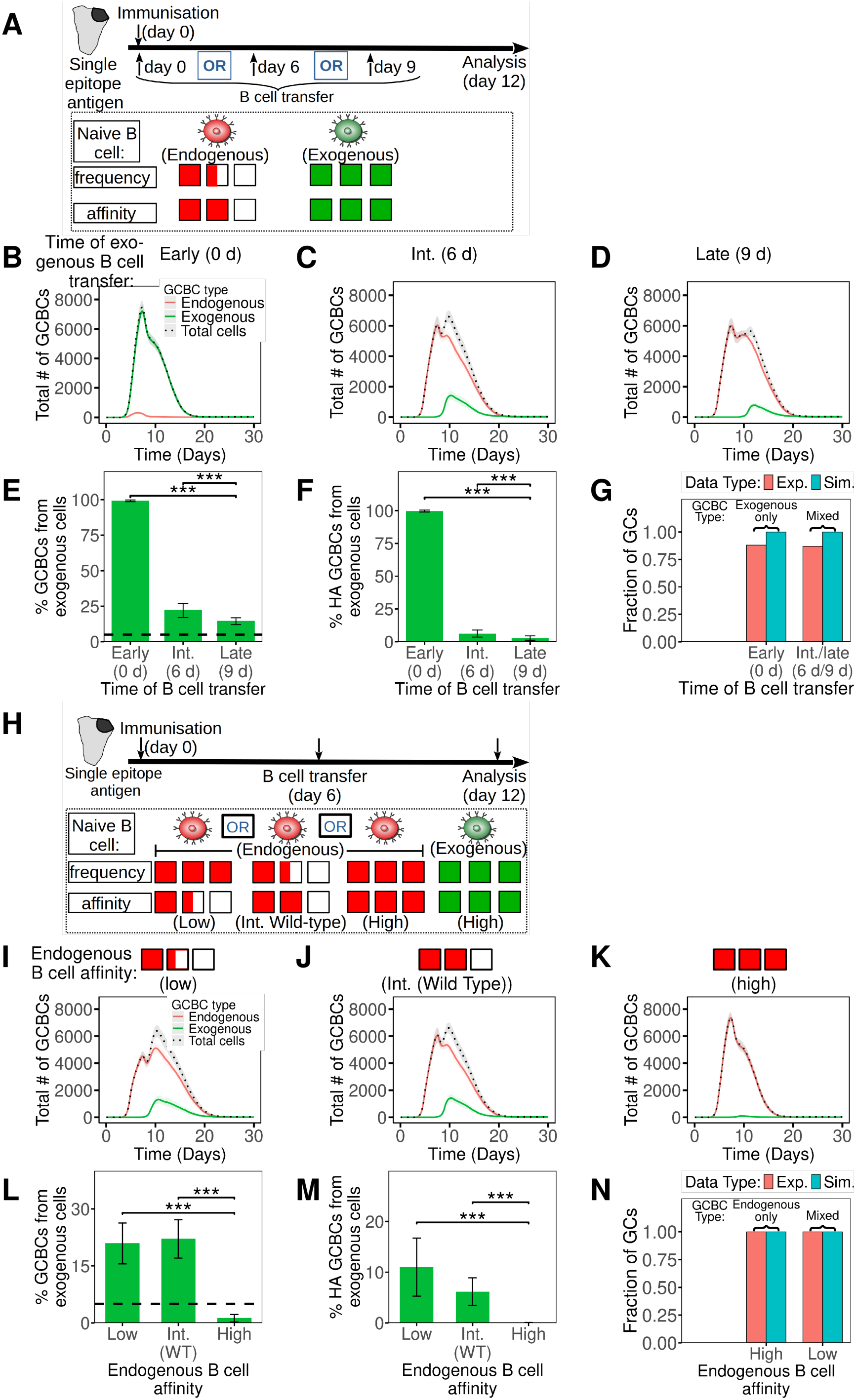
Dynamics of *in silico* GC B cell invasion based on adoptive transfer experiments^95^ (single epitope setting). (A, H) Experiment schematic^95^ replicated *in silico*. Post bolus immunisation with NP-OVA at day 0, high affinity exogenous B cells (10^7^ B1 − 8^hi^ cells, 0.2 *μ*M) were transferred (A-G) in wild-type C57BL/6 mice at 0, 6 or 9 days post immunisation or (H-N) in mice with low (B1 − 8^lo^ knock-in), intermediate (wild-type) or high (B1 − 8^hi^ knock-in) affinity naive B cells at day 6 post immunisation. Analysis of GC B cells was performed on day 12. GC B cell characteristics from simulations: (B-D and I-K) Total GC B cells (derived from founder and invader B cells), (E and L) % of exogenously derived GC B cells with an *in silico* detection threshold chosen as 5% indicated by the dashed line, (F and M) % of high affinity exogenously derived GC B cells (*≤* 0.007 *μ*M). Fraction of GCs with B cells of (G) only exogenous origin or of both endogenous and exogenous origin (mixed) and with (N) only endogenous origin or of both endogenous and exogenous origin, with experimental data from^95^. Means (bars and lines) and standard deviations (shaded areas and error bars) were calculated across 48 simulations. Colored boxes in A and H represent classes of the frequencies and affinities of naive B cells and do not reflect actual values or scale. P-values were obtained from the two-sided non-parametric Wilcoxon Rank-Sum (Mann-Whitney U) test, which was performed using the wilcox.test function in R and adjusted for multiple testing using the Benjamini-Hochberg approach. Statistical significance is indicated by asterisks (^*^P< 0.05, ^**^P< 0.01, ^***^P< 0.001).

When the above experiment was replicated *in silico*, GCs were composed mostly of exogenously derived B cells when transfer occurred early after immunization. In contrast, for transfers at intermediate and late time points, the number of exogenously derived GC B cells decreased sharply but remained substantial (Fig. 3B-E). The fraction of these B cells within GCs exceeded 5 %, which was selected as an *in silico* threshold beyond which a GC B cell population was assumed to be experimentally detectable. Moreover, for transfers at intermediate and late time points, a modest percentage (∼ 6 % for intermediate and ∼ 3 % for late time point transfer) of GC B cells of exogenous origin also acquired higher affinities by day 12, indicating that naive B cells successfully invaded GCs and affinity matured depending on their selection advantage relative to other GC B cells (Fig. 3F). The decreased dominance of exogenously derived GC B cells for the later transfer scenario was also evident in experiments, as most GCs were mixed (consisting of both endogenously and exogenously derived GC B cells above the selection threshold of 5%) when the transfer occurred later, in contrast to the early transfer scenario where GCs were mostly composed of exogenously derived GC B cells only (Fig. 3G).

In addition to changing the time of exogenous B cell transfer, the experiments also involved modulation of the affinity differential between endogenous and exogenous B cells. For this, 10^7^ B1 − 8^hi^ B cells were transferred at day 6 post immunization in C57BL/6 mice with endogenous naive B cells having high (B1 − 8^hi^ knock-in), intermediate (wild-type) or low (B1 − 8^lo^ knock-in) affinity (Fig. 3H). The knock-in mice contained ∼ 100-fold higher NP-specific endogenous naive B cells compared to wild-type mice^116,122^. Analysis of GC B cells was performed on day 12. In simulations based on these experiments, for low and intermediate endogenous B cell affinity scenarios, exogenous B cells successfully invaded GCs, were substantially populous and acquired improved affinities (Fig. 3I,J,L,M). In contrast, when endogenous B cell affinity was high, exogenous B cells were unable to productively invade GCs (Fig. 3K-M). These *in silico* observations were consistent with experimental results, where most GCs consisted of endogenously derived B cells only for the high endogenous B cell affinity scenario, or were mixed (consisting of both endogenously and exogenously derived GC B cells) when the endogenous B cell affinity was low (Fig. 3N).

We also tested the sensitivity of the above simulations to changes in the GC invasion rate (Figs.S1 and S2) with a *±*20% change for a baseline rate of 3.5 cells h^−1^. While a higher invasion rate led to slightly improved survival of the associated GC B cell population, overall results remained robust. Thus, for single epitope scenarios, our simulations with the stringent B cell selection model successfully recapitulated experimental observations where invader B cells populated GCs only when they were competitively advantaged.

### For bolus immunisation, AEM makes GCs permissive to responses targeting subdominant epitopes

As most native antigens consist of multiple epitopes, we next examined how GC B cell selection would manifest in such a setting. In contrast to the stringent selection seen in earlier single epitope simulations, we expected that for a multi-epitope antigen, AEM would block antigenic epitopes that were dominantly targeted in the early GC reaction^72–74^, and consequently improve the survival of less competitive GC B cell responses to subdominant epitopes.

To test this, we considered a model antigen consisting of three epitope regions (Fig.4A, referred to as epitope 1, 2 and 3) that were spatially and structurally distinct such that there was minimal cross-reactivity between epitope-specific B cell and antibody responses and that antibody binding to one epitope did not interfere with binding to alternate epitopes. This was consistent with earlier works where, for typical viral antigens (e.g., influenza hemagglutinin “head” and HIV envelope protein), despite antibody binding to one epitope region, binding to other distinct and non-overlapping regions remained largely intact^72,73,123^.

**Figure 4:**
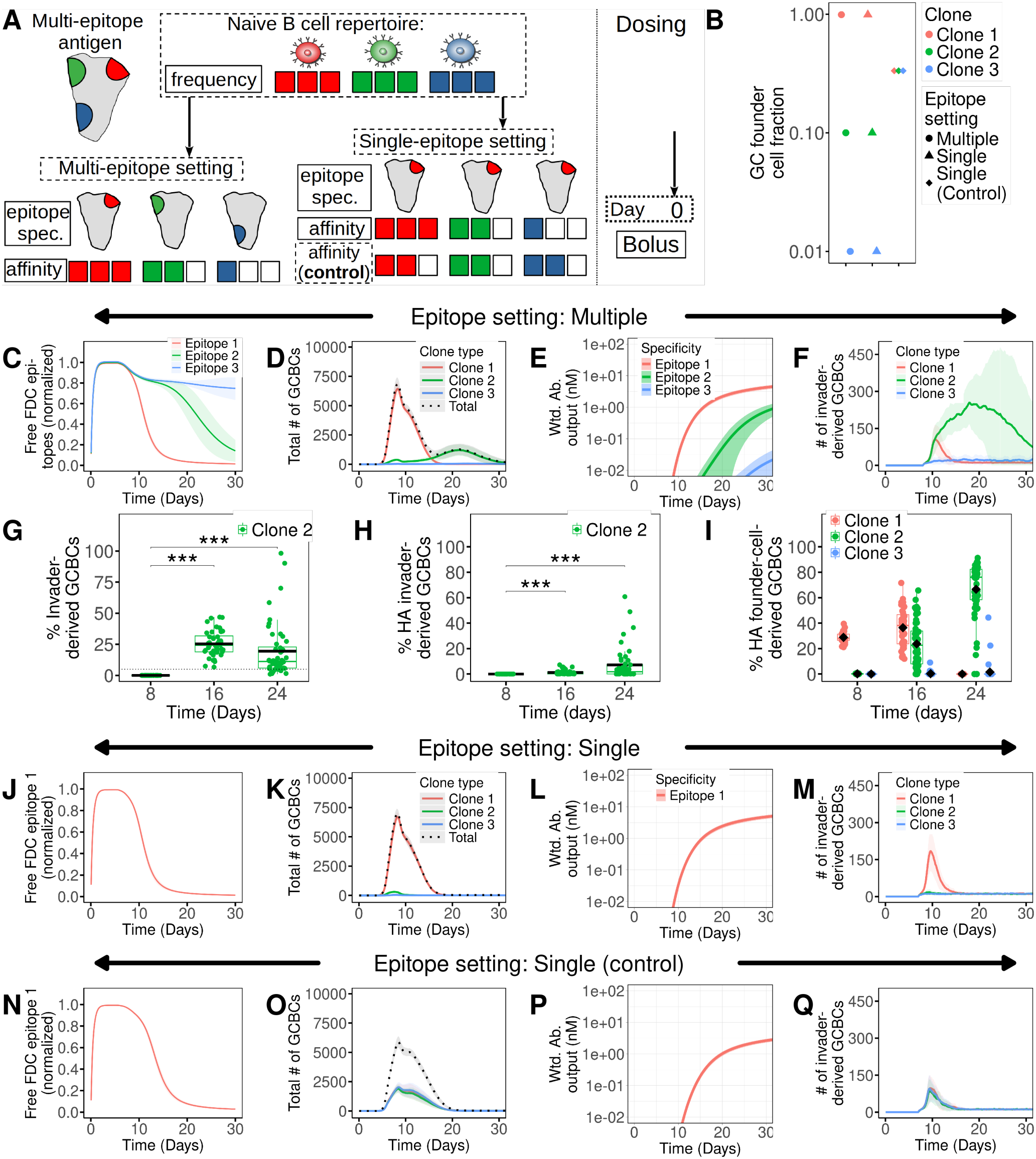
Dynamics of *in silico* GC B cell selection with a multi-epitope antigen. (A) Simulation schematic: the frequencies of the three distinct clones that constituted the naive B cell repertoire were equal while their affinities were low (10 *μ*M), intermediate (1 *μ*M) or high (0.1 *μ*M). The epitope specificities of these clones were distinct (multi-epitope scenario: C-I) or identical (single epitope scenario: J-M). The single epitope control scenario (N-Q) had equal affinities of naive B cell clones (1 *μ*M). Simulation outputs for bolus immunisation: (B) GC founder cell fractions, (C, J and N) Normalized free FDC epitopes, (D, K and O) Total GC B cells (derived from founder and invader B cells), (E, L and P) Epitope-specific antibody output generated by GC-exiting plasma cells weighted by antibody affinity, (F, M and Q) Number of invader-derived GC B cells, (G) % of clone-2-derived GC B cells seeded by invader B cells, % of high affinity (*≤* 0.007 *μ*M) clone-2-derived GC B cells that are seeded by (H) invader B cells or (I) founder B cells. In panels G-I, each point represents individual GCs, boxes represent the middle 50% of the data, the centre lines show the median and the black lines or diamonds show the mean. Means (lines) and standard deviations (shaded areas) were calculated across 48 simulations. Colored boxes in A represent classes of the frequencies and affinities of naive B cells and do not reflect actual values or scale. P-values were obtained from the two-sided non-parametric Wilcoxon Rank-Sum (Mann-Whitney U) test, which was performed using the wilcox.test function in R and adjusted for multiple testing using the Benjamini-Hochberg approach. Statistical significance is indicated by asterisks (^*^P< 0.05, ^**^P< 0.01, ^***^P< 0.001).

Additionally, the antigen-specific repertoire was assumed to consist of three distinct naive B cell clones, referred to as Clone 1, 2 and 3. These clones were assumed to have equal frequencies but distinct epitope specificities and affinities, with the clone number corresponding to the epitope specificity. The affinities, measured as the equilibrium dissociation constant (*K*_D_), differed by an order of magnitude, i.e., 0.1 *μ*M, 1 *μ*M and 10 *μ*M, thus establishing a decreasing order of competitiveness among these clones. This setup was similar to the simulations in earlier sections and other adoptive transfer-based mouse models that contain antigen-specific naive B cell clones with precisely defined properties^45,46,55,72,94^. In addition, we assumed that the likelihood of acquiring Tfh signalling was equal for all B cells and thus independent of B cell epitope specificity. For comparison, simulations consisting of a single epitope antigen with all naive B cell clones having affinities identical to the multi-epitope setting as well as an additional control scenario with equal affinities of all naive B cell clones (1 *μ*M) were also performed, while other assumptions remained unchanged.

Accordingly, we first calculated the clone-specific GC founder B cell fractions (see STAR METHODS), which were proportional to the respective naive B cell affinities and frequencies (Fig.4B). For multi-epitope simulations, similar to earlier sections, bolus immunisation resulted in rapid antigen deposition on FDCs (Fig.4C). The resulting *in silico* GCs were dominated by B cells derived from the higher affinity clone 1 in the first two weeks (Fig.4D), consistent with the bias in founder B cell fractions and with stringent GC B cell selection. This was also reflected in the antibody pool, as during this period, most antibodies were generated by clone-1-derived GC-exiting plasma cells and thus, were specific for epitope 1 (Fig.4E). However, this led to AEM directed against epitope 1 and as a consequence, its availability on the FDC rapidly declined (Fig.4C). This resulted in rapid reduction of clone-1-derived GC B cells beyond their initial peak (Fig.4D). However, as free epitope 2 was still available on FDCs, clone 2 emerged in GCs, dominating by week 3, although with a much smaller peak GC B cell population (Fig.4D), ∼ 6, 500 versus ∼ 1, 000 cells for clones 1 and 2, respectively).

Strikingly, the clone-2-derived GC B cell population was partly seeded by invader B cells that participated starting day 8 post immunisation when the GC reaction had already initiated and persisted till day 30 (Fig.4F and G). The percentage of this B cell population within GCs was highly stochastic, with mean and maximal values of ∼ 25% and ∼ 47% at day 16 and ∼ 19% and ∼ 98% at day 24. Importantly, although an average of ∼ 30% clone-1-derived high affinity GC B cells already existed at day 8, the percentage of high affinity clone-2-derived GC B cells, including those seeded by invader B cells, still increased subsequently, as calculated at day 16 and 24 (Fig.4H and I).

For single epitope simulations, the localisation of FDC antigen was rapid (Fig.4J and N), similar to the multi-epitope simulations. Contrastingly however, the GC B cell population mainly consisted of clone-1-derived cells, while for the control case, GC B cell populations derived from each clone were approximately equal, as all clones had identical properties (Fig.4K and O). Consistent with this, the antibody pool remained largely specific for epitope 1 (Fig.4L and P). Thus, despite AEM being active, it did not contribute to the selection of lower affinity GC B cells and mainly led to rapid depletion of FDC antigen, similar to single epitope simulations in previous sections. Moreover, invader-derived B cells only constituted a minority of the overall GC B cell population at day 10 and rapidly waned within a week (Fig.4M and Q).

The above results remained generally valid when additional variations in affinities of naive B cells were tested (Fig.S3-5). Therefore, consistent with our hypothesis, in GC simulations with a multi-epitope antigen, AEM inhibited initially dominant B cells^72,73,78^ and consequently allowed the expansion of B cells targeting subdominant epitopes. This latter population also included cells derived from invader B cells, which is also seen experimentally^51,53^. Moreover, as the GC reaction progressed, B cells targeting subdominant epitopes substantially improved their initially low affinities, consistent with the generally observed improvements in GC B cell affinities with complex antigens^48,50,124^.

Overall, our model successfully reproduced the complexities of GC B cell selection in both single and multi-epitope environments, indicating that the computational model was appropriate for the analysis of GC reactions to multi-epitope antigens. In the simulations, the responses of GC B cells targeting subdominant epitopes were still limited, which was also found in other *in vivo* studies using bolus immunisation^35,37,53,64,65^. We hypothesised that since these responses emerged mainly in the late GC phase, limited antigen availability on FDCs may underlie their diminished magnitude. Accordingly, we next explored whether improved antigen localisation on FDCs could further improve GC B cell responses against subdominant epitopes.

### Escalating dose (ED) immunisation potentiates *in silico* GCs, with AEM and GC invasion amplifying responses to subdominant epitopes

One method to improve antigen availability on FDCs compared to bolus immunisation is to use the two-week ED immunisation, which involves 7 doses of exponentially increasing amounts of antigen with the overall amount of antigen delivered being conserved.^60,63–67^. This is proposed to happen through the increased formation of ICs (*IC*_EF+GC_) with antibodies (*Ab*_EF+GC_) generated by extrafollicular or GC-derived plasma cells and the subsequent transport of these ICs to FDCs^60,63,68^. As our model incorporated these aspects of antigen trafficking (Fig.1), it was well-suited to simulate the two-week ED immunisation and examine whether it could generate improved subdominant GC B cell responses.

To do this, we considered, similar to the previous section, a naive B cell repertoire composed of three distinct clones: clone 1, 2 and 3 with equal frequencies but distinct epitope specificities (Fig.5A). The competitiveness of these clones differed based on their starting affinities, which were 0.1 *μ*M, 1 *μ*M and 10 *μ*M respectively, with clone 1 being the highest affinity. Moreover, we assumed a modest two-fold increase in Tfh cell numbers for the two-week ED immunisation, corresponding to 400 Tfh cells per GC compared with 200 Tfh cells per GC for bolus immunisation, reflecting the experimentally observed enhancement in the Tfh cell population post ED immunisation^64^. All other assumptions were consistent with earlier simulations. For comparison, results for bolus immunisation were also reported.

**Figure 5:**
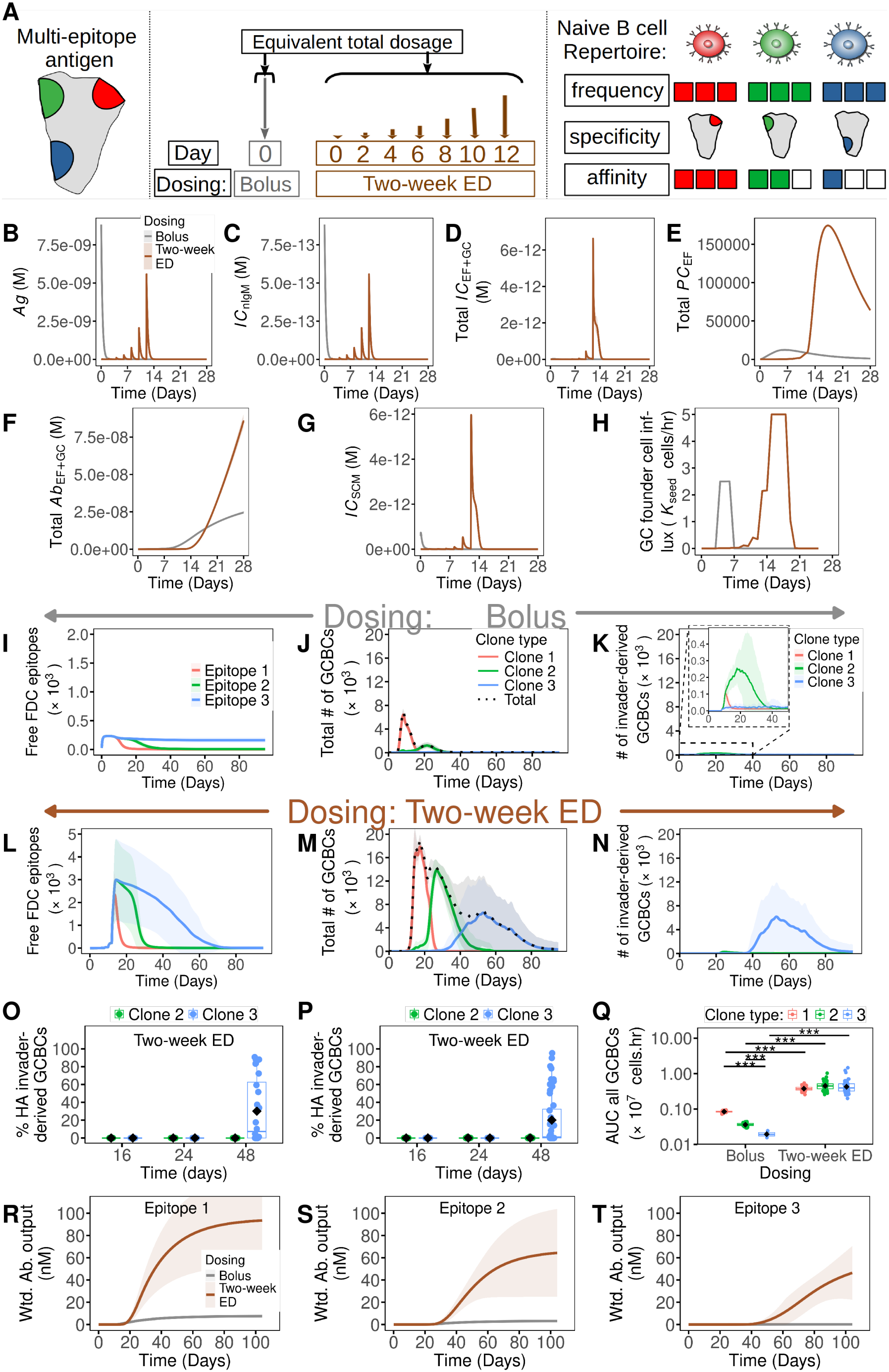
*In silico* two-week escalating dose (ED) immunisation increases antigen trafficking to FDCs and GC B cell responses targeting subdominant epitopes. (A) Simulation schematic: the three distinct clones constituting the naive B cell repertoire had equal frequencies with distinct epitope specificities and affinities as low (10 *μ*M), intermediate (1 *μ*M) or high (0.1 *μ*M). Simulation outputs for bolus and two-week ED immunisation: (B) Free antigen in circulation, (C) ICs formed with nIgMs (*IC*_nIgM_), (D) Total ICs formed with antibodies generated by extrafollicular and GC-derived plasma cells (*IC*_EF+GC_), (E) Number of B cells in the extrafollicular plasma cell state (*PC*_EF_), (F) Antibodies generated by extrafollicular and GC-derived plasma cells (*Ab*_EF+GC_), (G) ICs presented by SCS-Mφ (*IC*_SCM_), (H) Influx rate of GC founder B cells (*K*_seed_),(I and L) Normalized free FDC epitopes, (J and M) Total GC B cells (derived from founder and invader B cells), (K and N) Number of invader-derived GC B cells, % of high affinity (*≤* 0.007 *μ*M) GC B cells derived from clones 2 and 3 that are seeded by (O) founder or (P) invader B cells,(Q) AUC of all GC B cells over time and (R-T) Epitope-specific antibody output generated by GC-exiting plasma cells weighted by associated affinities. In panels O-P, each point represents individual GCs, boxes represent the middle 50% of the data, with the centre lines and diamonds as the median and the mean, respectively. Means (lines) and standard deviations (shaded areas) were calculated across 48 simulations. Colored boxes in A represent classes of the frequencies and affinities of naive B cells and do not reflect actual values or scale. P-values were obtained from the two-sided non-parametric Wilcoxon Rank-Sum (Mann-Whitney U) test, which was performed using the wilcox.test function in R and adjusted for multiple testing using the Benjamini-Hochberg approach. Statistical significance is indicated by asterisks (^*^P< 0.05,^**^P< 0.01, ^***^P< 0.001).

Based on the above, our simulations showed that for the two-week ED and bolus immunisation, the free antigen in circulation rapidly decayed and formed *IC*_nIgM_ post antigen delivery (Fig.5B and C). However, for the two-week ED only, much larger *IC*_EF+GC_ formation occurred with *Ab*_EF+GC_ (Fig.5D). As a consequence, the two-week ED immunisation generated a much stronger response, as shown by the increased formation of *PC*_EF_, *Ab*_EF+GC_, *IC*_SCM_ and the larger influx of GC founder B cells (Fig.5E-H). Moreover, the two-week ED resulted in about 10-fold more antigen being deposited on FDCs compared to bolus immunisation (Fig.5I and L).

Consequently, simulations with the bolus immunisation generated a modest GC response, peaking at ∼ 6, 500 clone-1-derived B cells, followed by a delayed and much smaller peak of ∼ 1, 000 clone-2-derived GC B cells, of which a minority were seeded by invader B cells (Fig.5J and K). In contrast, the two-week ED resulted in a much stronger overall GC response, which was initially dominated by clone-1-derived B cells, peaking at ∼ 18, 000 B cells (Fig.5M), followed by AEM-mediated depletion of free epitope 1 (Fig.5L). Subsequently, as free epitope 2 was still abundantly present on FDCs, the GC B cell population turned over in favor of clone-2-derived cells peaking at ∼ 14, 000 B cells. Finally, in an analogous manner, AEM suppressed clone-2-derived GC B cells, followed by robust clone-3-derived responses, peaking at ∼ 6, 000 B cells. Strikingly, this peak occurred much later, at ∼ day 53, compared to peaks at ∼ days 18 and 28 for GC B cells derived from clones 1 and 2, respectively. Moreover, GC B cells (including those of high affinity) derived from clones 1 and 2 were primarily seeded by founder B cells, while those derived from clone 3 were seeded dominantly by invader B cells (Fig.5N-P). Although high affinity clone-2-derived GC B cells were already substantial by day 24, analogous clone-3-derived B cells still emerged robustly, as noted at day 48.

Next, as a measure of the cumulative GC response, the area under the curve (AUC) of the number of GC B cells was calculated for the entire response duration (Fig.5Q). For bolus immunisation, these clone-specific AUCs were ordered based on the competitiveness of the associated naive B cell clone, with clone 1 AUC being the highest followed by the AUCs of clones 2 and 3. In contrast, for the two-week ED immunisation, these AUCs were not statistically different and were also substantially elevated compared to bolus. Consistent with this, the antibody responses, measured as the affinity weighted epitope-specific antibody outputs, for epitopes 1 and 2 were about an order of magnitude higher for the two-week ED compared to bolus immunisation (Fig.5R and S). Similarly, epitope-3-specific antibody responses for bolus immunisation were negligible but emerged in substantial amounts for ED immunisation post day 50 of the GC reaction (Fig.5T). Therefore, the two-week ED immunisation resulted in increased and prolonged *in silico* GC B cell responses with improved targeting of subdominant epitopes. To test the robustness of these predictions we varied parameters in the above model including affinities of the considered naive B cell repertoire (Fig.S6-S8), the number of Tfh cells per GC (*±*15%, Fig.S9 and 10), the amount of antigen in immunisations (*±*20%, Fig.S11 and 12), the binding affinity of nIgMs (*±*20%, Fig.S13 and 14), *Ab*_EF_ production rate (*±*33%, Fig.S15 and 16) and *PC*_EF_ activation rate (*±*50%, Fig.S17 and 18). The resulting simulations showed some variability in the relative participation of invader-derived GC B cells but the overall simulation conclusions remained robust.

As the seven doses required with the two-week ED immunisation may be challenging to implement, we also tested whether the two-dose ED immunisation, which involves two antigen doses containing 20% and 80% of the total antigen that are administered at day 0 and day 7, respectively, could achieve similar improvements. Accordingly, to simulate this immunisation with our framework, we calculated the number of Tfh cells per GC by linearly interpolating the number of these cells for the two-week ED and the bolus immunisations based on the corresponding maximal free FDC antigen post immunisation, while keeping all other conditions unchanged (Fig.S19). The resulting *in silico* GCs showed improved antigen trafficking to FDCs and B cell responses, consistent with earlier experiments^68^. Importantly, the targeting of subdominant epitopes with the two-dose ED immunisation was improved, compared to the bolus, but not the two-week ED immunisation.

Overall, in the above simulations, the ED immunisations led to efficient antigen capture on FDCs and consequently boosted and sustained GC responses, compared to bolus, which was consistent with experimental results^63,64,66,68,125^. More importantly, the increased antigen availability in GCs with ED immunisations allowed robust manifestation of AEM and naive B cell invasion, leading to vastly improved targeting of subdominant epitopes by GC B cells.

Based on this, we next explored whether ED immunisation could also improve the responses of bnAb lineages that are typically subdominant. Our modelling framework was suitable to address this as it could accommodate additional clones with properties typical to naive B cells that have the potential to evolve into bnAb-generating B cells.

### Generation of bnAb lineage responses by ED immunisation is limited with native-like antigens but rescued by germline-targeting antigens

An important bottleneck to the induction of bnAb lineages is the rarity and low affinity of naive B cell clones that possess B cell receptors which share key structural or genetic features with the mature bnAb, such as a long heavy chain complementarity-determining region 3 or restricted V-gene usage (e.g., IGHV1-2 gene usage for VCR01 bnAbs)^22,24,39,41,117,126^. Consequently, naive B cell clones and associated GC B cells that can evolve to generate bnAbs under favorable conditions (subsequently referred to as bnAb-type B cells) can be extremely rare, while the binding of other B cells (non-bnAb-type) to the antigenic site targeted by bnAbs can be substantial. For example, naive B cell clones in humans that share features with the VRC01 bnAb are about an order of magnitude rarer than the overall naive B cell pool that can bind to VRC01’s antigenic epitope, i.e., the CD4 binding site^38,117,126^.

To assess the evolution of rare bnAb-type GC B cells, we considered our simulations in the previous section, which assumed a naive B cell repertoire composed of three distinct clones. For the current simulations, these earlier clones were assumed to be of non-bnAb-type. We also introduced two additional naive B cell clones (clones 4 and 5) and assumed these to be of bnAb-type (Fig.6A). Consistent with the rarity of bnAb-type naive B cells and their low affinity for antigens derived from commonly circulating viruses (native-like antigens)^38–43,117^, clones 4 and 5 were assumed to have low affinities (10 *μ*M) and 10-fold lower frequency than other non-bnAb-type naive B cell clones. Clone 4 was assumed to be specific for epitope 2, while clone 5 was assumed to be specific for epitope 3. Notably, by comparing GC B cell responses with epitope specificities that were (i) distinct (clone 1 versus clones 2 and 4 versus clones 3 and 5) or (ii) shared (clone 2 versus clone 4 and clone 3 versus clone 5), inter- and intra-epitope B cell competition could be respectively assessed. Thus, in effect, our framework encompassed multiple aspects of B cell competition.

**Figure 6:**
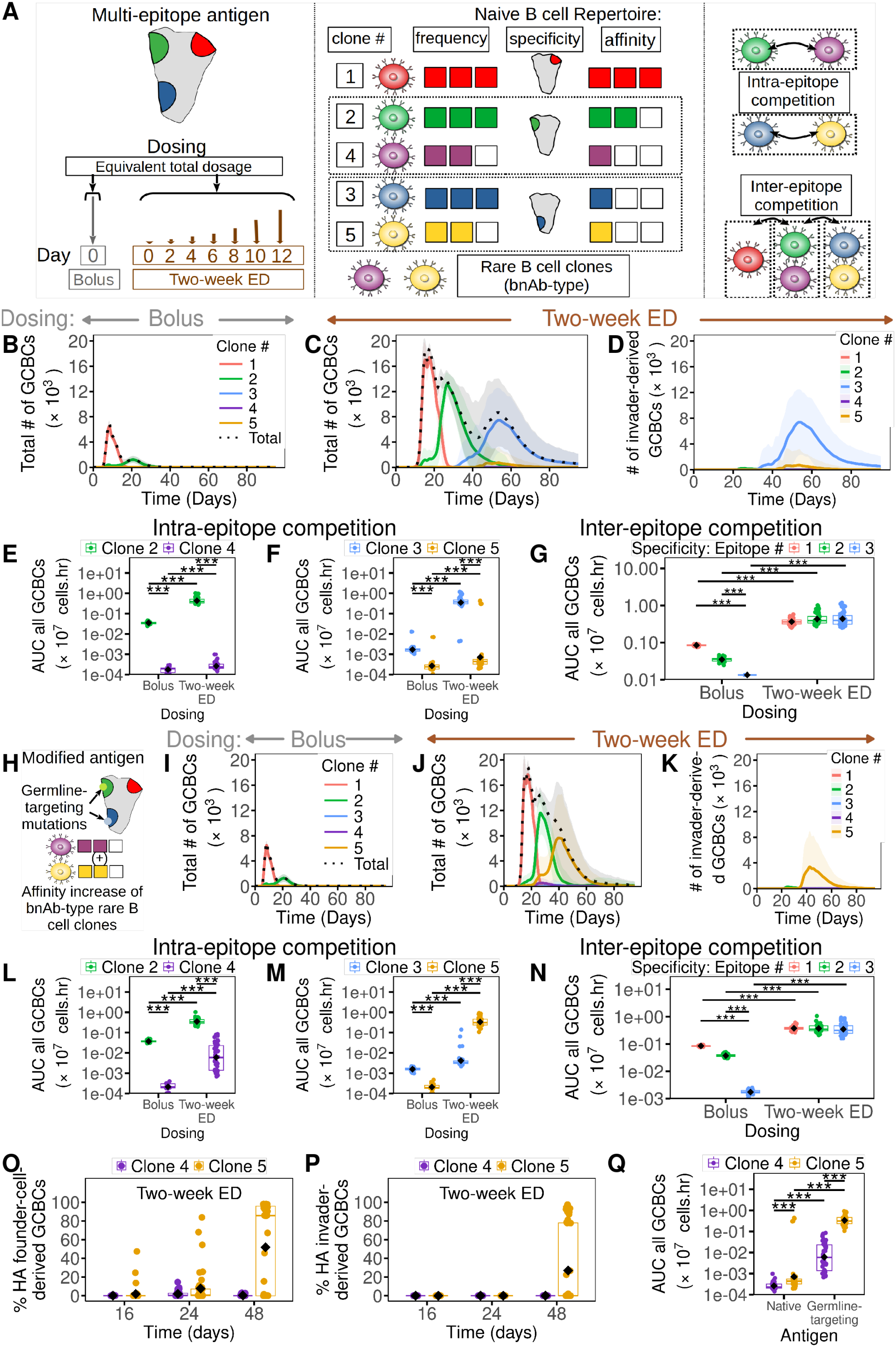
*In silico* GC B cell responses consisting of bnAb lineages generated by the two-week ED and bolus immunisation using native-like or germline-targeting antigen. The naive B cell repertoire was assumed to consist of three non-bnAb-type clones (clones 1, 2 and 3) which had equal frequencies and distinct epitope specificities with high (0.1 *μ*M), intermediate (1 *μ*M) or low (10 *μ*M) affinities, respectively as well as two bnAb-type clones, i.e., clones 4 and 5 with a 10-fold lower frequency and specificity for epitopes 2 and 3, respectively. These two clones had (A-G) low affinity (10 *μ*M) for native-like antigen and (H-Q) intermediate affinity (1 *μ*M) for germline-targeting antigen. (A and H) Simulation schematic. Simulation outputs for bolus and the two-week ED immunisation: (B, C, I and J) Total GC B cells (derived from founder and invader B cells), (D and K) Number of invader-derived GC B cells, (E and L) AUC of GC B cells specific for epitope 2 (clones 2 and 4) and (F and M) epitope 3 (clones 3 and 5), (G and N) AUCs of all GC B cells classified by epitope specificity, % of high affinity (*≤* 0.007 *μ*M) GC B cells derived from clones 4 and 5 that are seeded by (O) founder or (P) invader B cells and (Q) AUC of bnAb-type GC B cells generated by the two-week ED immunisation for native-like or germline-targeting antigen. In panels E-G and L-Q, each point represents individual GCs, boxes represent the middle 50% of the data, with the centre lines and diamonds as the median and the mean, respectively. Means (lines) and standard deviations (shaded areas) were calculated across 48 simulations. Colored boxes in A and H represent classes of the frequencies and affinities of naive B cells and do not reflect actual values or scale. P-values were obtained from the two-sided non-parametric Wilcoxon Rank-Sum (Mann-Whitney U) test, which was performed using the wilcox.test function in R and adjusted for multiple testing using the Benjamini-Hochberg approach. Statistical significance is indicated by asterisks (^*^P< 0.05, ^**^P< 0.01, ^***^P< 0.001).

We first simulated the two-week ED and bolus immunisations while keeping all other assumptions in the previous section unchanged. Our results showed that, similar to earlier sections, the two-week ED immunisation generated higher total GC B cell responses and due to AEM, resulted in improved targeting of subdominant epitopes 2 and 3 with substantial invader-derived B cell populations compared to the bolus (Fig.6B-D). However, the two-week ED immunisation led to only slight improvements in responses of bnAb lineages, i.e., clone-4- and clone-5-derived GC B cells, compared to bolus and these responses remained far lower than non-bnAb-type GC B cell responses (clones 1 − 3), for both immunisations. This suggests that the immunisation protocol alone cannot compensate for lower affinity and lower frequency of the bnAb-type B cells.

To better understand the selection forces underlying these outcomes, we considered the intra- and inter-epitope competition of GC B cells. For both immunisations, epitope-specific GC B cell responses were dominated by cells derived from the most competitive naive B cell clones (clone 2 for epitope 2 and clone 3 for epitope 3) as calculated using the associated AUCs of GC B cells over time (Fig.6E and F). This indicated that despite the two-week ED immunisation, intra-epitope GC B cell selection remained stringent. By comparison, AUCs of aggregated epitope-specific GC B cells were comparable (Fig.6G) for the two-week ED immunisation. This was in contrast to the bolus case, for which these epitope-specific AUCs were much lower and their magnitudes remained proportional to the competitiveness of the associated naive B cell clones. Thus, the two-week ED immunisation resulted in permissive inter-epitope GC B cell competition, while the intra-epitope competition remained stringent and suppressed the bnAb-type B cells.

The above results suggested that strict intra-epitope competition could be restricting bnAb-type GC B cell responses for the two-week ED immunisation, as associated naive B cells were competitively inferior due to lower frequency and affinity. Consequently, if their competitiveness, relative to other epitope-specific naive B cells, was enhanced, these responses could be boosted through the ED strategy. One way to achieve this is through the use of antigens that have been structurally modified such that their binding to bnAb-type naive B cell clones is substantially improved. These are commonly referred to as germline-targeting antigens and have shown substantial success in improving the GC participation of rare bnAb-type naive B cell clones in various animal models as well as humans^38,39,41,44–46,115,124,127^. Here we assessed whether ED immunisation with such an antigen could further improve rare GC B cell responses under complex multi-epitope scenarios.

To simulate the two-week ED immunisation with a germline-targeting antigen, we assumed the affinity of bnAb-type naive B cell clones (clones 4 and 5) was improved by 10-fold while all other conditions remained unchanged (Fig.6H). The resulting simulations showed that bnAb-type GC B cell responses were generally boosted for the two-week ED immunisation, with a large increase in clone-5-derived responses and a relatively modest increase in clone-4-derived responses (Fig.6I-M) compared to bolus immunisation. Strikingly, these differences occurred despite the naive B cell affinities and frequencies of clones 4 and 5 being identical. We reasoned that these differences could be explained by intra-epitope GC B cell competition remaining stringent for both immunisation strategies. To elaborate, naive B cell clones 2 and 4 were specific for epitope 2 and had identical intermediate affinity. In contrast, naive B cell clone 3 had low affinity compared to the intermediate affinity of naive B cell clone 5, with both being specific for epitope 3. Thus, unlike clone 4, clone 5 was competitively advantaged in epitope-specific B cell competition and therefore had a much stronger GC response. By comparison, inter-epitope competition was still permissive for the two-week ED immunisation as the AUCs of aggregated epitope-specific GC B cells were not statistically different (Fig.6N). For the two-week ED immunisation, GC B cell responses of clones 4 and 5 also attained higher affinities (with invader B cells contributing substantially to clone 5 responses, Fig.6O and P), and had increased AUCs compared to the preceding set of simulations with native-like antigen (Fig.6Q). These results remained largely robust when the affinity gain of bnAb-type naive B cells with germline-targeting antigen was varied (Fig.S20).

Next, we repeated all simulations in Fig.6 with the two-dose ED immunisation while keeping all other aspects of our *in silico* framework unchanged. The resulting GC outputs showed generally improved B cell outputs, including improvements in bnAb-type responses when associated naive B cells were competitively advantaged relative to bolus but not the two-week ED immunisation (Fig.S21).

Thus overall, our simulations predict that the ED strategy, tested with the two-week and the two-dose ED, leads to permissive inter-epitope GC B cell competition due to AEM and naive B cell invasion, while the intra-epitope competition remains stringent. As a consequence, since bnAb-type naive B cells were competitively disadvantaged due to inferior binding with native-like antigen, their participation in the GC reaction was nominal compared to much more robust GC responses of these cells in simulations with germline-targeting antigen.

## DISCUSSION

While GCs can be permissive to lower affinity B cells^48,50^, including invader B cells^51–53^, the induction of B cells targeting diverse or conserved antigenic epitopes of viral pathogens that exhibit similarly inferior antigen-binding is highly challenging^34–43^ and remains a major goal for vaccine design^18,22,128–130^. Here, we examined whether these contradictory outcomes could be explained by stringent GC B cell selection^47,55,94,95^ coupled with AEM-mediated inhibition^72–74^ using a multi-scale mathematical model that incorporated the kinetics of antigen trafficking to FDCs with stochastic simulations of the GC reaction

In our proposed model, due to stringent selection, B cell lineages with superior antigen-binding dominated GCs in single epitope simulations (Fig.2). Consistent with this, invader B cells did not occupy GCs unless, as an exception, they were affinity-advantaged (Fig.3). However, in multi-epitope simulations, initially dominant B cell lineages were subsequently inhibited by AEM-mediated blocking of their cognate epitopes. This resulted in improved survival of B cells targeting alternate, non-overlapping epitopes with suboptimal affinities in the late GC phase. Strikingly, these responses also included invader B cells, which underwent clonal expansion and acquired improved affinities (Fig.4). Still, overall improvements in GC B cell responses against subdominant epitopes remained marginal with bolus immunisation. In contrast, with the two-dose and the two-week ED immunisations, due to improved antigen localisation on FDCs^63,64,66,68,125^, these GC B cell responses targeting subdominant epitopes were highly augmented (Fig.5).

However, compared to bolus, simulations with ED strategies only minimally improved GC participation of bnAb-type naive B cell clones that were rare and had lower affinities (which is typical for native antigens^40–43^), as these were outcompeted by other higher affinity naive B cell clones with shared epitope specificities (Fig.6). Based on these results, our model proposes that GC B cell selection across epitopes (inter-epitope) can be permissive due to AEM and naive B cell invasion, while selection among B cells with shared epitope specificities (intra-epitope) remains stringent, thus providing a mechanistic explanation of the seemingly paradoxical features of GC B cell selection.

Our results regarding AEM are consistent with earlier works where pre-existing antibodies that were externally injected or generated by earlier immunisations blocked immunodominant epitopes, thus improving GC B cell responses against subdominant ones^75,78,88,123,131–134^. In line with this, recent works have shown that AEM can suppress immunodominant B cells even in primary GCs through concurrently generated antibodies^72–74^. Our results here extend these studies and indicate that such AEM-mediated inhibition improves the survival and affinity maturation of GC B cells (including invaders) targeting subdominant epitopes. Thus, our simulations suggest that AEM may explain similar *in vivo* observations regarding the participation of invader B cells in GC reactions^51,53^.

Despite AEM-mediated improvements in the survival of B cell responses against subdominant epitopes, their overall magnitude with bolus immunisation was limited, which is also noted experimentally^35,37,53,64,65^. We reasoned that as these responses emerged in late phase GCs, the low antigen availability on FDCs at this stage underpinned this observation. Consistent with this, in simulations with the two-week ED immunisation, FDC antigen and consequently, responses against subdominant epitopes were vastly improved and sustained up to ∼ week 10 post immunisation with significant contributions from invader B cells. Analogous studies with HIV immunogens in animal models similarly noted targeting of diverse subdominant epitopes that were associated with increased antibody neutralisation titres which emerged several weeks after the ED regimen concluded^64,65^. Although the participation of invader B cells was not directly investigated in these studies, the median number of B cell mutations saturated in late phase experimental GCs, possibly due to increasing presence of such cells^65^. Overall, our simulations suggest possible mechanisms underlying improved subdominant GC B cell responses obtained with the two-week ED immunisation.

In addition to targeting subdominant antigenic epitopes, elicitation of bnAb lineages can also provide broad reactivity against viral pathogens that are prone to escape mutations^11,20–25^. However, bnAb-type naive B cell clones that seed these lineages can be subdominant on account of their rarity and weak binding to native-like immunogens^38–43,117,126^. Accordingly, our simulations with the two-week ED immunisations did not improve bnAb lineage responses in GCs compared to bolus, as these were outcompeted by cells derived from other naive B cell clones with shared epitope specificity. However, in simulations with a representative germline-targeting antigen that has mutations which enhance its binding to bnAb-type naive B cells^38,39,41,44,45,115,124,127^, the two-week ED immunisation improved bnAb lineage responses compared to bolus. Moreover, when bnAb-type naive B cell clones had superior antigen-binding in the epitope-specific precursor pool, associated bnAb lineages were dominant in GCs. Importantly, these results are consistent with experiments where neither repeated immunisation nor ED strategies yielded bnAb-type responses with native-like antigens^24,30,64,135–137^. These predictions are further supported by recent works that implemented the two-week ED immunisation in conjunction with germline-targeting antigens and found remarkable success in the elicitation of bnAb lineages^67,138^.

As an alternate, simpler ED strategy, we also tested the two-dose ED immunisation, which requires two doses with a 20 − 80 % split of antigen delivered at day 0 and day 7, respectively, instead of the seven exponentially increasing immunisations over two weeks required with the two-week ED immunisation. Our simulations with the two-dose immunisation resulted in improved antigen localisation on FDCs relative to bolus but not the two-week ED immunisation, consistent with earlier studies^68^. The improvements in subdominant GC B cell responses followed similar trends, thus indicating the general utility of ED strategies for generating GC B cell responses against subdominant epitopes.

We note that all our results can be experimentally validated, for example, with mouse models that are generated with adoptive transfers employing suitable B cells of varied affinities and epitope specificities^72,73,95^, similar to the *in silico* schematics. Conditional on such validations, our model makes the following predictions that are relevant for vaccines aimed at targeting highly mutable pathogens through the generation of subdominant GC B cell responses: Firstly, under conditions with expedited antigen availability such as those with ED immunisations, our model predicts that AEM and naive B cell invasion promote GC B cell responses targeting distinct non-overlapping epitopes. As these epitopes can also include those that show suboptimal binding to B cells, we categorise inter-epitope GC B cell competition as permissive. Secondly, among GC B cells that target the same epitopes, selection is predicted to remain stringent, leading to preferential elicitation of the most competitive B cell lineages, such as those with superior antigen binding or higher precursor B cell frequency. This stringency is expected even with ED immunisations. Thirdly, due to stringent intra-epitope competition, as bnAb-type naive B cells are typically rare and exhibit weaker antigen-binding relative to other epitope-specific naive B cells, ED immunisations are expected to be unsuccessful in eliciting bnAb lineages, unless coupled with specialised antigens that have improved affinities for bnAb-type naive B cells.

In summary, our proposed model outlines how various GC processes such as selection for antigen and Tfh cell signals, AEM and naive B cell invasion can work synchronously to optimise the diversity of B cell responses while maintaining stringent affinity-based selection. This framework successfully recapitulates and interprets observations from multiple independent experiments and suggests vaccination strategies that can exploit underlying GC processes and potentially generate such optimal antibody responses.

### Limitations of the study

The affinity and frequency of naive B cells that are directed towards specific antigenic sites serve as core inputs to our model. However, currently these values are precisely defined for very few antigenic sites^117,126^ and incorporating this data can quantitatively improve our model predictions. Additionally, in our model the impact of SHM on B cell affinity for the antigen is not specific for the B cell receptor or for the antigenic epitope. However, SHM-mediated affinity changes are stochastic and may include rare key mutations that can lead to large jumps in affinities, thus modulating the competitiveness of associated B cells in GCs^47,139^. Incorporation of these mutation-related affinity effects would improve model estimates of clonal B cell lineages within GCs and potentially allow the tracking of desirable B cell populations possessing key mutations.

## RESOURCE AVAILABILITY

### Lead contact

Requests for further information and resources should be directed to and will be fulfilled by the lead contact, Michael Meyer-Hermann.

### Materials availability

This study did not generate new materials.

### Data and code availability

- This paper analyzes existing, publicly available data. References to the datasets are found in the respective figure legends and are listed again in the key resources table.
- All original code has been deposited at Zenodo and is publicly available as of the date of publication. DOIs are listed in the key resources table.
- Any additional information required to reanalyze the data reported in this paper is available from the lead contact upon request.

## ACKNOWLEDGMENTS

AKG was supported by the Innovative Medicines Initiative 2 Joint Undertaking (JU) under grant agreement No 101007799. The JU receives support from the European Union’s Horizon 2020 research and innovation programme and EFPIA. This research was partially funded by the Lower Saxony Ministry of Science and Culture (MWK) with funds from the Volkswagen Foundation’s zukunft.niedersachsen program [project name: CAIMed - Lower Saxony Center for Artificial Intelligence and Causal Methods in Medicine; grant number: ZN4257]. The funding bodies had no role in the design of the study, collection, analysis, and interpretation of the results, or writing the manuscript. The authors thank all members of the SIMM group for helpful suggestions.

## AUTHOR CONTRIBUTIONS

Conceptualization, A.K.G. and M.M.-H.; methodology, A.K.G. and M.M.-H.; investigation, A.K.G.; writing – original draft, A.K.G.; writing – review & editing, A.K.G. and M.M.-H.; funding acquisition, M.M.-H.; resources, M.M.-H.; supervision, M.M.-H.

## DECLARATION OF INTERESTS

The authors declare no competing interests.

## SUPPLEMENTAL INFORMATION INDEX

Table S1 and Figures S1-S21 and their legends in a PDF

## STAR METHODS

### Key resources table

*To create the KRT, please use the KRT webform or the Word template and upload this file separately*.

#### Experimental model and study participant details

This study did not involve any experiments and exclusively relies on computer simulations.

### Method details

We present here a detailed description of our simulation framework used for modelling antigen trafficking kinetics, germinal centre (GC) founder cell activation and the GC reaction.

### Antigen trafficking

Antigen is crucial for the activation of naive B cells and for supporting GC affinity maturation. The choice of antigen dosing strategy, such as bolus or escalating dose (ED), strongly influences antigen availability^60,62–64,66,68,125^. To assess the impact of these strategies on GC B cell responses, we constructed a mechanistic model of antigen trafficking within lymph nodes as detailed below (see also Fig.1).

Post immunization, free antigen appears rapidly in circulation^62–64,66^, following which, through binding to antibodies^105^, immune complexes (ICs) are generated. During bolus immunization and the early phase of ED immunization, as antigen-specific antibodies are absent, natural IgMs (nIgMs), which are relatively low affinity antibodies, mainly support IC formation^97^. ICs then deposit on subcapsular macrophages within secondary lymph nodes and can subsequently be acquired by cognate B cells, a step that is critical for naive B cell activation. B cell clones that are better at acquiring antigen and subsequent survival signals have improved representation in the activated cell compartments, i.e., the GC and the short-lived extrafollicular plasma cell (*PC*_EF_) fate^55,102,103^. In parallel, ICs are also trafficked to B cell follicles where they deposit on the follicular dendritic cell (FDC) network^99,119^. For ED immunization, since the antigen is administered gradually as compared to bolus immunization, antibodies generated by *PC*_EF_ and GC-derived plasma cells (*PC*_GC_) can also contribute to IC formation^63,68,88^. *PC*_EF_ typically peak early after immunization, followed by a rapid decline^140^ and produce antigen-specific antibodies. We modelled these events using an ODE-based framework based on the following:

1. Post immunization (dose *D*_i_ at time *t*_i_), the arrival of antigen within systemic circulation and lymph nodes was rapid, with an elimination rate *d*_Ag_.
2. Initial IC formation (*IC*_nIgM_) occurred mainly through low affinity nIgMs (*Ab*_nIgM_ - assumed to be constant) with binding and unbinding rates *K*_on−nIgM_ and *K*_off−nIgM_.
3. ICs were transported to subcapsular macrophages (*IC*_SCM_) at a rate *K*_trans−SCM_.
4. By acquiring *IC*_SCM_, naive B cell clone *j* transitioned into the plasma cell compartment 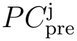at a rate *K*_PC−pre_ in proportion to the clone’s frequency (*B*^j^) and affinity (reciprocal of equilibrium dissociation constant – 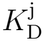).
5. 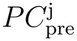became short-lived extrafollicular plasma cells 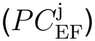 at a rate *K*_PC_. *PC*_EF_ decayed at a rate *d*_PC−EF_. *K*_PC_ was time-dependent to phenomenologically approximate the effective delay associated with *PC*_EF_ formation (see Table S1). The initial delay was 7 days on account of Tfh cell priming and B-T cell interactions (∼ 4 days) and subsequent B cell proliferation and differentiation (∼ 3 days). This delay was reduced linearly with time and by day 4, as substantial priming of Tfh cells is accomplished, the effective delay was reduced to 3 days.
6. 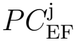and GC-derived plasma cells 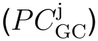 produced antibodies 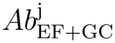at a rate *K*_Ab_ with a degradation rate *d*_Ab_.
7. 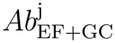form ICs 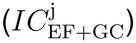based on their respective binding and unbinding rates *K*_on_ and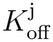
8. *IC*_SCM_ was transported to FDCs at a rate *K*_trans−FDC_. The resultant ODE equations are described below, with the parameters and their estimation detailed in TableS1:

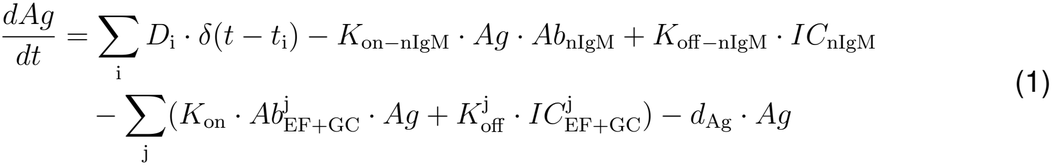

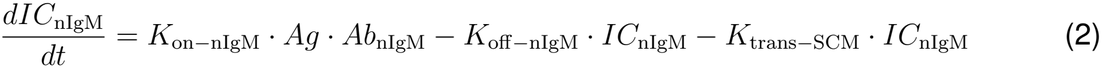

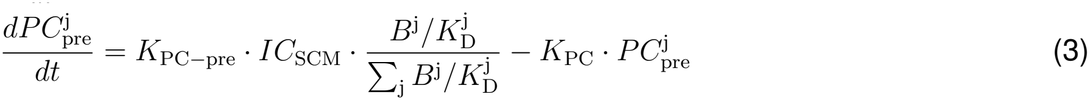

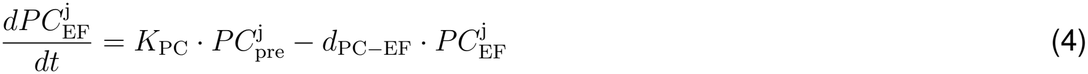

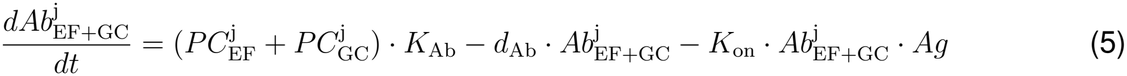

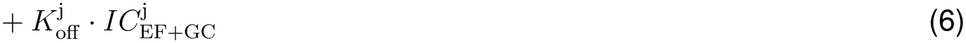

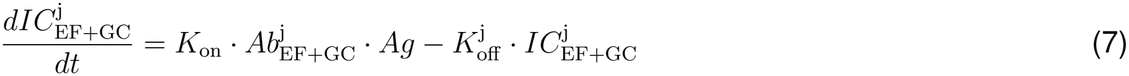

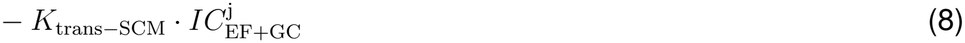

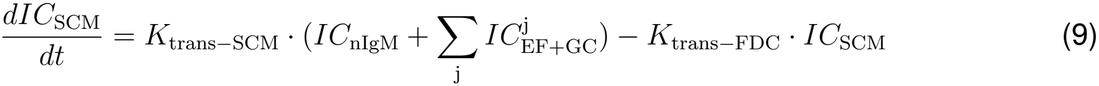

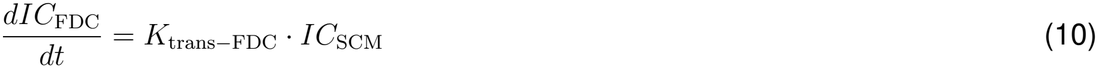

### GC founder cell activation

Post immunization, naive B cell clones within secondary lymphoid organs compete for antigen presented by subcapsular sinus macrophages (*IC*_SCM_) and for other activation signals^100,119^. Due to the time taken for initial Tfh cell priming and for B-T cell interactions, GC seeding by founder cells begins at day ∼ 4 post immunization^6,56^. Moreover, GC seeding is experimentally noted to be restricted beyond day 6 post immunization for the bolus case^112^.

In cognizance of the above, we modelled the influx of founder cells within GCs as being dependent on *IC*_SCM_ and its associated integral over time, AUC_IC−SCM_(*t*_d*ay*_) calculated for each day *t*_d*ay*_. AUC_IC−SCM_(*t*_d*ay*_) was assumed to contribute to the generation of GC founder cells over a period of 3 days starting at day 4 post immunization for *t*_day_ *≤* 3 and with a lag of 3 days for subsequent values of *t*_day_. The GC seeding signal, *S*_GC_(*t*_d*ay*_), was then obtained by summing the relevant AUC_IC−SCM_(*t*_d*ay*_) contributions and was assumed to be directly proportional to the GC founder B cell influx rate, *K*_seed_(*t*_d*ay*_), with a normalization constant *κ. κ* was estimated as 8.42 × 10^11^ cells M^−1^ hr^−2^ such that *K*_seed_(*t*_d*ay*_) has a value of 2.5 cells hr^−1^, resulting in about 180 B cell clones seeding GCs for bolus immunization, which was also consistent with experiments^49^. For all other immunisations, *K*_seed_(*t*_d*ay*_) was capped at 5 cells hr^−1^. Additionally, B cell clones with higher frequencies (*B*^j^) and affinities 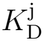 limited to the physiological range 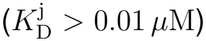are more competitive and likely to seed GCs^55^. Thus, 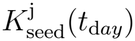, which was the rate of GC founder cell influx for naive B cell clone *j*, was proportional to the clone’s affinity and frequency. This leads to the following mathematical equations:

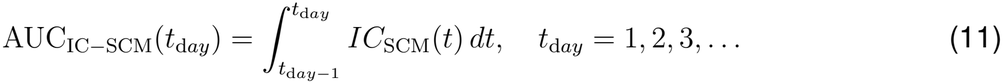

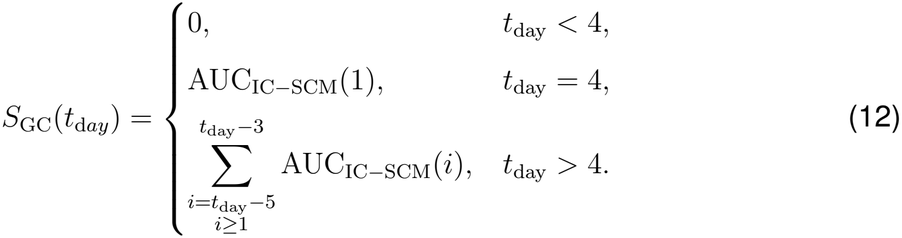

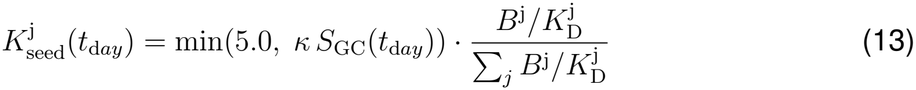

### GC Simulation Model

The GC mathematical model used here is adapted from earlier versions with modifications^78,82,104,111^. A comprehensive description is presented below. Used acronyms are: DZ for dark zone, LZ for light zone, Tfh for T follicular helper cell, FDC for follicular dendritic cell.

### Space representation

All reactions take place on a three-dimensional discretized space with a rectangular lattice with lattice constant of Δ*x* = 5 *μ*m. Every lattice node can be occupied by a single cell only.

### Shape space for antibodies

Antibodies are represented on a four (*d* = 4) dimensional shape space^141^. The shape space is restricted to a size of 15 positions per dimension, thus only considering antibodies with a minimum affinity to the antigen. The optimal clone *φ*^*^ is positioned in the centre of the shape space. A position on the shape space *φ* is attributed to each B cell. The 1-Norm with respect to the optimal clone 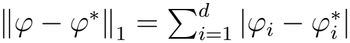, i.e., the minimum number of mutations required to reach it (mutation distance), is used as a measure for the antigen binding probability. The binding probability is calculated from the Gaussian distribution with width Γ= 3.2 (similar to^81^):

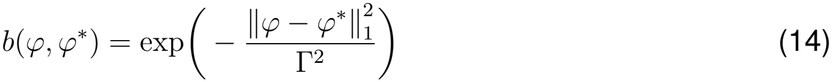

### B cell phenotypes

Three B cell phenotypes are distinguished: DZ B cells, LZ B cells, and plasma cells. The different phenotypes characterize the cell properties and are not meant as localization within the GC zones. DZ B cells divide, mutate, and migrate. LZ B cells also migrate and undergo the different stages of the selection process. Plasma cells migrate and produce antibodies.

### GC initialization

The model starts from 200 FDCs, 300 stromal cells, and no B cells. Additionally, for bolus immunisation, 200 Tfh cells are assumed, whereas for the two-week ED immunisation, two-fold, i.e., 400 Tfh cells are assumed, analogous to experimental observations^64^. For the two-dose ED immunisation, the number of Tfh cells is calculated by linearly interpolating these values for the two-week ED and the bolus immunisations based on the corresponding maximal free FDC antigen post immunisation. Tfh are randomly distributed on the lattice and occupy a single node each. Stromal cells are restricted to the DZ (see section Chemokine distribution for their function). FDCs are restricted to the upper half of the reaction sphere, occupy one node by their soma and have 6 dendrites of 40 *μ*m length each. The presence of dendrites is represented as a lattice-node property and thus, visible to B cells. The dendrites are treated as transparent for B cell or Tfh migration such that they do not inhibit cell motility.

GCs were initialized by the entry of founder cells of B cell clone *j* at a rate 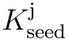(calculated in GC founder cell activation). Within GCs, founder cells were mapped to appropriate clone-specific mutation distances (ranging from 8 to 4) based on their 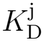values (ranging from 10 to 0.1 *μ*M). To do this, *K*_D_ intervals were defined as ]50, 10], ]10, 5], ]5, 1], ]1, 0.5] and ]0.5, 0.1]. As the first 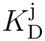 interval had the lowest affinity, it was assumed to have the largest mutation distance of 8. For each successive 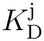interval, the associated mutation distance decreased by one. All founder cells were assumed to follow identical selection rules within the GC. Masking by antibodies derived from GC-exiting plasma cells was always present (unless specified otherwise).

### Antigen-presentation by FDCs

*IC*_FDC_ obtained from Eq.10 was converted from concentration in M to discrete antigen portions per FDC. This was done by assuming that the bolus immunization under standard settings resulted in the deposition of 1, 200 antigen portions on each FDC, which were distributed onto the lattice nodes occupied by FDC-soma or FDC-dendrite. For other immunizations, such as ED immunization, the number of antigen portions per FDC was scaled proportional to the relevant *IC*_FDC_ values. One antigen portion here corresponded to the number of antigen molecules taken up by a B cell upon successful contact with an FDC. For multiple epitopes, a single antigen with multiple epitopes was considered. Here, antigenic degradation was assumed to be minimal, such that each antigen deposit on the FDC had all its epitopes intact. Therefore, all epitopes were presented in equal stoichiometry on the FDC. Additionally, B cells could take up the entire antigen upon successful interaction, following which all epitopes displayed on the relevant FDC site were decreased by one. All these are important changes from^78^.

For all scenarios with multiple epitopes simulated here, the epitopes were assumed to be structurally dissimilar to minimize B cell crossreactivity. In addition, it was assumed that the epitopes were spatially separated such that the AEM directed towards one epitope did not alter B cell binding to other epitopes. To implement these two assumptions, the positions of the epitopes were chosen sufficiently far apart, i.e., at positions [1, 1, 1, 1], [13, 13, 13, 13] and [1, 1, 14, 14] respectively, of the shape space grid (see Shape space for antibodies).

### Antigen-antibody interaction on FDCs

High affinity antibodies capable of mediating AEM in this work are mainly sourced from plasma cells of the GC reaction (see section Antibody sources below) and are represented in the 4-dimensional shape space with 15 positions in each direction. The quantity of interest is the amount of free antigen at each FDC site when antibodies are present and changing over time. As it is not feasible to calculate the amount of free antigen at each site for all possible antibody types,11 bins, *B*_ij_, with *i* element of [0, …, 10] based on antibody-binding-probability were introduced, where the binding probability was defined relative to an antigen-epitope *j*. Thus every epitope gives rise to its own antibody distribution on the bins. We assumed a constant on-rate *k*_on_ = 10^6^ mol^−1^ s^−1^ ^142^ and a variable off-rate

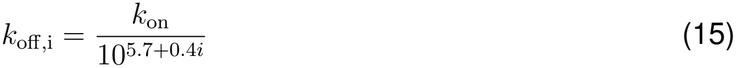

mimicking a dissociation constant that varies over 4 orders of magnitude. At each FDC site *x*, the chemical kinetics equation for the immune complexes *C*_ij_(*x*) formed between antibodies in bin *i* and epitope *j*

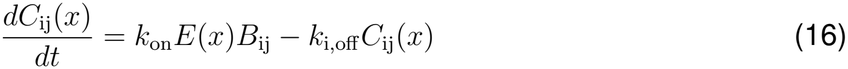

was solved for every epitope *j* in order to determine the amount of free antigen *E*(*x*) at this site. Only this amount of antigen is available for B cells to bind antigen with probability according to Eq.14. In addition to the above, competitive binding between B cells and antibodies for the calculated free epitopes is assumed^70^. This is implemented by scaling down the binding probability of B cells in Eq.14 as

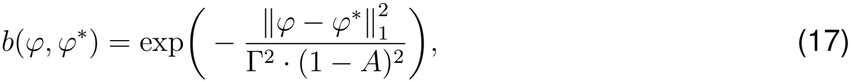

where *A* is the average binding probability of all antibodies present.

### DZ B cell division

The average cell cycle duration of 7 h of DZ B cells is varied for each B cell according to a Gaussian distribution. This is needed to get desynchronization of B cell division. The cell cycle is decomposed into four phases (G1, S, G2, M) in order to localize mitotic events if this is needed. Each founder cell divides a number of times before differentiating to the LZ phenotype for the first time. Six divisions was the number of divisions found in response to the extreme stimulus with anti-DEC205-OVA^59,82^. Each selected B cell divides a number of times determined by the interaction with Tfh (see below, LZ B cell selection). The parameters of the interaction with Tfh are tuned such that the mean number of divisions is in the range of two^106^. This value is required in order to maintain a DZ to LZ ratio in the range of two^59,82^. A division requires free space on one of the Moore neighbors of the dividing cell. Otherwise the division is postponed until a free Moore neighbor is available. At every division the encoded antibody can mutate with a probability of 0.5^143,144^. This corresponds to a shift in the shape space to a von Neumann neighbor in a random direction. Upon selection by Tfh the mutation probability is individually reduced from *m*_max_ = 0.5 down to *m*_min_ = 0 in an affinity-dependent way following

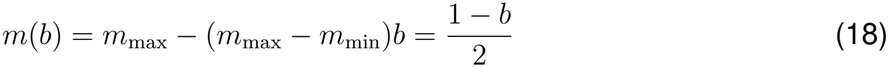

with b from Eq.14^145^. Thus, after recycling DZ B cells can acquire reduced mutation probabilities. This mechanism is motivated by the observation that B cell receptor internalization enhances the activation of the kinase Akt^146^ which, in turn, suppresses activation induced cytosine deaminase (AID)^147^. AID is required for somatic hypermutation, such that this provides an affinity dependent downregulation of the mutation frequency^148^. Although, there is no formal proof of this mechanism, a similarly downregulation of AID was observed for B cells undergoing a high number of proliferations (clonal bursts) in the DZ^149^. B cell division of B cells that previously acquired antigen and have been selected by Tfh distribute the retained antigen asymmetrically to the daughters^150^. The model assumes asymmetric division in 72% of the cases, which is supported by experimental observations (see^150^ and Figure S1 in^82^). If division is asymmetric, one daughter gets all the retained antigen while the other gets none, which approximates the value of 88% found in^150^. Mutation is suppressed in B cells with retained antigen. After the required number of divisions, the B cell differentiates with a rate of in 1/6 min to the LZ phenotype. All B cells that kept the antigen up to this time, differentiate to plasma cells, upregulate CXCR4, and leave the GC in direction of the T zone.

### LZ B cell selection

LZ B cells can be in the states unselected, FDC-contact, FDC-selected, Tfh-contact, selected, apoptotic.

### Unselected

LZ B cells migrate and search for contact with FDCs loaded with antigen in order to collect antigen for 0.7 h. If an FDC soma or dendrite is present at the position of the B cell, the B cell attempts to establish contact to the epitope with highest affinity to the B cell receptor. Binding is affinity dependent and happens with the probability *b* in Eq.14. If the available number of antigen portions at the specific FDC site drops below 20 the binding probability *b* is linearly reduced with the number of available portions. If successful, the B cell switches to the state *FDC-contact* ; otherwise the B cell continues to migrate. Further binding-attempts are prohibited for 1.2 min. At the end of the antigen collection period, B cells switch to the state *FDC-selected*. If a LZ B cell fails to collect any antigen at this time it switches to the state *apoptotic*.

### FDC-contact

LZ B cells remain immobile (bound) for 3 min^95^ and then return to the state *unselected*. The counter for the number of successful antigen uptake events is increased by one and the FDC reduces its locally available antigen portions by one.

### FDC-selected

B cells search for contact with Tfh. If they meet a Tfh they switch to the state *Tfh-contact*.

### Tfh-contact

LZ B cells remain immobile for 6 min. In this time the bound Tfh, which may also be bound to other B cells, polarizes to the bound B cell with highest number of successful antigen uptakes. Only this B cell receives Tfh signals and accumulate those. After the binding time, the B cell detaches and returns to the state *FDC-selected*. It continues to search and bind Tfh cells until the Tfh search time of 3 h is over. Then, it switches to the state *apoptotic* if the accumulated Tfh-signaling time remained below 30 min. Otherwise it switches to the state *selected*.

### Selected

LZ B cells keep the LZ phenotype for six hours and desensitize for CXCL13, thus perform a random walk. During that time they re-enter cell cycle and progress through the cell cycle phases. Then they recycle back to the DZ phenotype with a rate of 1/6 min and memorize the amount of collected antigen as well as the cell cycle phase they have achieved by this time.

The number of divisions *P* (*A*) the recycled BCs will do is derived from the amount of collected antigen *A*, which reflects the amount of pMHC presented to Tfh and the affinity of the BCR for the antigen, according to

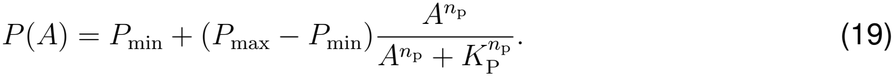

The minimum number of division is set to one *P*_min_ = 1 in order to avoid recycling events without further division. It is limited by 6 divisions in the best case, which is motivated by anti-DEC205-OVA experiments in which DEC205+/+ BCs received abundant antigen which increased pMHC presentation to a maximum^59^. The population dynamics *in vivo* and *in silico* only matched when the number of divisions was increased to six in the simulation^82^ suggesting that the strongest possible pMHC presentation to Tfh cells induces six divisions *P*_max_ = 6. The Hill-coefficient *n*_p_ = 1.8.

The half value *K*_P_ remained to be determined, which denotes the amount of antigen collected by B cells at which the number of divisions becomes half maximal. The number of collected antigen portions varies between zero and a maximum determined by the duration of the antigen collection phase, the duration of each B cell interaction with FDCs, and the migration time between two antigen presenting sites. The numbers of successful B cell-FDC encounters as observed in the simulations served as estimate of Amax. For an intermediate antigen uptake of *A*_0_ = 3, the resulting number of divisions has to be *P*_0_ = 2 in order to be in agreement with the mean number of divisions in the range of two^106^, which leads to the condition:

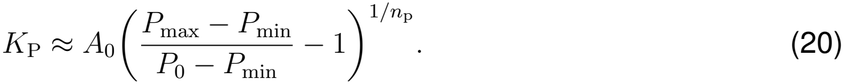

### Apoptotic

LZ BCs remain on the lattice for 6 hours before they are deleted. They continue to be sensitive to CXCL13 during this time.

### Antibody sources

#### Plasma cells

Plasma cells (*Q*_ij_) from the GC reaction are collected and memorized together with the affinity of the encoded antibody to the epitopes. Their life time is assumed longer than the duration of the GC reaction. Plasma cells are attributed to the different affinity bins for each epitope and further differentiate to an antibody forming plasma cell according to a linear rate equation with a rate of ln(2) day^−1^, i.e., with a half life of one day. All plasma cells produce antibodies *B*_ij_, attributed to bin *i* for each epitope *j*

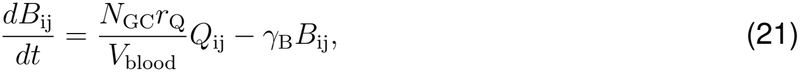

where *r*_Q_ = 3 × 10^−18^ mol h^−1^ is the production rate per cell^151^ and *γ*_B_ = ln(2)/(14 day) is the degradation rate of antibodies. The produced antibodies are assumed to distribute over the whole organism. The sum of all *N*_GC_ GC reactions in the organism is diluted over the mouse blood volume *V*_blood_ and adds up to the total antibody concentration found in the simulated GC. The factor *N*_GC_/*V*_blood_ = 10 ml^−1^ was assumed. This setting implies that antibodies are homogeneously distributed over the space of the simulated GC. An alternative source of antibodies comes from their injection.

#### Chemokine distribution

Two chemokines CXCL12 and CXCL13 are considered. CXCL13 is produced by FDCs in the LZ with 10 nmol h^−1^ and FDC while CXCL12 is produced by stromal cells in the DZ with 400 nmol h^−1^ and stromal cell. As both cell types are assumed to be immobile, chemokine distributions were pre-calculated once and the resulting steady state distributions were used in all simulations.

#### Chemotaxis

DZ and LZ BCs regulate their sensitivity to CXCL13 and CXCL12, respectively. This is true in all BC states unless stated otherwise. All BCs move with a target speed of 7.5 *μ*m min^−1^. This leads to a slightly lower observable average speed of *≈* 6 *μ*m min^−1^. BCs have a polarity vector that determines their preferential direction of migration. The polarity vector 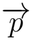 is reset every 1.5 min into a new direction using the chemokine distribution *c* as

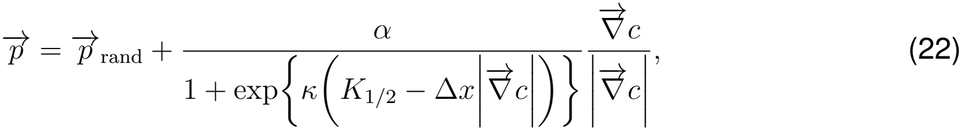

Where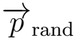 is a random polarity vector and the turning angle is sampled from the measured turning angle distribution (^107^, Figure S1B). *α* = 3 determines the relative weight of the chemotaxis and random walk, *K*_1/2_ = 2 × 10^11^ mol determines the gradient of half maximum chemotaxis weight, and *κ* = 10^10^ mol^−1^ determines the steepness of the weight increase.

BCs de- and re-sensitize for their respective chemokine depending on the local chemokine concentration: The desensitization threshold is set to 4.5 nmol and 0.08 nmol for CXCL12 and CXCL13, respectively, which avoids cell clustering in the centre of the zones. The resensitization threshold is set at 2/3 and 3/4 of the desensitization threshold for CXCL12 and CXCL13, respectively. BCs can only migrate if the target node is free. If occupied and the neighbor cell is to migrate in the opposite direction (negative scalar product of the polarity vectors) both cells are exchanged with a probability of 0.5. This exchange algorithm avoids lattice artifacts leading to cell clusters. Tfh cells do random walk with a preferential directionality to the LZ: The polarity vector 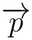 of Tfh cells is determined from a mixture of random walk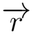 and the direction of the LZ 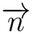 by

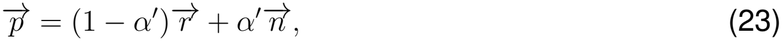

where *α*^*′*^ = 0.1 is the weight of chemotaxis. This weight leads to a dominance of random walk with a tendency to accumulate in the LZ as found in experiment. Tfh cells migrate with an average speed of 10 *μ*m min^−1^ and repolarize every 1.7 minutes^152^. Plasma cell motility is derived from plasma cell motility data to 3 *μ*m min^−1^ with a persistence time of 0.75 minutes^107^.

#### GC B cell invasion

After productive GCs are established by founder B cells, naive B cells can still enter the LZ and scan for antigen on FDCs^95^. These invaders can thus participate in GC affinity maturation depending on their fitness relative to contemporary GC B cells^51,53^. Accordingly, to model GC B cell invaders, we assumed naive B cells enter GCs at a frequency proportional to their clonal frequencies and an overall rate *K*_0_ of 3.5 cells h^−1^. Thus, invasion due to a clone *i* was

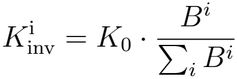

For this, a LZ unselected B cell was created at a random position and it attempted to acquire selection signals based on the same principles as for other B cells derived from founder B cells. These invader B cells in the LZ, which successfully acquired antigen and Tfh signals, then migrated to the DZ, where they proliferated as other GC founder B cells. The simulations tracked the clonal origins of B cells and whether they entered the GC as early founders or late-stage invaders, thus allowing the quantification of these populations in GCs.

### Quantification and statistical analysis

All statistical comparisons were performed with the non-parametric Wilcoxon Rank-Sum (Mann-Whitney U) test using the wilcox.text function in R. The obtained P-values were then adjusted for multiple testing using the Benjamini-Hochberg approach. Statistical significance is indicated everywhere by asterisks (^*^P< 0.05, ^**^P< 0.01, ^***^P< 0.001. For every parameter set, we simulated 48 GCs to obtain sufficient statistics. The means and standard deviations of various quantities were calculated by averaging across GCs.

## Notes

### Competing Interest Statement

The authors have declared no competing interest.

