## Supplementary Table and Figures for "Antibody-Epitope-Masking May Explain How Germinal Centre Selection Can Be Stringent Yet Permissive"

### Supplementary Tables

| **Model Parameters** | | | |
| --- | --- | --- | --- |
| **Parameter** | **Value** | **Description** | **Notes/Source** |
| **Natural IgM (nIgM)** | | | |
| $K_{\mathrm{on-nIgM}}$ | $10^{4}\,\mathrm{M^{-1}\,s^{-1}}$ | Association rate | nIgMs are low affinity. |
| $K_{\mathrm{off-nIgM}}$ | $1\,\mathrm{s^{-1}}$ | Dissociation rate | |
| $Ab_{\mathrm{nIgM}}$ | $10^{-8}\,\mathrm{M}$ | Baseline concentration | Ref[1]. |
| **Plasma cell activation and associated antibodies** | | | |
| $K_{\mathrm{on}}$ | $10^{6}\,\mathrm{M^{-1}\,s^{-1}}$ | Association rate | Affinities are higher and equal to those of the generating B cell[2]. |
| $K_{\mathrm{off}}$ | $0.1\text{–}10\,\mathrm{s^{-1}}$ | Dissociation rate | |
| $d_{\mathrm{Ab}}$ | $0.0495\,\mathrm{day^{-1}}$ | Antibody decay rate | Refs[3]. |
| $K_{\mathrm{Ab}}$ | $3 \times 10^{-18}\,\mathrm{mol\,h^{-1}}$ | Antibody production rate per plasma cell | Refs[3–5]. |
| $K_{\mathrm{PC-pre}}$ | $7.57 \times 10^{11}\,\mathrm{cells\,M^{-1}\,s^{-1}}$ | Pre-$PC_{\mathrm{EF}}$ formation rate | Value selected such that bolus dose generates $\sim 0.67\,\mathrm{nM}$ antibodies by day $14$[6]. |
| $K_{\mathrm{PC}}$ | if $t < 4\,\mathrm{day}$,<br>$\dfrac{1}{7-t}\,\mathrm{day^{-1}}$<br>else,<br>$\dfrac{1}{3}\,\mathrm{day^{-1}}$ | $PC_{\mathrm{EF}}$ differentiation rate | Phenomenologically approximates the delay, i.e., (a) variable due to Tfh cell priming and T-B cell interactions (initially $4$ days and decreases to $0$) and (b) fixed due to proliferation and differentiation ($3$ days)[7–9]. |
| $d_{\mathrm{PC-EF}}$ | $0.1386\,\mathrm{day^{-1}}$ | $PC_{\mathrm{EF}}$ decay rate | $PC_{\mathrm{EF}}$ are short lived[9,10]. |
| **Antigen dynamics** | | | |
| $d_{\mathrm{Ag}}$ | $3\,\mathrm{day^{-1}}$ | Free antigen decay rate | Free antigen is cleared quickly[6,11,12]. |
| $K_{\mathrm{trans-FDC}}$ | $1\,\mathrm{h^{-1}}$ | FDC transport rate | Kinetics are assumed to be fast[6,11,13–15]. |
| $K_{\mathrm{trans-SCM}}$ | $1\,\mathrm{h^{-1}}$ | SCS-M$\Phi$ transport rate | |

Table S1: Model parameters for antigen trafficking model.

### Supplementary figures 2

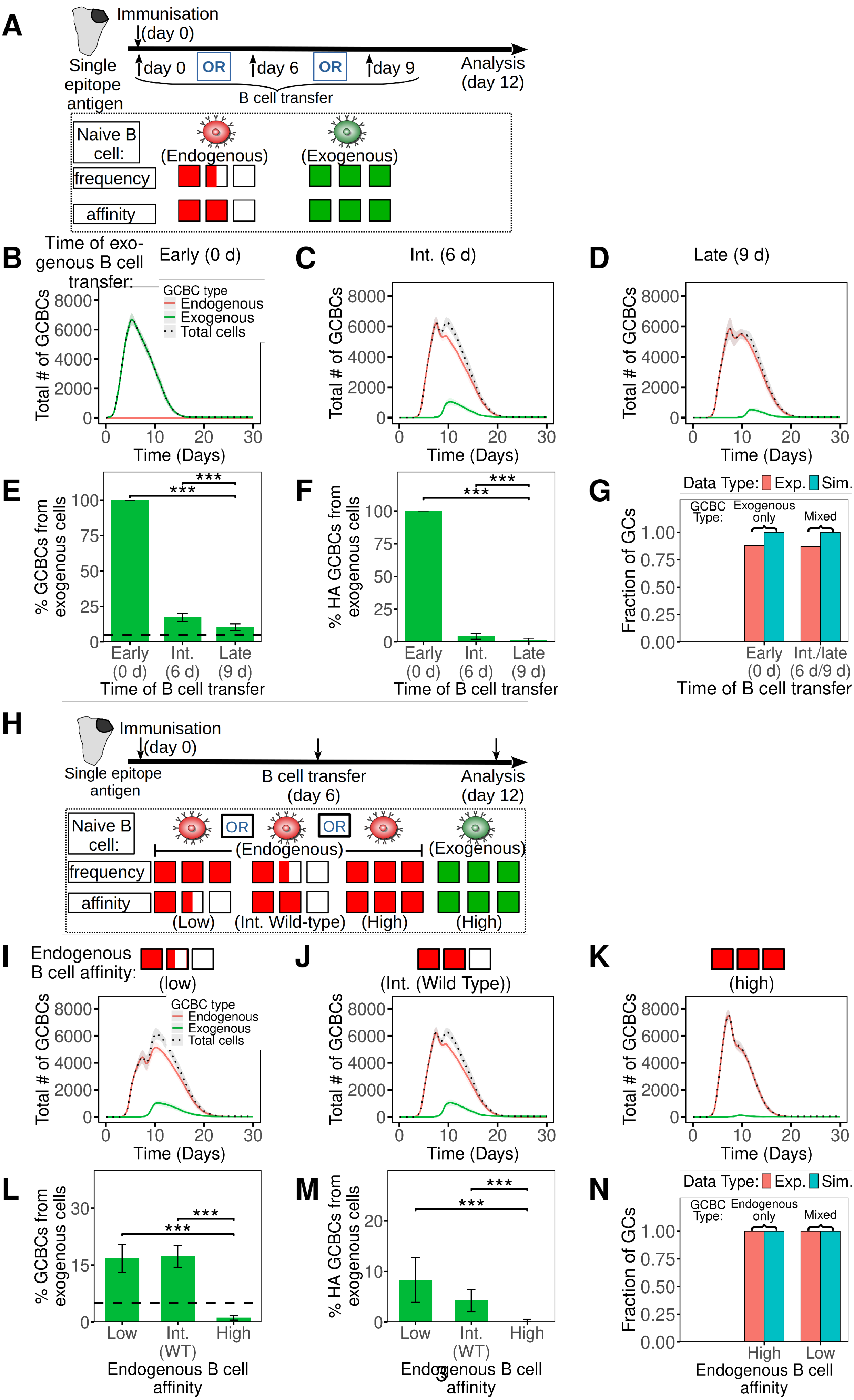


A
Immunisation (day 0)
Single epitope antigen
day 0
OR
day 6
OR
day 9
B cell transfer
Analysis (day 12)
Naive B cell:
(Endogenous)
(Exogenous)
frequency
affinity
Time of exogenous B cell transfer:
B
Early (0 d)
GCBC type
Endogenous
Exogenous
Total cells
Total # of GCBCs
0 2000 4000 6000 8000
0 10 20 30
Time (Days)
C
Int. (6 d)
Total # of GCBCs
0 2000 4000 6000 8000
0 10 20 30
Time (Days)
D
Late (9 d)
Total # of GCBCs
0 2000 4000 6000 8000
0 10 20 30
Time (Days)
E
% GCBCs from exogenous cells
0 25 50 75 100
***
***
Early (0 d)
Int. (6 d)
Late (9 d)
Time of B cell transfer
F
% HA GCBCs from exogenous cells
0 25 50 75 100
***
***
Early (0 d)
Int. (6 d)
Late (9 d)
Time of B cell transfer
G
Data Type: Exp. Sim.
GCBC Type:
Exogenous only
Mixed
Fraction of GCs
0.00 0.25 0.50 0.75 1.00
Early (0 d)
Int./late (6 d/9 d)
Time of B cell transfer
H
Immunisation (day 0)
Single epitope antigen
B cell transfer (day 6)
Analysis (day 12)
Naive B cell:
OR
OR
(Endogenous)
(Exogenous)
frequency
affinity
(Low)
(Int. Wild-type)
(High)
(High)
Endogenous B cell affinity:
I
(low)
GCBC type
Endogenous
Exogenous
Total cells
Total # of GCBCs
0 2000 4000 6000 8000
0 10 20 30
Time (Days)
J
(Int. (Wild Type))
Total # of GCBCs
0 2000 4000 6000 8000
0 10 20 30
Time (Days)
K
(high)
Total # of GCBCs
0 2000 4000 6000 8000
0 10 20 30
Time (Days)
L
% GCBCs from exogenous cells
0 15 30
***
***
Low
Int. (WT)
High
Endogenous B cell affinity
M
% HA GCBCs from exogenous cells
0 10 20
***
***
Low
Int. (WT)
High
Endogenous B cell affinity
N
Data Type: Exp. Sim.
GCBC Type:
Endogenous only
Mixed
Fraction of GCs
0.00 0.25 0.50 0.75 1.00
High
Low
Endogenous B cell affinity

Figure S1: **Dynamics of *in silico* GC B cell invasion in adoptive transfer experiments (single-epitope setting) with slower invasion rate ($2.8\,\mathrm{cells\,hr^{-1}}$).** (A, H) Experiment schematic[16] replicated *in silico*. Post bolus immunisation with NP-OVA at day $0$, high affinity exogenous B cells ($10^7\,\mathrm{B1-8^{hi}}$ cells, $0.2\,\mu\mathrm{M}$) were transferred (A-G) in wild-type C57BL/6 mice at $0$, $6$ or $9$ days post immunisation or (H-N) in mice with low ($\mathrm{B1-8^{lo}}$ knock-in), intermediate (wild-type) or high ($\mathrm{B1-8^{hi}}$ knock-in) affinity naive B cells at day $6$ post immunisation. Analysis of GC B cells was performed on day $12$. GC B cell characteristics from simulations: (B-D and I-K) Total GC B cells (derived from founder and invader B cells), (E and L) % of exogenously derived GC B cells with an *in silico* detection threshold chosen as $5$% indicated by the dashed line, (F and M) % of high affinity exogenously derived GC B cells ($\leq 0.007\,\mu\mathrm{M}$). Fraction of GCs with B cells of (G) only exogenous origin or of both endogenous and exogenous origin (mixed) and with (N) only endogenous origin or of both endogenous and exogenous origin, with experimental data from[16]. Means (bars and lines) and standard deviations (shaded areas and error bars) were calculated across $48$ simulations. Colored boxes in A and H represent classes of the frequencies and affinities of naive B cells and do not reflect actual values or scale. P-values were obtained from the two-sided non-parametric Wilcoxon Rank-Sum (Mann-Whitney U) test, which was performed using the wilcox.test function in R and adjusted for multiple testing using the Benjamini-Hochberg approach. Statistical significance is indicated by asterisks ($^{*}\mathrm{P} < 0.05$, $^{**}\mathrm{P} < 0.01$, $^{***}\mathrm{P} < 0.001$).

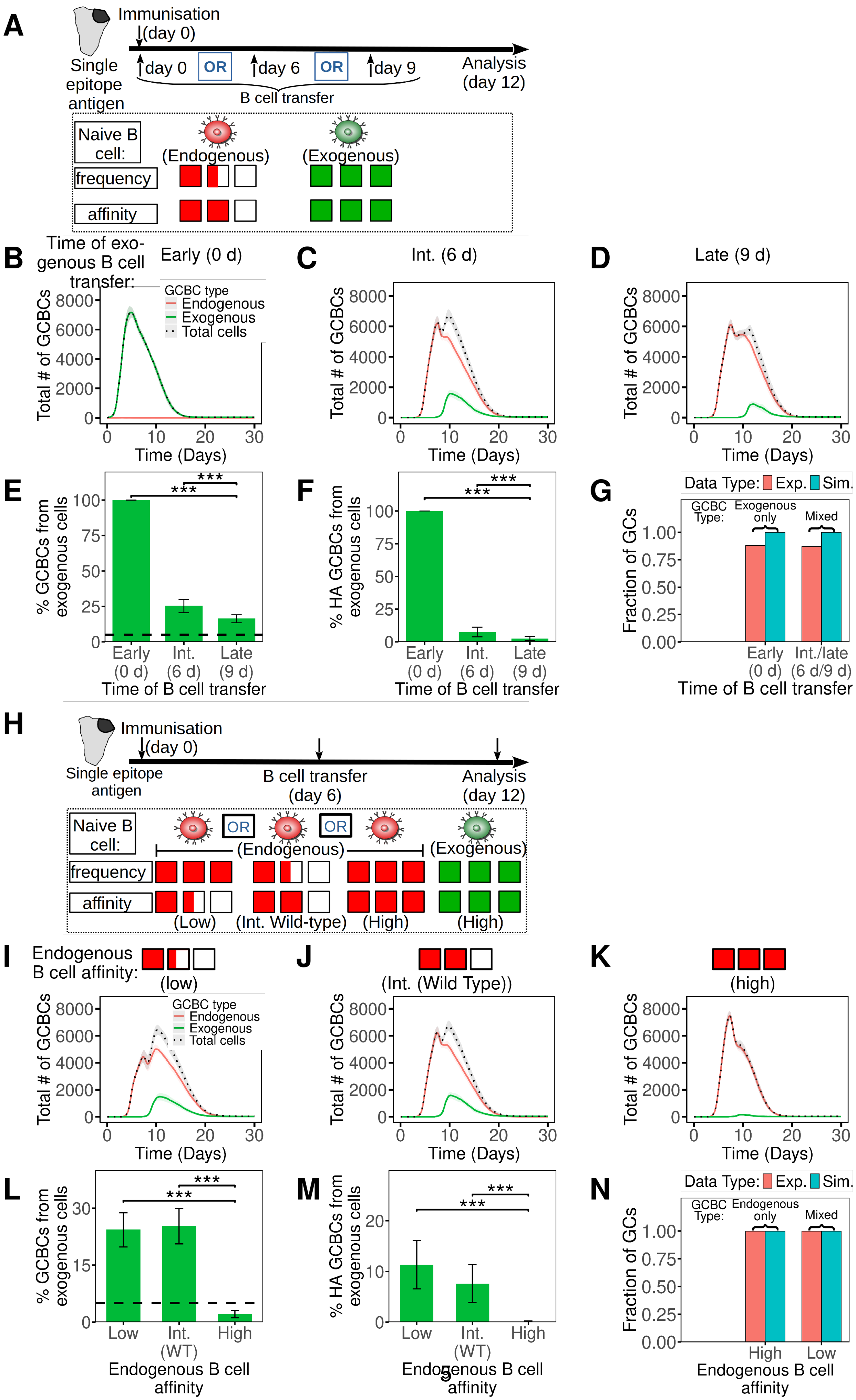

A
Immunisation (day 0)
Single epitope antigen
day 0
OR
day 6
OR
day 9
B cell transfer
Analysis (day 12)
Naive B cell:
(Endogenous)
(Exogenous)
frequency
affinity
B
Time of exogenous B cell transfer:
Early (0 d)
GCBC type
Endogenous
Exogenous
Total cells
Total # of GCBCs
8000
6000
4000
2000
0
0 10 20 30
Time (Days)
C
Int. (6 d)
Total # of GCBCs
8000
6000
4000
2000
0
0 10 20 30
Time (Days)
D
Late (9 d)
Total # of GCBCs
8000
6000
4000
2000
0
0 10 20 30
Time (Days)
E
% GCBCs from exogenous cells
100
75
50
25
0
***
***
Early (0 d)
Int. (6 d)
Late (9 d)
Time of B cell transfer
F
% HA GCBCs from exogenous cells
100
75
50
25
0
***
***
Early (0 d)
Int. (6 d)
Late (9 d)
Time of B cell transfer
G
Data Type: Exp. Sim.
GCBC Type:
Exogenous only
Mixed
Fraction of GCs
1.00
0.75
0.50
0.25
0.00
Early (0 d)
Int./late (6 d/9 d)
Time of B cell transfer
H
Immunisation (day 0)
Single epitope antigen
B cell transfer (day 6)
Analysis (day 12)
Naive B cell:
OR
OR
(Endogenous)
(Exogenous)
frequency
affinity
(Low)
(Int. Wild-type)
(High)
(High)
I
Endogenous B cell affinity:
(low)
GCBC type
Endogenous
Exogenous
Total cells
Total # of GCBCs
8000
6000
4000
2000
0
0 10 20 30
Time (Days)
J
(Int. (Wild Type))
Total # of GCBCs
8000
6000
4000
2000
0
0 10 20 30
Time (Days)
K
(high)
Total # of GCBCs
8000
6000
4000
2000
0
0 10 20 30
Time (Days)
L
% GCBCs from exogenous cells
30
15
0
***
***
Low
Int. (WT)
High
Endogenous B cell affinity
M
% HA GCBCs from exogenous cells
20
10
0
***
***
Low
Int. (WT)
High
Endogenous B cell affinity
N
Data Type: Exp. Sim.
GCBC Type:
Endogenous only
Mixed
Fraction of GCs
1.00
0.75
0.50
0.25
0.00
High
Low
Endogenous B cell affinity

Figure S2: **Dynamics of *in silico* GC B cell invasion in adoptive transfer experiments (single-epitope setting) with faster invasion rate ($4.2\,\mathrm{cells\,hr^{-1}}$).** (A, H) Experiment schematic[16] replicated *in silico*. Post bolus immunisation with NP-OVA at day $0$, high affinity exogenous B cells ($10^7\,\mathrm{B1-8^{hi}}$ cells, $0.2\,\mu\mathrm{M}$) were transferred (A-G) in wild-type C57BL/6 mice at $0$, $6$ or $9$ days post immunisation or (H-N) in mice with low ($\mathrm{B1-8^{lo}}$ knock-in), intermediate (wild-type) or high ($\mathrm{B1-8^{hi}}$ knock-in) affinity naive B cells at day $6$ post immunisation. Analysis of GC B cells was performed on day $12$. GC B cell characteristics from simulations: (B-D and I-K) Total GC B cells (derived from founder and invader B cells), (E and L) % of exogenously derived GC B cells with an *in silico* detection threshold chosen as $5$% indicated by the dashed line, (F and M) % of high affinity exogenously derived GC B cells ($\leq 0.007\,\mu\mathrm{M}$). Fraction of GCs with B cells of (G) only exogenous origin or of both endogenous and exogenous origin (mixed) and with (N) only endogenous origin or of both endogenous and exogenous origin, with experimental data from[16]. Means (bars and lines) and standard deviations (shaded areas and error bars) were calculated across $48$ simulations. Colored boxes in A and H represent classes of the frequencies and affinities of naive B cells and do not reflect actual values or scale. P-values were obtained from the two-sided non-parametric Wilcoxon Rank-Sum (Mann-Whitney U) test, which was performed using the wilcox.test function in R and adjusted for multiple testing using the Benjamini-Hochberg approach. Statistical significance is indicated by asterisks ($^{*}$P$< 0.05$, $^{**}$P$< 0.01$, $^{***}$P$< 0.001$).

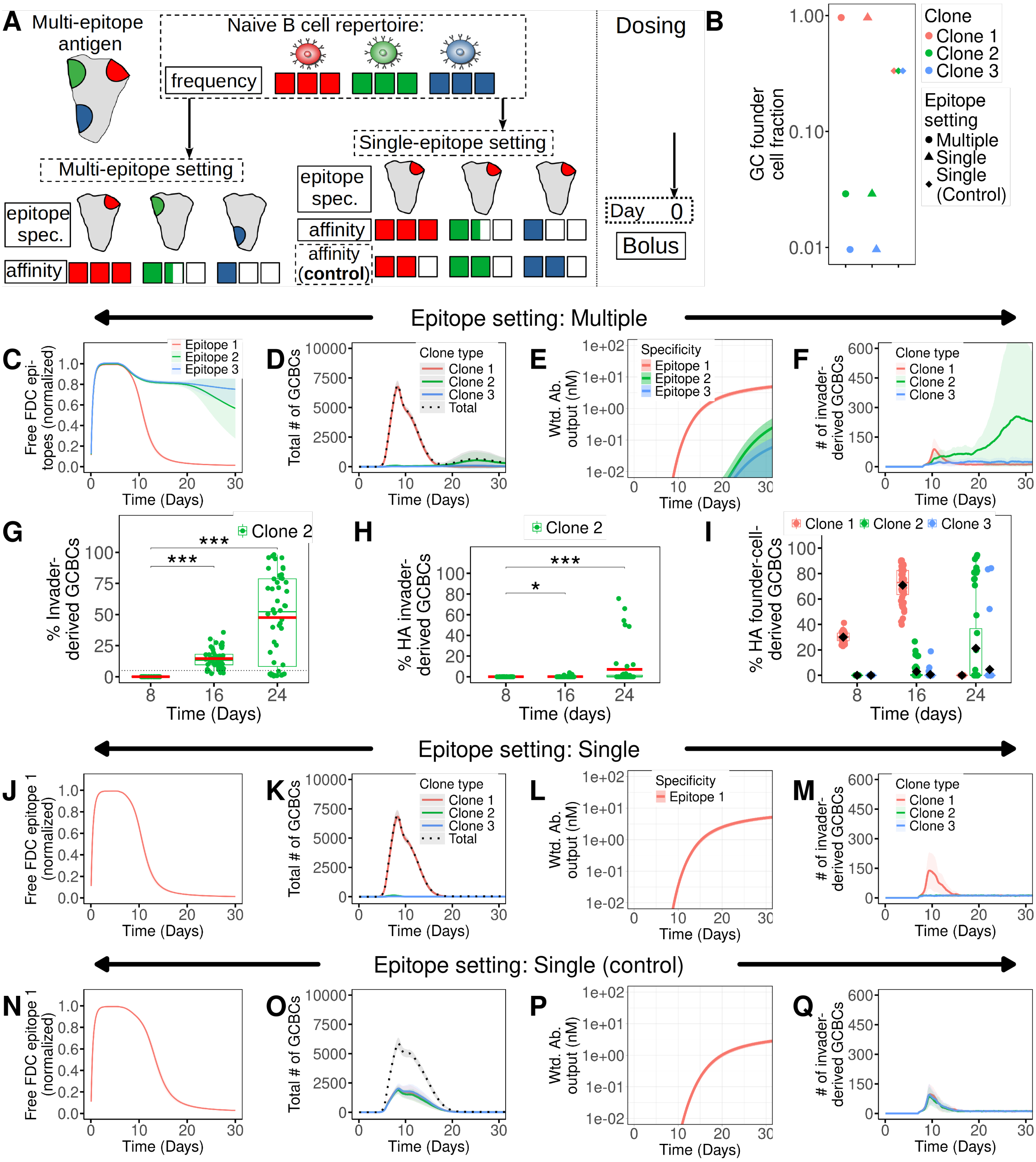

A
Multi-epitope antigen
Naive B cell repertoire:
frequency
Multi-epitope setting
epitope spec.
affinity
Single-epitope setting
epitope spec.
affinity
affinity (control)
Dosing
Day 0
Bolus
B
GC founder cell fraction
1.00
0.10
0.01
Clone
Clone 1
Clone 2
Clone 3
Epitope setting
Multiple
Single
Single (Control)
Epitope setting: Multiple
C
Free FDC epi-topes (normalized)
0.0 0.2 0.4 0.6 0.8 1.0
Epitope 1
Epitope 2
Epitope 3
0 10 20 30
Time (Days)
D
Total # of GCBCs
0 2500 5000 7500 10000
Clone type
Clone 1
Clone 2
Clone 3
Total
0 10 20 30
Time (Days)
E
Wtd. Ab. output (nM)
1e-02 1e-01 1e+00 1e+01 1e+02
Specificity
Epitope 1
Epitope 2
Epitope 3
0 10 20 30
Time (Days)
F
# of invader-derived GCBCs
0 150 300 450 600
Clone type
Clone 1
Clone 2
Clone 3
0 10 20 30
Time (Days)
G
% Invader-derived GCBCs
0 25 50 75 100
Clone 2
***
***
8 16 24
Time (Days)
H
% HA invader-derived GCBCs
0 20 40 60 80 100
Clone 2
***
*
8 16 24
Time (days)
I
% HA founder-cell-derived GCBCs
0 20 40 60 80 100
Clone 1
Clone 2
Clone 3
8 16 24
Time (days)
Epitope setting: Single
J
Free FDC epitope 1 (normalized)
0.0 0.2 0.4 0.6 0.8 1.0
0 10 20 30
Time (Days)
K
Total # of GCBCs
0 2500 5000 7500 10000
Clone type
Clone 1
Clone 2
Clone 3
Total
0 10 20 30
Time (Days)
L
Wtd. Ab. output (nM)
1e-02 1e-01 1e+00 1e+01 1e+02
Specificity
Epitope 1
0 10 20 30
Time (Days)
M
# of invader-derived GCBCs
0 150 300 450 600
Clone type
Clone 1
Clone 2
Clone 3
0 10 20 30
Time (Days)
Epitope setting: Single (control)
N
Free FDC epitope 1 (normalized)
0.0 0.2 0.4 0.6 0.8 1.0
0 10 20 30
Time (Days)
O
Total # of GCBCs
0 2500 5000 7500 10000
0 10 20 30
Time (Days)
P
Wtd. Ab. output (nM)
1e-02 1e-01 1e+00 1e+01 1e+02
0 10 20 30
Time (Days)
Q
# of invader-derived GCBCs
0 150 300 450 600
0 10 20 30
Time (Days)

Figure S3: **For a multi-epitope antigen, AEM modulates *in silico* GC B cell selection.** (A) Simulation schematic: the frequencies of the three distinct clones that constituted the naive B cell repertoire were equal while their affinities were low ($10\,\mu\mathrm{M}$), intermediate ($3.33\,\mu\mathrm{M}$) or high ($0.1\,\mu\mathrm{M}$). The epitope specificities of these clones were distinct (multi-epitope scenario: C-I) or identical (single epitope scenario: J-M). The single epitope control scenario (N-Q) had equal affinities of naive B cell clones ($1\,\mu\mathrm{M}$). Simulation outputs for bolus immunisation: (B) GC founder cell fractions, (C, J and N) Normalized free FDC epitopes, (D, K and O) Total GC B cells (derived from founder and invader B cells), (E, L and P) Epitope-specific antibody output generated by GC-exiting plasma cells weighted by antibody affinity, (F, M and Q) Number of invader-derived GC B cells, (G) % of clone-2-derived GC B cells seeded by invader B cells, % of high affinity ($\leq 0.007\,\mu\mathrm{M}$) clone-2-derived GC B cells that are seeded by (H) invader B cells or (I) founder B cells. In panels G-I, each point represents individual GCs, boxes represent the middle $50\%$ of the data, the centre lines shows the median and the red lines or diamonds show the mean. Means (lines) and standard deviations (shaded areas) were calculated across $48$ simulations. Colored boxes in A represent classes of the frequencies and affinities of naive B cells and do not reflect actual values or scale. P-values were obtained from the two-sided non-parametric Wilcoxon Rank-Sum (Mann-Whitney U) test, which was performed using the wilcox.test function in R and adjusted for multiple testing using the Benjamini-Hochberg approach. Statistical significance is indicated by asterisks ($^{*}\mathrm{P} < 0.05$, $^{**}\mathrm{P} < 0.01$, $^{***}\mathrm{P} < 0.001$).

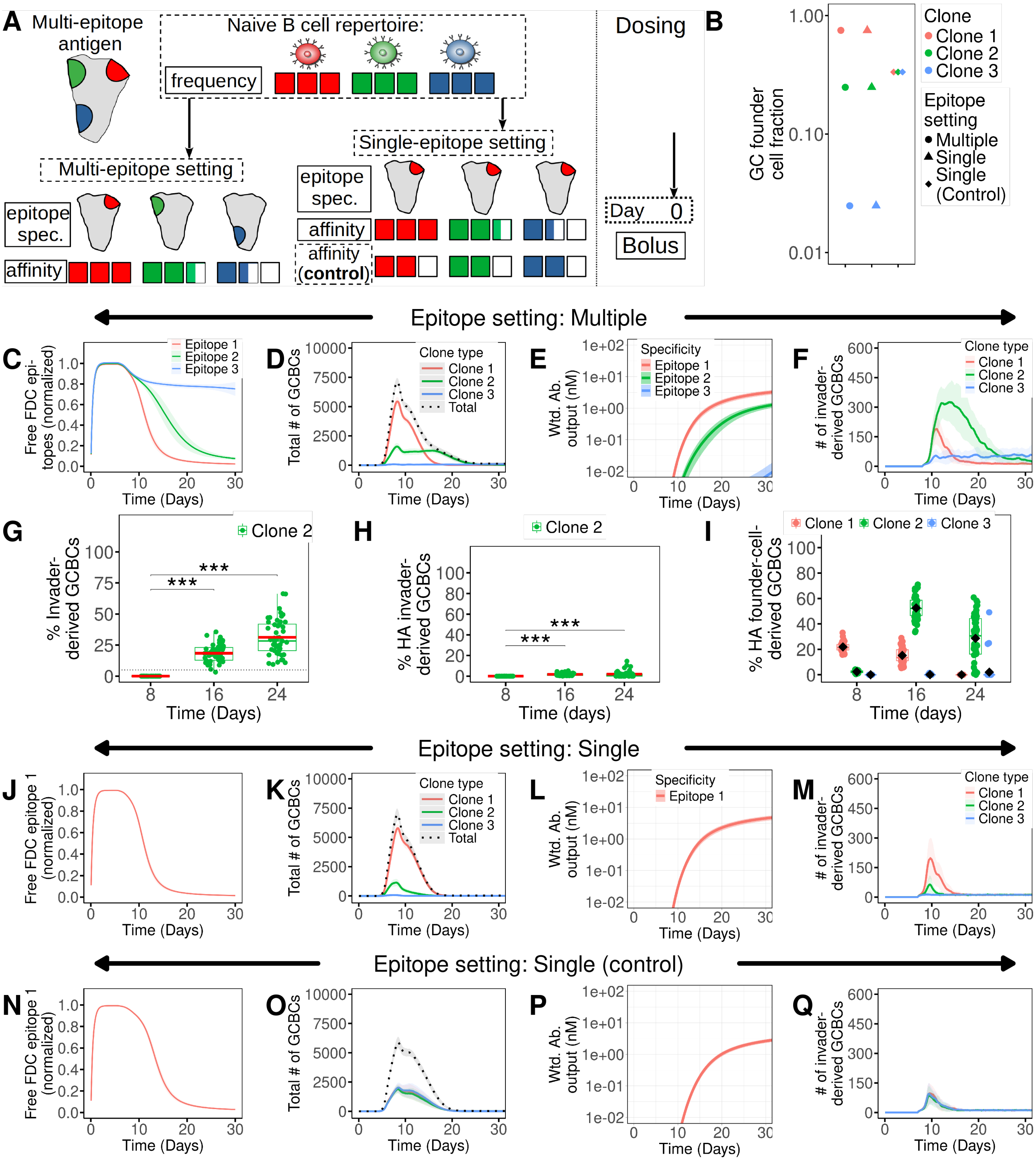

A
Multi-epitope antigen
Naive B cell repertoire:
frequency
Multi-epitope setting
epitope spec.
affinity
Single-epitope setting
epitope spec.
affinity
affinity (control)
Dosing
Day 0
Bolus
B
GC founder cell fraction
1.00
0.10
0.01
Clone
Clone 1
Clone 2
Clone 3
Epitope setting
Multiple
Single
Single (Control)
Epitope setting: Multiple
C
Free FDC epi-topes (normalized)
0.0 0.2 0.4 0.6 0.8 1.0
Epitope 1
Epitope 2
Epitope 3
0 10 20 30
Time (Days)
D
Total # of GCBCs
0 2500 5000 7500 10000
Clone type
Clone 1
Clone 2
Clone 3
Total
0 10 20 30
Time (Days)
E
Wtd. Ab. output (nM)
1e-02 1e-01 1e+00 1e+01 1e+02
Specificity
Epitope 1
Epitope 2
Epitope 3
0 10 20 30
Time (Days)
F
# of invader-derived GCBCs
0 150 300 450 600
Clone type
Clone 1
Clone 2
Clone 3
0 10 20 30
Time (Days)
G
% Invader-derived GCBCs
0 25 50 75 100
Clone 2
***
***
8 16 24
Time (Days)
H
% HA invader-derived GCBCs
0 20 40 60 80 100
Clone 2
***
***
8 16 24
Time (days)
I
% HA founder-cell-derived GCBCs
0 20 40 60 80 100
Clone 1
Clone 2
Clone 3
8 16 24
Time (days)
Epitope setting: Single
J
Free FDC epitope 1 (normalized)
0.0 0.2 0.4 0.6 0.8 1.0
0 10 20 30
Time (Days)
K
Total # of GCBCs
0 2500 5000 7500 10000
Clone type
Clone 1
Clone 2
Clone 3
Total
0 10 20 30
Time (Days)
L
Wtd. Ab. output (nM)
1e-02 1e-01 1e+00 1e+01 1e+02
Specificity
Epitope 1
0 10 20 30
Time (Days)
M
# of invader-derived GCBCs
0 150 300 450 600
Clone type
Clone 1
Clone 2
Clone 3
0 10 20 30
Time (Days)
Epitope setting: Single (control)
N
Free FDC epitope 1 (normalized)
0.0 0.2 0.4 0.6 0.8 1.0
0 10 20 30
Time (Days)
O
Total # of GCBCs
0 2500 5000 7500 10000
0 10 20 30
Time (Days)
P
Wtd. Ab. output (nM)
1e-02 1e-01 1e+00 1e+01 1e+02
0 10 20 30
Time (Days)
Q
# of invader-derived GCBCs
0 150 300 450 600
0 10 20 30
Time (Days)

Figure S4: **For a multi-epitope antigen, AEM modulates *in silico* GC B cell selection.** (A) Simulation schematic: the frequencies of the three distinct clones that constituted the naive B cell repertoire were equal while their affinities were low ($3.33\,\mu\mathrm{M}$), intermediate ($0.33\,\mu\mathrm{M}$) or high ($0.1\,\mu\mathrm{M}$). The epitope specificities of these clones were distinct (multi-epitope scenario: C-I) or identical (single epitope scenario: J-M). The single epitope control scenario (N-Q) had equal affinities of naive B cell clones ($1\,\mu\mathrm{M}$). Simulation outputs for bolus immunisation: (B) GC founder cell fractions, (C, J and N) Normalized free FDC epitopes, (D, K and O) Total GC B cells (derived from founder and invader B cells), (E, L and P) Epitope-specific antibody output generated by GC-exiting plasma cells weighted by antibody affinity, (F, M and Q) Number of invader-derived GC B cells, (G) % of clone-2-derived GC B cells seeded by invader B cells, % of high affinity ($\leq 0.007\,\mu\mathrm{M}$) clone-2-derived GC B cells that are seeded by (H) invader B cells or (I) founder B cells. In panels G-I, each point represents individual GCs, boxes represent the middle $50\%$ of the data, the centre lines shows the median and the red lines or diamonds show the mean. Means (lines) and standard deviations (shaded areas) were calculated across $48$ simulations. Colored boxes in A represent classes of the frequencies and affinities of naive B cells and do not reflect actual values or scale. P-values were obtained from the two-sided non-parametric Wilcoxon Rank-Sum (Mann-Whitney U) test, which was performed using the wilcox.test function in R and adjusted for multiple testing using the Benjamini-Hochberg approach. Statistical significance is indicated by asterisks ($^{*}$P$< 0.05$, $^{**}$P$< 0.01$, $^{***}$P$< 0.001$).

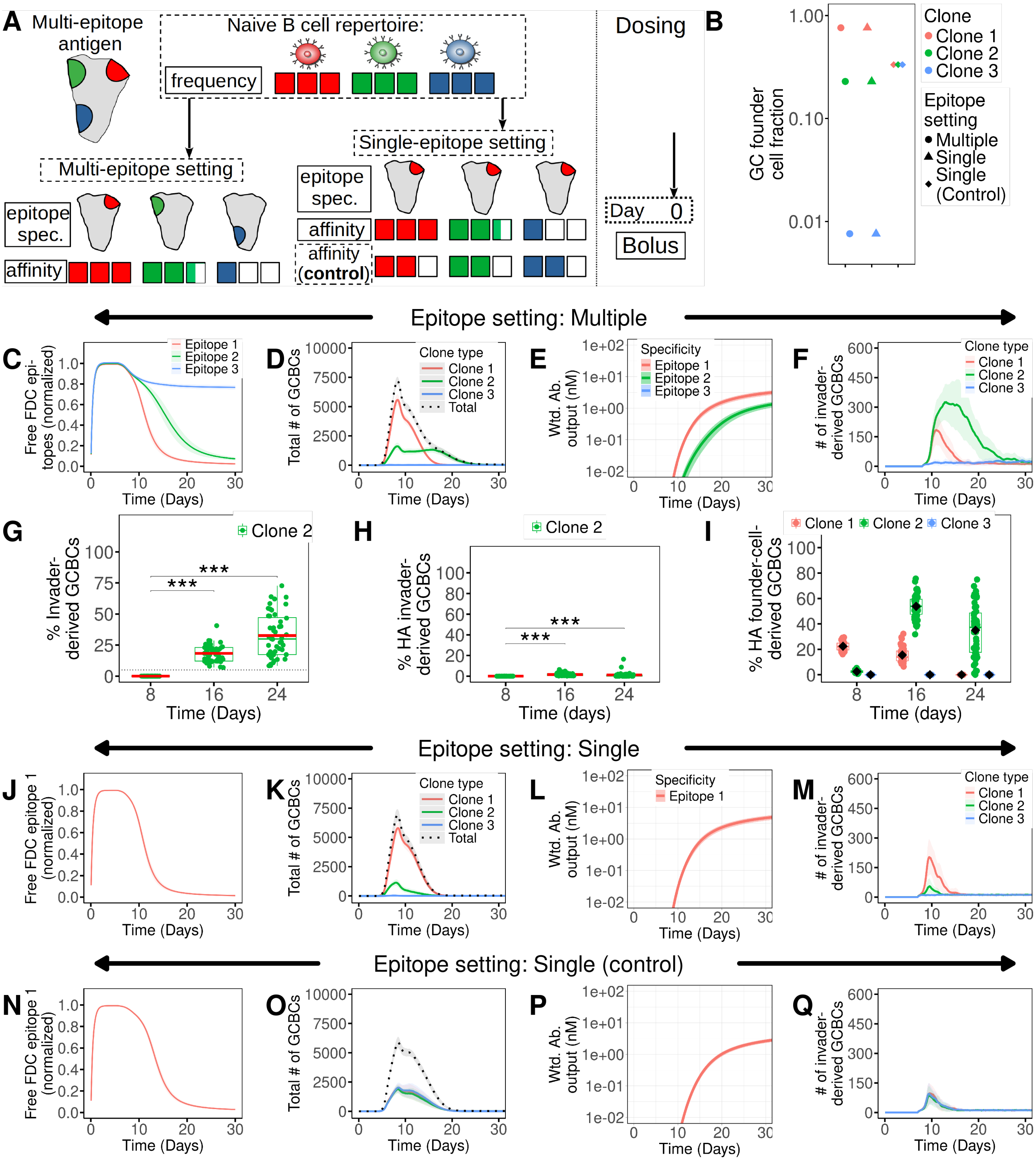

A
Multi-epitope antigen
Naive B cell repertoire:
frequency
Multi-epitope setting
Single-epitope setting
epitope spec.
affinity
epitope spec.
affinity
affinity (control)
Dosing
Day 0
Bolus
B
GC founder cell fraction
1.00
0.10
0.01
Clone
Clone 1
Clone 2
Clone 3
Epitope setting
Multiple
Single
Single (Control)
Epitope setting: Multiple
C
Free FDC epi-topes (normalized)
0.0 0.2 0.4 0.6 0.8 1.0
Epitope 1
Epitope 2
Epitope 3
0 10 20 30
Time (Days)
D
Total # of GCBCs
0 2500 5000 7500 10000
Clone type
Clone 1
Clone 2
Clone 3
Total
0 10 20 30
Time (Days)
E
Wtd. Ab. output (nM)
1e-02 1e-01 1e+00 1e+01 1e+02
Specificity
Epitope 1
Epitope 2
Epitope 3
0 10 20 30
Time (Days)
F
# of invader-derived GCBCs
0 150 300 450 600
Clone type
Clone 1
Clone 2
Clone 3
0 10 20 30
Time (Days)
G
% Invader-derived GCBCs
0 25 50 75 100
Clone 2
***
***
8 16 24
Time (Days)
H
% HA invader-derived GCBCs
0 20 40 60 80 100
Clone 2
***
***
8 16 24
Time (days)
I
% HA founder-cell-derived GCBCs
0 20 40 60 80 100
Clone 1
Clone 2
Clone 3
8 16 24
Time (days)
Epitope setting: Single
J
Free FDC epitope 1 (normalized)
0.0 0.2 0.4 0.6 0.8 1.0
0 10 20 30
Time (Days)
K
Total # of GCBCs
0 2500 5000 7500 10000
Clone type
Clone 1
Clone 2
Clone 3
Total
0 10 20 30
Time (Days)
L
Wtd. Ab. output (nM)
1e-02 1e-01 1e+00 1e+01 1e+02
Specificity
Epitope 1
0 10 20 30
Time (Days)
M
# of invader-derived GCBCs
0 150 300 450 600
Clone type
Clone 1
Clone 2
Clone 3
0 10 20 30
Time (Days)
Epitope setting: Single (control)
N
Free FDC epitope 1 (normalized)
0.0 0.2 0.4 0.6 0.8 1.0
0 10 20 30
Time (Days)
O
Total # of GCBCs
0 2500 5000 7500 10000
0 10 20 30
Time (Days)
P
Wtd. Ab. output (nM)
1e-02 1e-01 1e+00 1e+01 1e+02
0 10 20 30
Time (Days)
Q
# of invader-derived GCBCs
0 150 300 450 600
0 10 20 30
Time (Days)

Figure S5: **For a multi-epitope antigen, AEM modulates *in silico* GC B cell selection.** (A) Simulation schematic: the frequencies of the three distinct clones that constituted the naive B cell repertoire were equal while their affinities were low ($10\,\mu\mathrm{M}$), intermediate ($0.33\,\mu\mathrm{M}$) or high ($0.1\,\mu\mathrm{M}$). The epitope specificities of these clones were distinct (multi-epitope scenario: C-I) or identical (single epitope scenario: J-M). The single epitope control scenario (N-Q) had equal affinities of naive B cell clones ($1\,\mu\mathrm{M}$). Simulation outputs for bolus immunisation: (B) GC founder cell fractions, (C, J and N) Normalized free FDC epitopes, (D, K and O) Total GC B cells (derived from founder and invader B cells), (E, L and P) Epitope-specific antibody output generated by GC-exiting plasma cells weighted by antibody affinity, (F, M and Q) Number of invader-derived GC B cells, (G) % of clone-2-derived GC B cells seeded by invader B cells, % of high affinity ($\leq 0.007\,\mu\mathrm{M}$) clone-2-derived GC B cells that are seeded by (H) invader B cells or (I) founder B cells. In panels G-I, each point represents individual GCs, boxes represent the middle $50\%$ of the data, the centre lines shows the median and the red lines or diamonds show the mean. Means (lines) and standard deviations (shaded areas) were calculated across $48$ simulations. Colored boxes in A represent classes of the frequencies and affinities of naive B cells and do not reflect actual values or scale. P-values were obtained from the two-sided non-parametric Wilcoxon Rank-Sum (Mann-Whitney U) test, which was performed using the wilcox.test function in R and adjusted for multiple testing using the Benjamini-Hochberg approach. Statistical significance is indicated by asterisks ($^{*}\mathrm{P} < 0.05$, $^{**}\mathrm{P} < 0.01$, $^{***}\mathrm{P} < 0.001$).

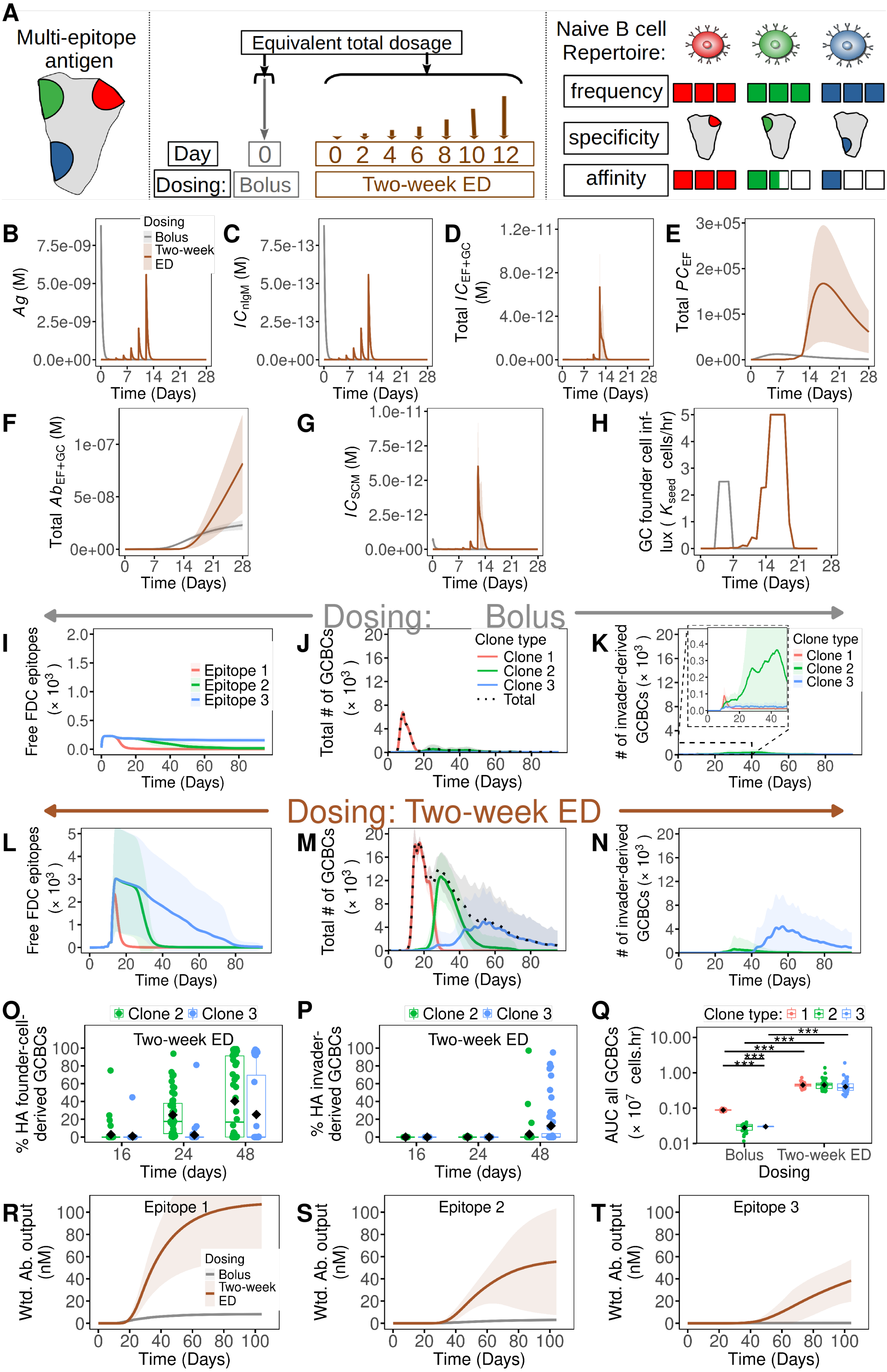

A
Multi-epitope antigen
Equivalent total dosage
Day
0
0 2 4 6 8 10 12
Dosing:
Bolus
Two-week ED
Naive B cell Repertoire:
frequency
specificity
affinity
B
$Ag$ (M)
7.5e-09
5.0e-09
2.5e-09
0.0e+00
Dosing
Bolus
Two-week ED
0 7 14 21 28
Time (Days)
C
$IC_{nIgM}$ (M)
7.5e-13
5.0e-13
2.5e-13
0.0e+00
0 7 14 21 28
Time (Days)
D
Total $IC_{EF+GC}$ (M)
1.2e-11
8.0e-12
4.0e-12
0.0e+00
0 7 14 21 28
Time (Days)
E
Total $PC_{EF}$
3e+05
2e+05
1e+05
0e+00
0 7 14 21 28
Time (Days)
F
Total $Ab_{EF+GC}$ (M)
1e-07
5e-08
0e+00
0 7 14 21 28
Time (Days)
G
$IC_{SCM}$ (M)
1.0e-11
7.5e-12
5.0e-12
2.5e-12
0.0e+00
0 7 14 21 28
Time (Days)
H
GC founder cell inf-lux ( $K_{seed}$ cells/hr)
5
4
3
2
1
0
0 7 14 21 28
Time (Days)
Dosing: Bolus
I
Free FDC epitopes ($\times 10^3$ )
2.0
1.5
1.0
0.5
0.0
Epitope 1
Epitope 2
Epitope 3
0 20 40 60 80
Time (Days)
J
Total # of GCBCs ($\times 10^3$ )
20
16
12
8
4
0
Clone type
Clone 1
Clone 2
Clone 3
Total
0 20 40 60 80
Time (Days)
K
# of invader-derived GCBCs ($\times 10^3$ )
20
16
12
8
4
0
0.4
0.3
0.2
0.1
0.0
0 20 40
Clone type
Clone 1
Clone 2
Clone 3
0 20 40 60 80
Time (Days)
Dosing: Two-week ED
L
Free FDC epitopes ($\times 10^3$ )
5
4
3
2
1
0
0 20 40 60 80
Time (Days)
M
Total # of GCBCs ($\times 10^3$ )
20
16
12
8
4
0
0 20 40 60 80
Time (Days)
N
# of invader-derived GCBCs ($\times 10^3$ )
20
16
12
8
4
0
0 20 40 60 80
Time (Days)
O
% HA founder-cell-derived GCBCs
Clone 2
Clone 3
Two-week ED
100
80
60
40
20
0
16 24 48
Time (days)
P
% HA invader-derived GCBCs
Clone 2
Clone 3
Two-week ED
100
80
60
40
20
0
16 24 48
Time (days)
Q
AUC all GCBCs ($\times 10^7$ cells.hr)
Clone type: 1 2 3
10.00
1.00
0.10
0.01
***
***
***
***
***
Bolus
Two-week ED
Dosing
R
Wtd. Ab. output (nM)
Epitope 1
100
80
60
40
20
0
Dosing
Bolus
Two-week ED
0 20 40 60 80 100
Time (Days)
S
Wtd. Ab. output (nM)
Epitope 2
100
80
60
40
20
0
0 20 40 60 80 100
Time (Days)
T
Wtd. Ab. output (nM)
Epitope 3
100
80
60
40
20
0
0 20 40 60 80 100
Time (Days)

Figure S6: ***In silico* two-week escalating dose (ED) immunisation increases antigen trafficking to FDCs and GC B cell responses targeting subdominant epitopes.** (A) Simulation schematic: the three distinct clones constituting the naive B cell repertoire had equal frequencies with distinct epitope specificities and affinities as low ($10\,\mu\mathrm{M}$), intermediate ($3.33\,\mu\mathrm{M}$) or high ($0.1\,\mu\mathrm{M}$). Simulation outputs for bolus and two-week ED immunisation: (B) Free antigen in circulation, (C) ICs formed with nIgMs ($IC_{\mathrm{nIgM}}$), (D) Total ICs formed with antibodies generated by extrafollicular and GC-derived plasma cells ($IC_{\mathrm{EF+GC}}$), (E) Number of B cells in the extrafollicular plasma cell state ($PC_{\mathrm{EF}}$), (F) Antibodies generated by extrafollicular and GC-derived plasma cells ($Ab_{\mathrm{EF+GC}}$), (G) ICs presented by SCS-M$\Phi$ ($IC_{\mathrm{SCM}}$), (H) Influx rate of GC founder B cells ($K_{\mathrm{seed}}$), (I and L) Normalized free FDC epitopes, (J and M) Total GC B cells (derived from founder and invader B cells), (K and N) Number of invader-derived GC B cells, % of high affinity ($\leq 0.007\,\mu\mathrm{M}$) GC B cells derived from clones $2$ and $3$ that are seeded by (O) founder or (P) invader B cells, (Q) AUC of all GC B cells over time and (R-T) Epitope-specific antibody output generated by GC-exiting plasma cells weighted by associated affinities. In panels O-P, each point represents individual GCs, boxes represent the middle $50\%$ of the data, with the centre lines and diamonds as the median and the mean, respectively. Means (lines) and standard deviations (shaded areas) were calculated across $48$ simulations. Colored boxes in A represent classes of the frequencies and affinities of naive B cells and do not reflect actual values or scale. P-values were obtained from the two-sided non-parametric Wilcoxon Rank-Sum (Mann-Whitney U) test, which was performed using the wilcox.test function in R and adjusted for multiple testing using the Benjamini-Hochberg approach. Statistical significance is indicated by asterisks ($^{*}$P$< 0.05$, $^{**}$P$< 0.01$, $^{***}$P$< 0.001$).

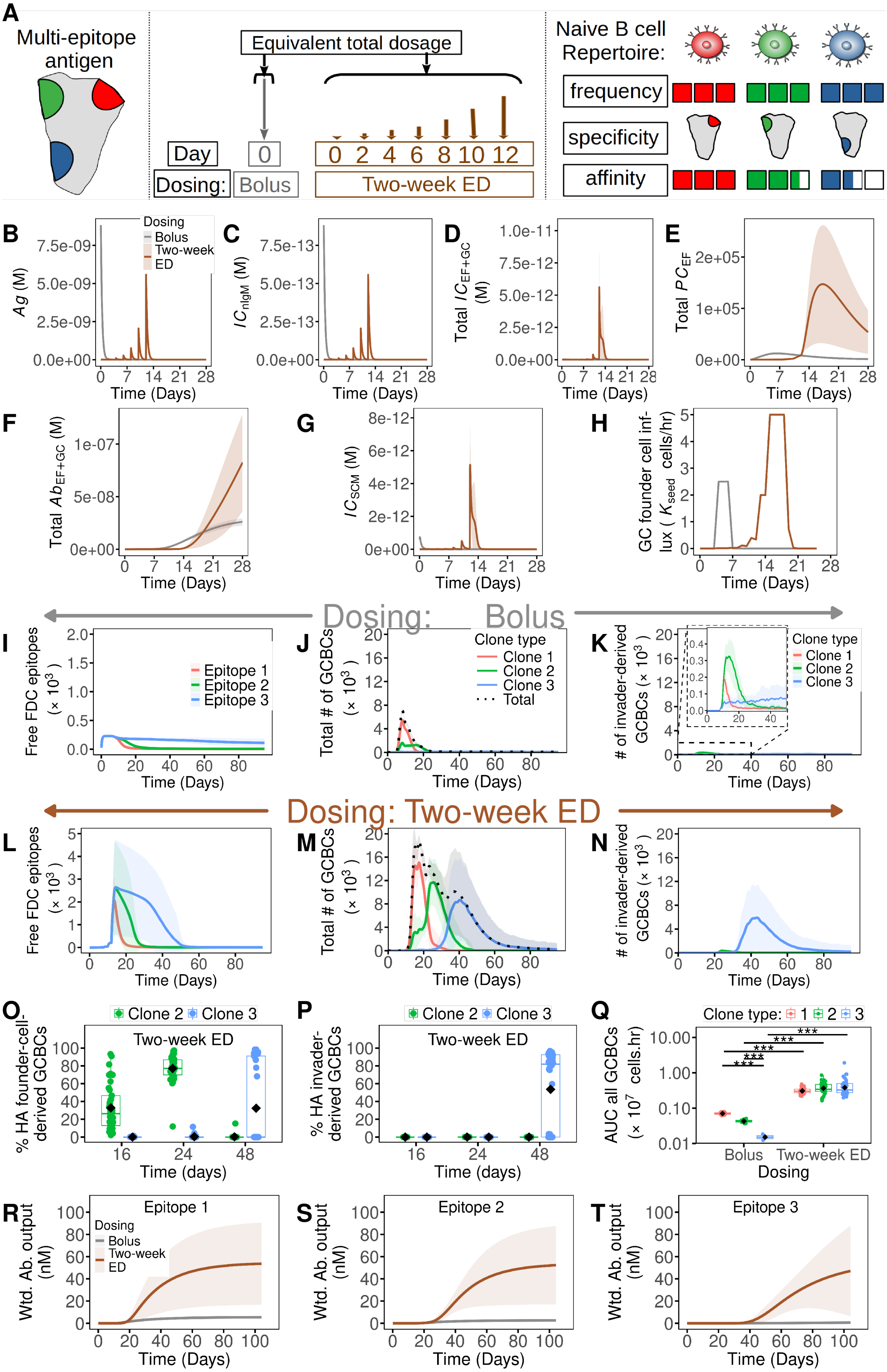

A
Multi-epitope antigen
Equivalent total dosage
Day
0
0 2 4 6 8 10 12
Dosing:
Bolus
Two-week ED
Naive B cell Repertoire:
frequency
specificity
affinity
B
$Ag$ (M)
7.5e-09
5.0e-09
2.5e-09
0.0e+00
Dosing
Bolus
Two-week ED
0 7 14 21 28
Time (Days)
C
$IC_{nIgM}$ (M)
7.5e-13
5.0e-13
2.5e-13
0.0e+00
0 7 14 21 28
Time (Days)
D
Total $IC_{EF+GC}$ (M)
1.0e-11
7.5e-12
5.0e-12
2.5e-12
0.0e+00
0 7 14 21 28
Time (Days)
E
Total $PC_{EF}$
2e+05
1e+05
0e+00
0 7 14 21 28
Time (Days)
F
Total $Ab_{EF+GC}$ (M)
1e-07
5e-08
0e+00
0 7 14 21 28
Time (Days)
G
$IC_{SCM}$ (M)
8e-12
6e-12
4e-12
2e-12
0e+00
0 7 14 21 28
Time (Days)
H
GC founder cell influx ($K_{seed}$ cells/hr)
5
4
3
2
1
0
0 7 14 21 28
Time (Days)
Dosing: Bolus
I
Free FDC epitopes ($\times 10^3$)
2.0
1.5
1.0
0.5
0.0
Epitope 1
Epitope 2
Epitope 3
0 20 40 60 80
Time (Days)
J
Total # of GCBCs ($\times 10^3$)
20
16
12
8
4
0
Clone type
Clone 1
Clone 2
Clone 3
Total
0 20 40 60 80
Time (Days)
K
# of invader-derived GCBCs ($\times 10^3$)
20
16
12
8
4
0
0.4
0.3
0.2
0.1
0.0
0 20 40
Clone type
Clone 1
Clone 2
Clone 3
0 20 40 60 80
Time (Days)
Dosing: Two-week ED
L
Free FDC epitopes ($\times 10^3$)
5
4
3
2
1
0
0 20 40 60 80
Time (Days)
M
Total # of GCBCs ($\times 10^3$)
20
16
12
8
4
0
0 20 40 60 80
Time (Days)
N
# of invader-derived GCBCs ($\times 10^3$)
20
16
12
8
4
0
0 20 40 60 80
Time (Days)
O
Clone 2
Clone 3
Two-week ED
% HA founder-cell-derived GCBCs
100
80
60
40
20
0
16 24 48
Time (days)
P
Clone 2
Clone 3
Two-week ED
% HA invader-derived GCBCs
100
80
60
40
20
0
16 24 48
Time (days)
Q
Clone type: 1 2 3
AUC all GCBCs ($\times 10^7$ cells.hr)
10.00
1.00
0.10
0.01
***
***
***
***
***
Bolus
Two-week ED
Dosing
R
Epitope 1
Wtd. Ab. output (nM)
100
80
60
40
20
0
Dosing
Bolus
Two-week ED
0 20 40 60 80 100
Time (Days)
S
Epitope 2
Wtd. Ab. output (nM)
100
80
60
40
20
0
0 20 40 60 80 100
Time (Days)
T
Epitope 3
Wtd. Ab. output (nM)
100
80
60
40
20
0
0 20 40 60 80 100
Time (Days)

Figure S7: ***In silico* two-week escalating dose (ED) immunisation increases antigen trafficking to FDCs and GC B cell responses targeting subdominant epitopes.** (A) Simulation schematic: the three distinct clones constituting the naive B cell repertoire had equal frequencies with distinct epitope specificities and affinities as low ($3.33\,\mu\mathrm{M}$), intermediate ($0.33\,\mu\mathrm{M}$) or high ($0.1\,\mu\mathrm{M}$). Simulation outputs for bolus and two-week ED immunisation: (B) Free antigen in circulation, (C) ICs formed with nIgMs ($IC_{\mathrm{nIgM}}$), (D) Total ICs formed with antibodies generated by extrafollicular and GC-derived plasma cells ($IC_{\mathrm{EF+GC}}$), (E) Number of B cells in the extrafollicular plasma cell state ($PC_{\mathrm{EF}}$), (F) Antibodies generated by extrafollicular and GC-derived plasma cells ($Ab_{\mathrm{EF+GC}}$), (G) ICs presented by SCS-M$\Phi$ ($IC_{\mathrm{SCM}}$), (H) Influx rate of GC founder B cells ($K_{\mathrm{seed}}$), (I and L) Normalized free FDC epitopes, (J and M) Total GC B cells (derived from founder and invader B cells), (K and N) Number of invader-derived GC B cells, % of high affinity ($\leq 0.007\,\mu\mathrm{M}$) GC B cells derived from clones $2$ and $3$ that are seeded by (O) founder or (P) invader B cells, (Q) AUC of all GC B cells over time and (R-T) Epitope-specific antibody output generated by GC-exiting plasma cells weighted by associated affinities. In panels O-P, each point represents individual GCs, boxes represent the middle $50\%$ of the data, with the centre lines and diamonds as the median and the mean, respectively. Means (lines) and standard deviations (shaded areas) were calculated across $48$ simulations. Colored boxes in A represent classes of the frequencies and affinities of naive B cells and do not reflect actual values or scale. P-values were obtained from the two-sided non-parametric Wilcoxon Rank-Sum (Mann-Whitney U) test, which was performed using the wilcox.test function in R and adjusted for multiple testing using the Benjamini-Hochberg approach. Statistical significance is indicated by asterisks ($^{*}\mathrm{P} < 0.05$, $^{**}\mathrm{P} < 0.01$, $^{***}\mathrm{P} < 0.001$).

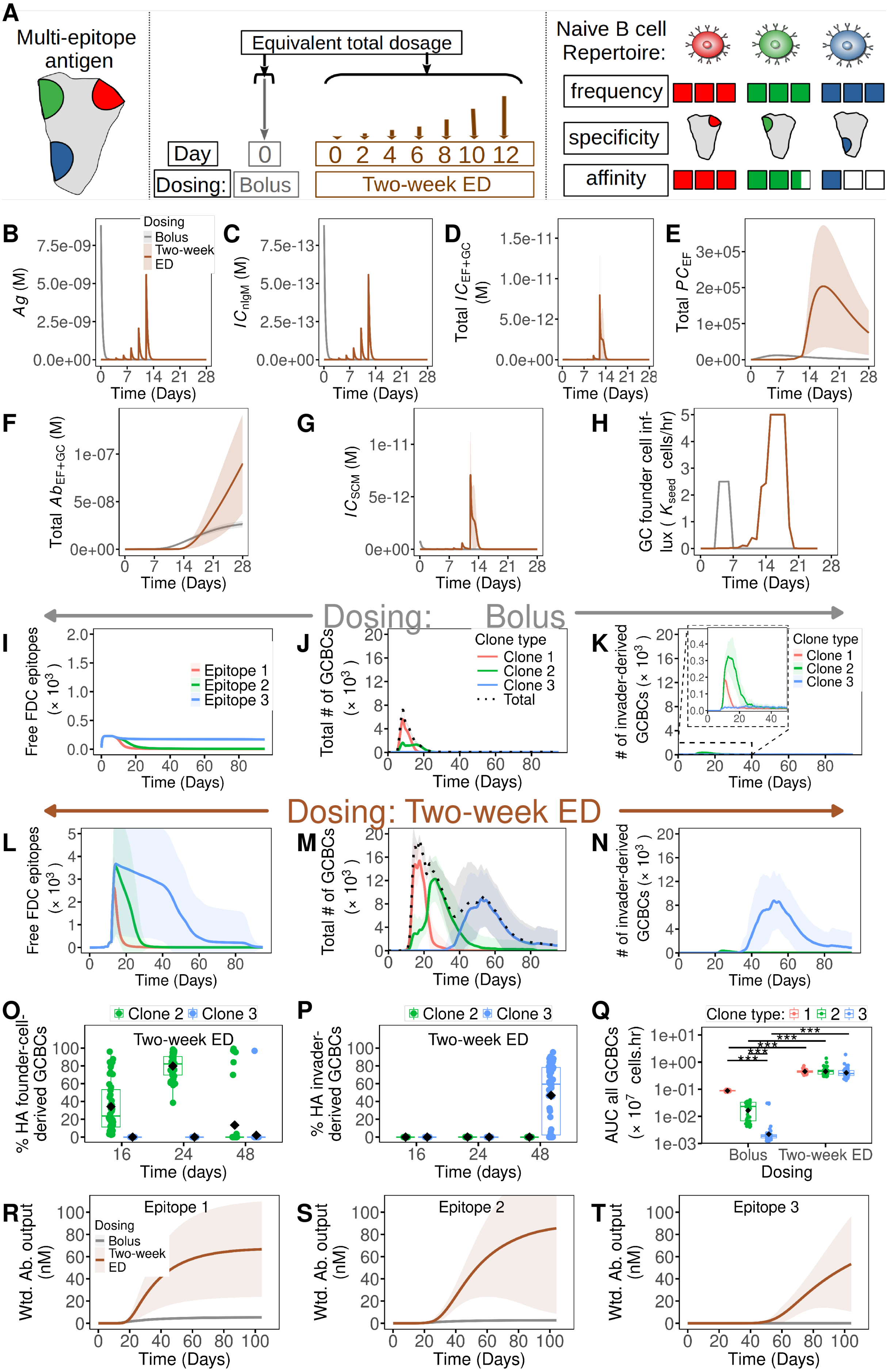

A
Multi-epitope antigen
Equivalent total dosage
Day
0
0 2 4 6 8 10 12
Dosing:
Bolus
Two-week ED
Naive B cell Repertoire:
frequency
specificity
affinity
B
$Ag$ (M)
7.5e-09
5.0e-09
2.5e-09
0.0e+00
Dosing
Bolus
Two-week ED
0 7 14 21 28
Time (Days)
C
$IC_{nIgM}$ (M)
7.5e-13
5.0e-13
2.5e-13
0.0e+00
0 7 14 21 28
Time (Days)
D
Total $IC_{EF+GC}$ (M)
1.5e-11
1.0e-11
5.0e-12
0.0e+00
0 7 14 21 28
Time (Days)
E
Total $PC_{EF}$
3e+05
2e+05
1e+05
0e+00
0 7 14 21 28
Time (Days)
F
Total $Ab_{EF+GC}$ (M)
1e-07
5e-08
0e+00
0 7 14 21 28
Time (Days)
G
$IC_{SCM}$ (M)
1e-11
5e-12
0e+00
0 7 14 21 28
Time (Days)
H
GC founder cell influx ($K_{seed}$ cells/hr)
5
4
3
2
1
0
0 7 14 21 28
Time (Days)
Dosing: Bolus
I
Free FDC epitopes ($\times 10^3$)
2.0
1.5
1.0
0.5
0.0
Epitope 1
Epitope 2
Epitope 3
0 20 40 60 80
Time (Days)
J
Total # of GCBCs ($\times 10^3$)
20
16
12
8
4
0
Clone type
Clone 1
Clone 2
Clone 3
Total
0 20 40 60 80
Time (Days)
K
# of invader-derived GCBCs ($\times 10^3$)
20
16
12
8
4
0
0.4
0.3
0.2
0.1
0.0
0 20 40
Clone type
Clone 1
Clone 2
Clone 3
0 20 40 60 80
Time (Days)
Dosing: Two-week ED
L
Free FDC epitopes ($\times 10^3$)
5
4
3
2
1
0
0 20 40 60 80
Time (Days)
M
Total # of GCBCs ($\times 10^3$)
20
16
12
8
4
0
0 20 40 60 80
Time (Days)
N
# of invader-derived GCBCs ($\times 10^3$)
20
16
12
8
4
0
0 20 40 60 80
Time (Days)
O
Clone 2 Clone 3
Two-week ED
% HA founder-cell-derived GCBCs
100
80
60
40
20
0
16 24 48
Time (days)
P
Clone 2 Clone 3
Two-week ED
% HA invader-derived GCBCs
100
80
60
40
20
0
16 24 48
Time (days)
Q
Clone type: 1 2 3
AUC all GCBCs ($\times 10^7$ cells.hr)
1e+01
1e+00
1e-01
1e-02
1e-03
***
***
***
***
***
Bolus Two-week ED
Dosing
R
Epitope 1
Wtd. Ab. output (nM)
100
80
60
40
20
0
Dosing
Bolus
Two-week ED
0 20 40 60 80 100
Time (Days)
S
Epitope 2
Wtd. Ab. output (nM)
100
80
60
40
20
0
0 20 40 60 80 100
Time (Days)
T
Epitope 3
Wtd. Ab. output (nM)
100
80
60
40
20
0
0 20 40 60 80 100
Time (Days)

Figure S8: ***In silico* two-week escalating dose (ED) immunisation increases antigen trafficking to FDCs and GC B cell responses targeting subdominant epitopes.** (A) Simulation schematic: the three distinct clones constituting the naive B cell repertoire had equal frequencies with distinct epitope specificities and affinities as low ($10\,\mu\mathrm{M}$), intermediate ($0.33\,\mu\mathrm{M}$) or high ($0.1\,\mu\mathrm{M}$). Simulation outputs for bolus and two-week ED immunisation: (B) Free antigen in circulation, (C) ICs formed with nIgMs ($IC_{\mathrm{nIgM}}$), (D) Total ICs formed with antibodies generated by extrafollicular and GC-derived plasma cells ($IC_{\mathrm{EF+GC}}$), (E) Number of B cells in the extrafollicular plasma cell state ($PC_{\mathrm{EF}}$), (F) Antibodies generated by extrafollicular and GC-derived plasma cells ($Ab_{\mathrm{EF+GC}}$), (G) ICs presented by SCS-M$\Phi$ ($IC_{\mathrm{SCM}}$), (H) Influx rate of GC founder B cells ($K_{\mathrm{seed}}$), (I and L) Normalized free FDC epitopes, (J and M) Total GC B cells (derived from founder and invader B cells), (K and N) Number of invader-derived GC B cells, % of high affinity ($\leq 0.007\,\mu\mathrm{M}$) GC B cells derived from clones $2$ and $3$ that are seeded by (O) founder or (P) invader B cells, (Q) AUC of all GC B cells over time and (R-T) Epitope-specific antibody output generated by GC-exiting plasma cells weighted by associated affinities. In panels O-P, each point represents individual GCs, boxes represent the middle $50\%$ of the data, with the centre lines and diamonds as the median and the mean, respectively. Means (lines) and standard deviations (shaded areas) were calculated across $48$ simulations. Colored boxes in A represent classes of the frequencies and affinities of naive B cells and do not reflect actual values or scale. P-values were obtained from the two-sided non-parametric Wilcoxon Rank-Sum (Mann-Whitney U) test, which was performed using the wilcox.test function in R and adjusted for multiple testing using the Benjamini-Hochberg approach. Statistical significance is indicated by asterisks ($^{*}$P$< 0.05$, $^{**}$P$< 0.01$, $^{***}$P$< 0.001$).

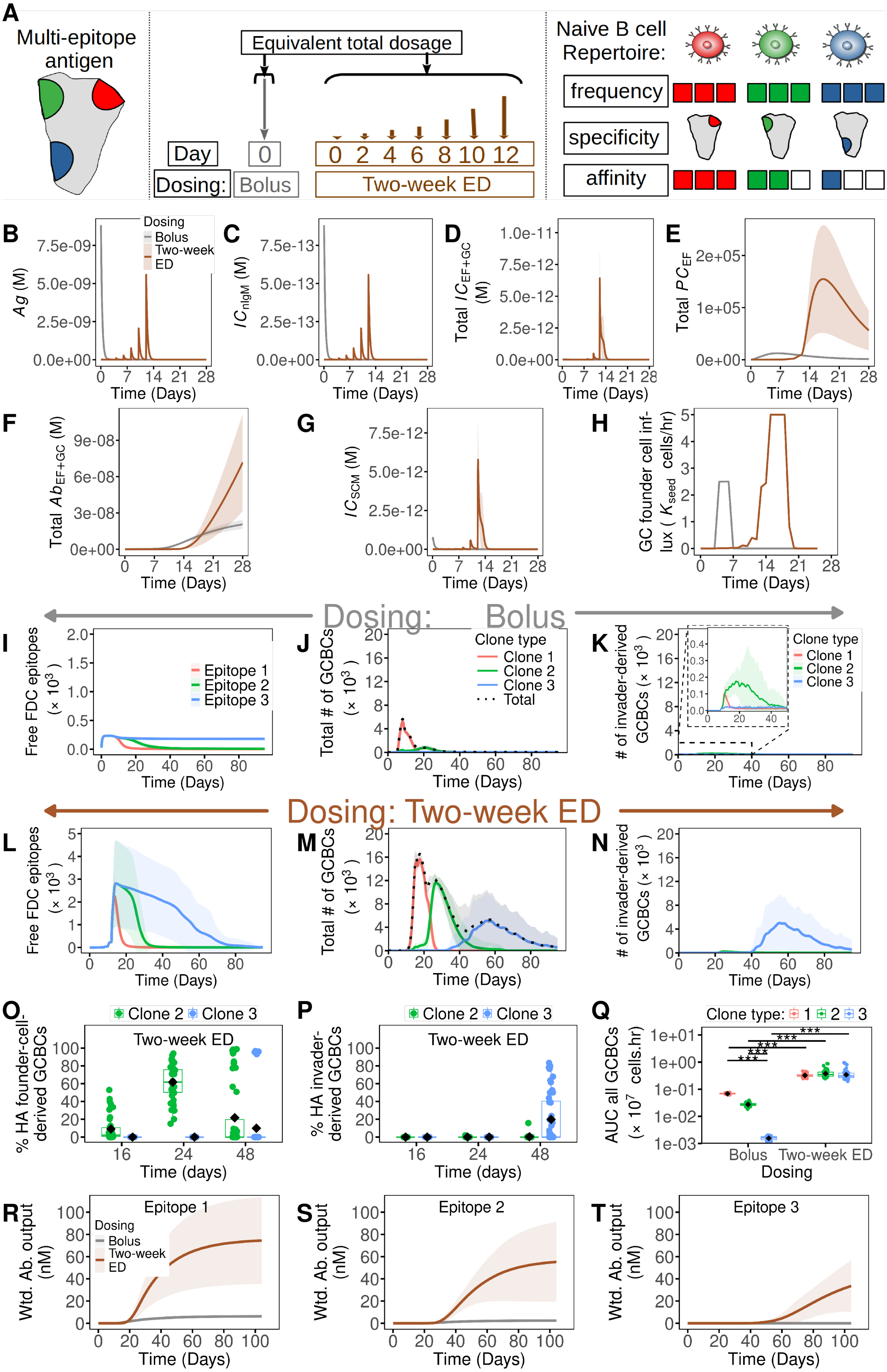


A
Multi-epitope antigen
Equivalent total dosage
Day
0
0 2 4 6 8 10 12
Dosing:
Bolus
Two-week ED
Naive B cell Repertoire:
frequency
specificity
affinity
B
$Ag$ (M)
7.5e-09
5.0e-09
2.5e-09
0.0e+00
0 7 14 21 28
Time (Days)
Dosing
Bolus
Two-week ED
C
$IC_{nIgM}$ (M)
7.5e-13
5.0e-13
2.5e-13
0.0e+00
0 7 14 21 28
Time (Days)
D
Total $IC_{EF+GC}$ (M)
1.0e-11
7.5e-12
5.0e-12
2.5e-12
0.0e+00
0 7 14 21 28
Time (Days)
E
Total $PC_{EF}$
2e+05
1e+05
0e+00
0 7 14 21 28
Time (Days)
F
Total $Ab_{EF+GC}$ (M)
9e-08
6e-08
3e-08
0e+00
0 7 14 21 28
Time (Days)
G
$IC_{SCM}$ (M)
7.5e-12
5.0e-12
2.5e-12
0.0e+00
0 7 14 21 28
Time (Days)
H
GC founder cell influx ($K_{seed}$ cells/hr)
5
4
3
2
1
0
0 7 14 21 28
Time (Days)
Dosing: Bolus
I
Free FDC epitopes ($\times 10^3$)
2.0
1.5
1.0
0.5
0.0
0 20 40 60 80
Time (Days)
Epitope 1
Epitope 2
Epitope 3
J
Total # of GCBCs ($\times 10^3$)
20
16
12
8
4
0
0 20 40 60 80
Time (Days)
Clone type
Clone 1
Clone 2
Clone 3
Total
K
# of invader-derived GCBCs ($\times 10^3$)
20
16
12
8
4
0
0 20 40 60 80
Time (Days)
0.4
0.3
0.2
0.1
0.0
0 20 40
Clone type
Clone 1
Clone 2
Clone 3
Dosing: Two-week ED
L
Free FDC epitopes ($\times 10^3$)
5
4
3
2
1
0
0 20 40 60 80
Time (Days)
M
Total # of GCBCs ($\times 10^3$)
20
16
12
8
4
0
0 20 40 60 80
Time (Days)
N
# of invader-derived GCBCs ($\times 10^3$)
20
16
12
8
4
0
0 20 40 60 80
Time (Days)
O
Clone 2 Clone 3
Two-week ED
% HA founder-cell-derived GCBCs
100
80
60
40
20
0
16 24 48
Time (days)
P
Clone 2 Clone 3
Two-week ED
% HA invader-derived GCBCs
100
80
60
40
20
0
16 24 48
Time (days)
Q
Clone type: 1 2 3
AUC all GCBCs ($\times 10^7$ cells.hr)
1e+01
1e+00
1e-01
1e-02
1e-03
***
***
***
***
***
Bolus Two-week ED
Dosing
R
Epitope 1
Wtd. Ab. output (nM)
100
80
60
40
20
0
0 20 40 60 80 100
Time (Days)
Dosing
Bolus
Two-week ED
S
Epitope 2
Wtd. Ab. output (nM)
100
80
60
40
20
0
0 20 40 60 80 100
Time (Days)
T
Epitope 3
Wtd. Ab. output (nM)
100
80
60
40
20
0
0 20 40 60 80 100
Time (Days)

Figure S9: **Simulations in Fig.5 performed with $-15\%$ Tfh cells per GC.** (A) Simulation schematic: the three distinct clones constituting the naive B cell repertoire had equal frequencies with distinct epitope specificities and affinities as low ($10\,\mu\mathrm{M}$), intermediate ($0.33\,\mu\mathrm{M}$) or high ($0.1\,\mu\mathrm{M}$). Simulation outputs for bolus and two-week ED immunisation: (B) Free antigen in circulation, (C) ICs formed with nIgMs ($IC_{\mathrm{nIgM}}$), (D) Total ICs formed with antibodies generated by extrafollicular and GC-derived plasma cells ($IC_{\mathrm{EF+GC}}$), (E) Number of B cells in the extrafollicular plasma cell state ($PC_{\mathrm{EF}}$), (F) Antibodies generated by extrafollicular and GC-derived plasma cells ($Ab_{\mathrm{EF+GC}}$), (G) ICs presented by SCS-M$\Phi$ ($IC_{\mathrm{SCM}}$), (H) Influx rate of GC founder B cells ($K_{\mathrm{seed}}$), (I and L) Normalized free FDC epitopes, (J and M) Total GC B cells (derived from founder and invader B cells), (K and N) Number of invader-derived GC B cells, % of high affinity ($\leq 0.007\,\mu\mathrm{M}$) GC B cells derived from clones $2$ and $3$ that are seeded by (O) founder or (P) invader B cells, (Q) AUC of all GC B cells over time and (R-T) Epitope-specific antibody output generated by GC-exiting plasma cells weighted by associated affinities. In panels O-P, each point represents individual GCs, boxes represent the middle $50\%$ of the data, with the centre lines and diamonds as the median and the mean, respectively. Means (lines) and standard deviations (shaded areas) were calculated across $48$ simulations. Colored boxes in A represent classes of the frequencies and affinities of naive B cells and do not reflect actual values or scale. P-values were obtained from the two-sided non-parametric Wilcoxon Rank-Sum (Mann-Whitney U) test, which was performed using the wilcox.test function in R and adjusted for multiple testing using the Benjamini-Hochberg approach. Statistical significance is indicated by asterisks ($^{*}$P$< 0.05$, $^{**}$P$< 0.01$, $^{***}$P$< 0.001$).

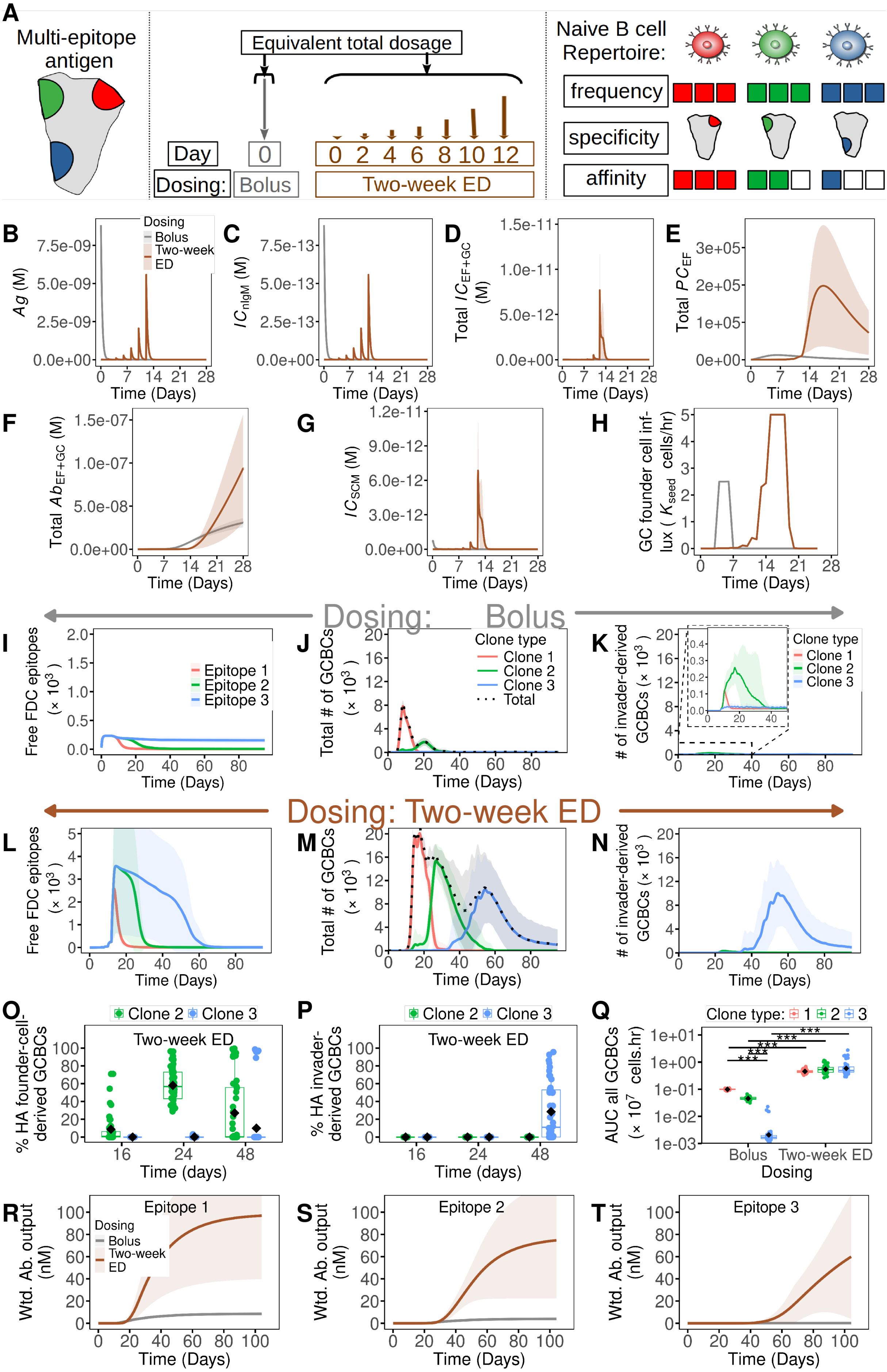

A
Multi-epitope antigen
Equivalent total dosage
Day
0
0 2 4 6 8 10 12
Dosing:
Bolus
Two-week ED
Naive B cell Repertoire:
frequency
specificity
affinity
B
$Ag$ (M)
7.5e-09
5.0e-09
2.5e-09
0.0e+00
Dosing
Bolus
Two-week ED
0 7 14 21 28
Time (Days)
C
$IC_{nIgM}$ (M)
7.5e-13
5.0e-13
2.5e-13
0.0e+00
0 7 14 21 28
Time (Days)
D
Total $IC_{EF+GC}$ (M)
1.5e-11
1.0e-11
5.0e-12
0.0e+00
0 7 14 21 28
Time (Days)
E
Total $PC_{EF}$
3e+05
2e+05
1e+05
0e+00
0 7 14 21 28
Time (Days)
F
Total $Ab_{EF+GC}$ (M)
1.5e-07
1.0e-07
5.0e-08
0.0e+00
0 7 14 21 28
Time (Days)
G
$IC_{SCM}$ (M)
1.2e-11
9.0e-12
6.0e-12
3.0e-12
0.0e+00
0 7 14 21 28
Time (Days)
H
GC founder cell influx ( $K_{seed}$ cells/hr)
5 4 3 2 1 0
0 7 14 21 28
Time (Days)
Dosing: Bolus
I
Free FDC epitopes ($\times 10^3$ )
2.0 1.5 1.0 0.5 0.0
Epitope 1
Epitope 2
Epitope 3
0 20 40 60 80
Time (Days)
J
Total # of GCBCs ($\times 10^3$ )
20 16 12 8 4 0
Clone type
Clone 1
Clone 2
Clone 3
Total
0 20 40 60 80
Time (Days)
K
# of invader-derived GCBCs ($\times 10^3$ )
20 16 12 8 4 0
0.4 0.3 0.2 0.1 0.0
0 20 40
Clone type
Clone 1
Clone 2
Clone 3
0 20 40 60 80
Time (Days)
Dosing: Two-week ED
L
Free FDC epitopes ($\times 10^3$ )
5 4 3 2 1 0
0 20 40 60 80
Time (Days)
M
Total # of GCBCs ($\times 10^3$ )
20 16 12 8 4 0
0 20 40 60 80
Time (Days)
N
# of invader-derived GCBCs ($\times 10^3$ )
20 16 12 8 4 0
0 20 40 60 80
Time (Days)
O
% HA founder-cell-derived GCBCs
Clone 2 Clone 3
Two-week ED
100 80 60 40 20 0
16 24 48
Time (days)
P
% HA invader-derived GCBCs
Clone 2 Clone 3
Two-week ED
100 80 60 40 20 0
16 24 48
Time (days)
Q
AUC all GCBCs ($\times 10^7$ cells.hr)
Clone type: 1 2 3
1e+01
1e+00
1e-01
1e-02
1e-03
***
***
***
***
***
Bolus Two-week ED
Dosing
R
Wtd. Ab. output (nM)
Epitope 1
100 80 60 40 20 0
Dosing
Bolus
Two-week ED
0 20 40 60 80 100
Time (Days)
S
Wtd. Ab. output (nM)
Epitope 2
100 80 60 40 20 0
0 20 40 60 80 100
Time (Days)
T
Wtd. Ab. output (nM)
Epitope 3
100 80 60 40 20 0
0 20 40 60 80 100
Time (Days)

Figure S10: **Simulations in Fig.5 performed with $+15\%$ Tfh cells per GC.** (A) Simulation schematic: the three distinct clones constituting the naive B cell repertoire had equal frequencies with distinct epitope specificities and affinities as low ($10\,\mu\mathrm{M}$), intermediate ($0.33\,\mu\mathrm{M}$) or high ($0.1\,\mu\mathrm{M}$). Simulation outputs for bolus and two-week ED immunisation: (B) Free antigen in circulation, (C) ICs formed with nIgMs ($IC_{\mathrm{nIgM}}$), (D) Total ICs formed with antibodies generated by extrafollicular and GC-derived plasma cells ($IC_{\mathrm{EF+GC}}$), (E) Number of B cells in the extrafollicular plasma cell state ($PC_{\mathrm{EF}}$), (F) Antibodies generated by extrafollicular and GC-derived plasma cells ($Ab_{\mathrm{EF+GC}}$), (G) ICs presented by SCS-M$\Phi$ ($IC_{\mathrm{SCM}}$), (H) Influx rate of GC founder B cells ($K_{\mathrm{seed}}$), (I and L) Normalized free FDC epitopes, (J and M) Total GC B cells (derived from founder and invader B cells), (K and N) Number of invader-derived GC B cells, % of high affinity ($\leq 0.007\,\mu\mathrm{M}$) GC B cells derived from clones $2$ and $3$ that are seeded by (O) founder or (P) invader B cells, (Q) AUC of all GC B cells over time and (R-T) Epitope-specific antibody output generated by GC-exiting plasma cells weighted by associated affinities. In panels O-P, each point represents individual GCs, boxes represent the middle $50\%$ of the data, with the centre lines and diamonds as the median and the mean, respectively. Means (lines) and standard deviations (shaded areas) were calculated across $48$ simulations. Colored boxes in A represent classes of the frequencies and affinities of naive B cells and do not reflect actual values or scale. P-values were obtained from the two-sided non-parametric Wilcoxon Rank-Sum (Mann-Whitney U) test, which was performed using the wilcox.test function in R and adjusted for multiple testing using the Benjamini-Hochberg approach. Statistical significance is indicated by asterisks ($^{*}\mathrm{P} < 0.05$, $^{**}\mathrm{P} < 0.01$, $^{***}\mathrm{P} < 0.001$).

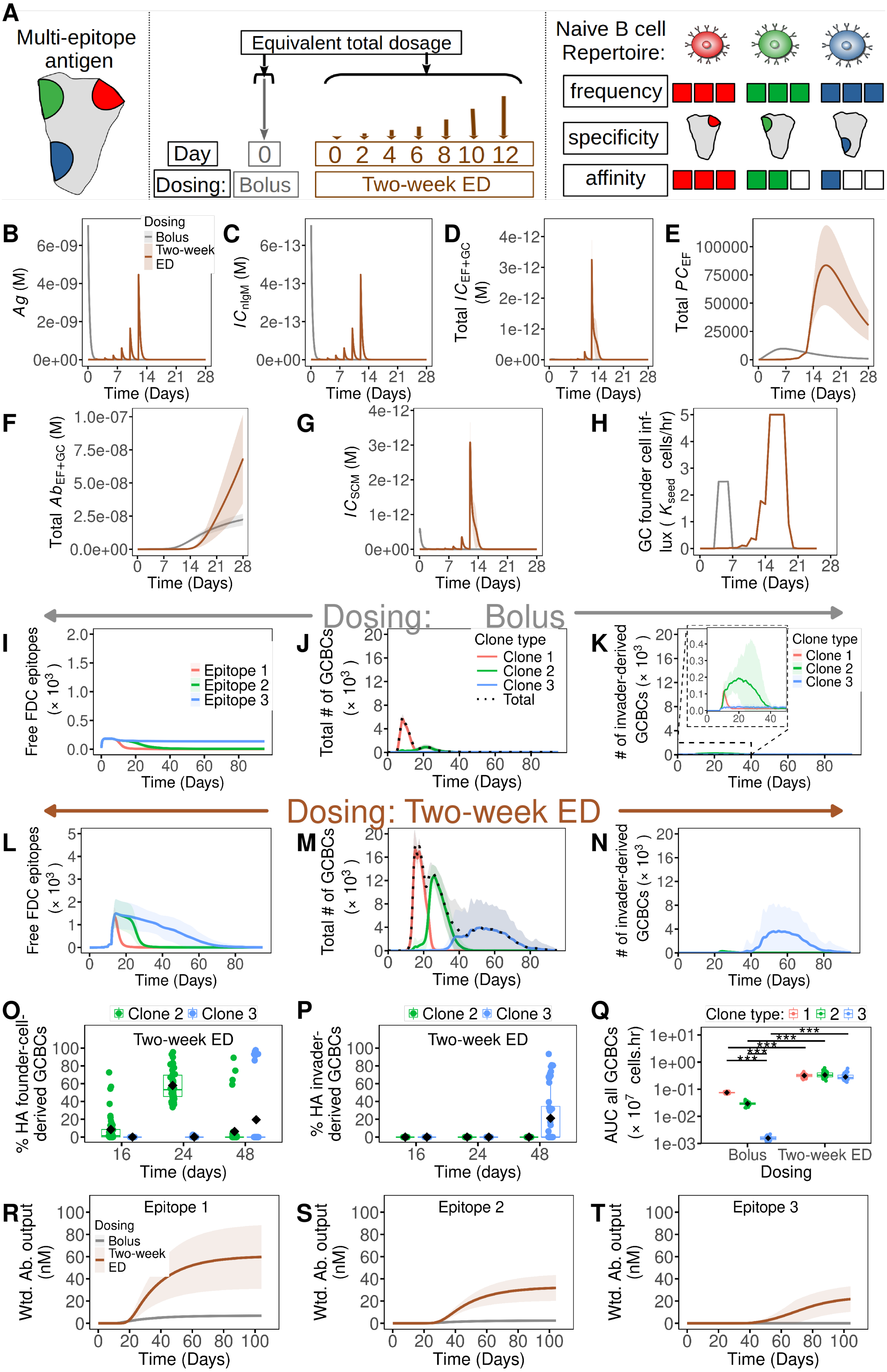

A
Multi-epitope antigen
Equivalent total dosage
Day 0 | 0 2 4 6 8 10 12
Dosing: Bolus | Two-week ED
Naive B cell Repertoire:
frequency
specificity
affinity
B
$Ag$ (M)
0e+00 2e-09 4e-09 6e-09
Dosing
Bolus
Two-week ED
0 7 14 21 28
Time (Days)
C
$IC_{nIgM}$ (M)
0e+00 2e-13 4e-13 6e-13
0 7 14 21 28
Time (Days)
D
Total $IC_{EF+GC}$ (M)
0e+00 1e-12 2e-12 3e-12 4e-12
0 7 14 21 28
Time (Days)
E
Total $PC_{EF}$
0 25000 50000 75000 100000
0 7 14 21 28
Time (Days)
F
Total $Ab_{EF+GC}$ (M)
0.0e+00 2.5e-08 5.0e-08 7.5e-08 1.0e-07
0 7 14 21 28
Time (Days)
G
$IC_{SCM}$ (M)
0e+00 1e-12 2e-12 3e-12 4e-12
0 7 14 21 28
Time (Days)
H
GC founder cell influx ($K_{seed}$ cells/hr)
0 1 2 3 4 5
0 7 14 21 28
Time (Days)
Dosing: Bolus
I
Free FDC epitopes ($\times 10^3$)
0.0 0.5 1.0 1.5 2.0
Epitope 1
Epitope 2
Epitope 3
0 20 40 60 80
Time (Days)
J
Total # of GCBCs ($\times 10^3$)
0 4 8 12 16 20
Clone type
Clone 1
Clone 2
Clone 3
Total
0 20 40 60 80
Time (Days)
K
# of invader-derived GCBCs ($\times 10^3$)
0 4 8 12 16 20
0.0 0.1 0.2 0.3 0.4
0 20 40
Clone type
Clone 1
Clone 2
Clone 3
0 20 40 60 80
Time (Days)
Dosing: Two-week ED
L
Free FDC epitopes ($\times 10^3$)
0 1 2 3 4 5
0 20 40 60 80
Time (Days)
M
Total # of GCBCs ($\times 10^3$)
0 4 8 12 16 20
0 20 40 60 80
Time (Days)
N
# of invader-derived GCBCs ($\times 10^3$)
0 4 8 12 16 20
0 20 40 60 80
Time (Days)
O
% HA founder-cell-derived GCBCs
Clone 2 Clone 3
Two-week ED
0 20 40 60 80 100
16 24 48
Time (days)
P
% HA invader-derived GCBCs
Clone 2 Clone 3
Two-week ED
0 20 40 60 80 100
16 24 48
Time (days)
Q
AUC all GCBCs ($\times 10^7$ cells.hr)
Clone type: 1 2 3
1e-03 1e-02 1e-01 1e+00 1e+01
*** *** *** *** ***
Bolus Two-week ED
Dosing
R
Wtd. Ab. output (nM)
Epitope 1
Dosing
Bolus
Two-week ED
0 20 40 60 80 100
0 20 40 60 80 100
Time (Days)
S
Wtd. Ab. output (nM)
Epitope 2
0 20 40 60 80 100
0 20 40 60 80 100
Time (Days)
T
Wtd. Ab. output (nM)
Epitope 3
0 20 40 60 80 100
0 20 40 60 80 100
Time (Days)

Figure S11: **Simulations in Fig.5 performed with $-20\%$ antigen dose.** (A) Simulation schematic: the three distinct clones constituting the naive B cell repertoire had equal frequencies with distinct epitope specificities and affinities as low ($10\,\mu\mathrm{M}$), intermediate ($0.33\,\mu\mathrm{M}$) or high ($0.1\,\mu\mathrm{M}$). Simulation outputs for bolus and two-week ED immunisation: (B) Free antigen in circulation, (C) ICs formed with nIgMs ($IC_{\mathrm{nIgM}}$), (D) Total ICs formed with antibodies generated by extrafollicular and GC-derived plasma cells ($IC_{\mathrm{EF+GC}}$), (E) Number of B cells in the extrafollicular plasma cell state ($PC_{\mathrm{EF}}$), (F) Antibodies generated by extrafollicular and GC-derived plasma cells ($Ab_{\mathrm{EF+GC}}$), (G) ICs presented by SCS-M$\Phi$ ($IC_{\mathrm{SCM}}$), (H) Influx rate of GC founder B cells ($K_{\mathrm{seed}}$), (I and L) Normalized free FDC epitopes, (J and M) Total GC B cells (derived from founder and invader B cells), (K and N) Number of invader-derived GC B cells, % of high affinity ($\leq 0.007\,\mu\mathrm{M}$) GC B cells derived from clones $2$ and $3$ that are seeded by (O) founder or (P) invader B cells, (Q) AUC of all GC B cells over time and (R-T) Epitope-specific antibody output generated by GC-exiting plasma cells weighted by associated affinities. In panels O-P, each point represents individual GCs, boxes represent the middle $50\%$ of the data, with the centre lines and diamonds as the median and the mean, respectively. Means (lines) and standard deviations (shaded areas) were calculated across $48$ simulations. Colored boxes in A represent classes of the frequencies and affinities of naive B cells and do not reflect actual values or scale. P-values were obtained from the two-sided non-parametric Wilcoxon Rank-Sum (Mann-Whitney U) test, which was performed using the wilcox.test function in R and adjusted for multiple testing using the Benjamini-Hochberg approach. Statistical significance is indicated by asterisks ($^{*}$P$< 0.05$, $^{**}$P$< 0.01$, $^{***}$P$< 0.001$).

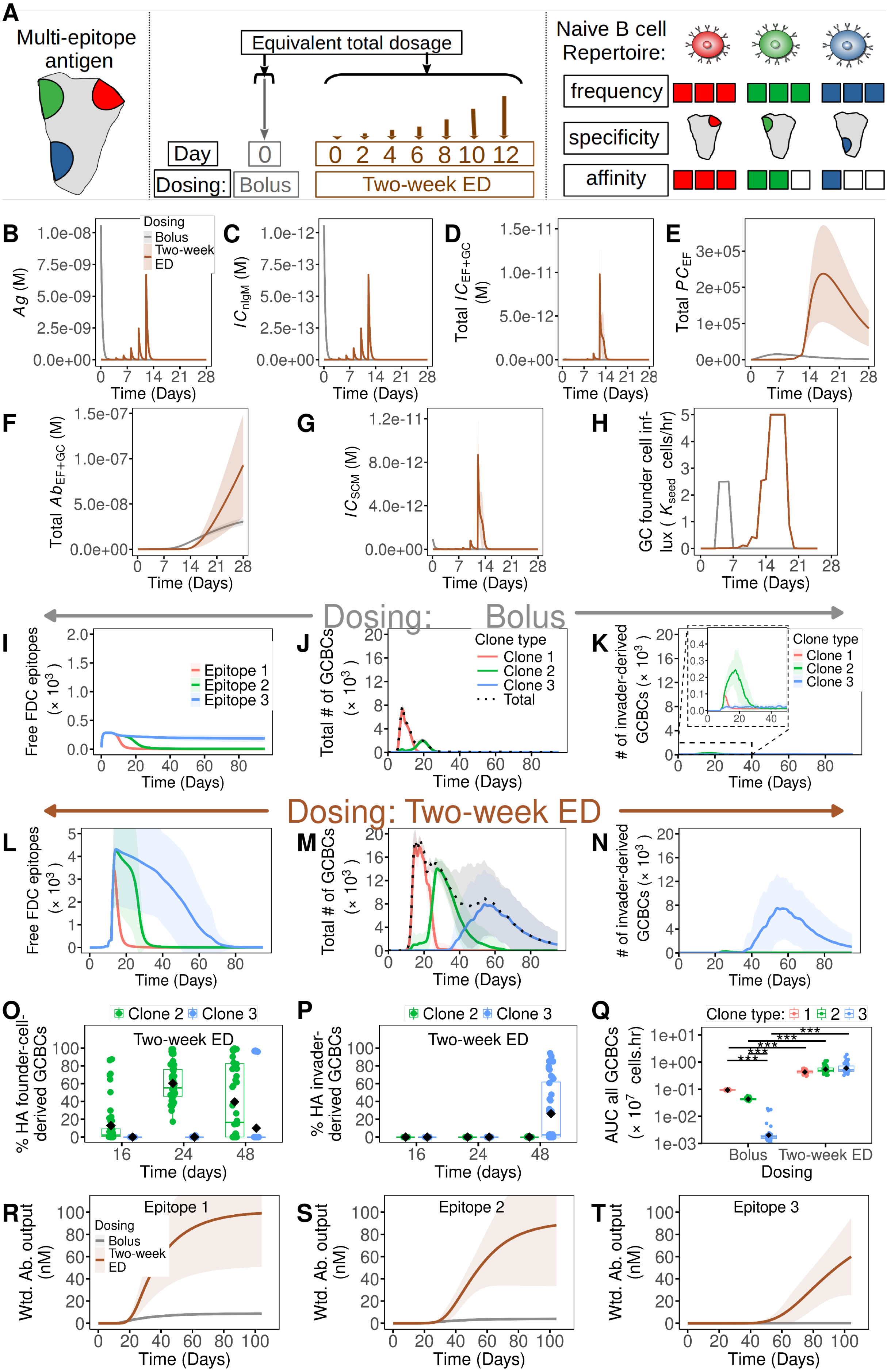

A
Multi-epitope antigen
Equivalent total dosage
Day
0
0 2 4 6 8 10 12
Dosing:
Bolus
Two-week ED
Naive B cell Repertoire:
frequency
specificity
affinity
B
$Ag$ (M)
1.0e-08
7.5e-09
5.0e-09
2.5e-09
0.0e+00
Dosing
Bolus
Two-week ED
0 7 14 21 28
Time (Days)
C
$IC_{nIgM}$ (M)
1.0e-12
7.5e-13
5.0e-13
2.5e-13
0.0e+00
0 7 14 21 28
Time (Days)
D
Total $IC_{EF+GC}$ (M)
1.5e-11
1.0e-11
5.0e-12
0.0e+00
0 7 14 21 28
Time (Days)
E
Total $PC_{EF}$
3e+05
2e+05
1e+05
0e+00
0 7 14 21 28
Time (Days)
F
Total $Ab_{EF+GC}$ (M)
1.5e-07
1.0e-07
5.0e-08
0.0e+00
0 7 14 21 28
Time (Days)
G
$IC_{SCM}$ (M)
1.2e-11
8.0e-12
4.0e-12
0.0e+00
0 7 14 21 28
Time (Days)
H
GC founder cell inf-lux ( $K_{seed}$ cells/hr)
5
4
3
2
1
0
0 7 14 21 28
Time (Days)
Dosing: Bolus
I
Free FDC epitopes ($\times 10^3$ )
2.0
1.5
1.0
0.5
0.0
Epitope 1
Epitope 2
Epitope 3
0 20 40 60 80
Time (Days)
J
Total # of GCBCs ($\times 10^3$ )
20
16
12
8
4
0
Clone type
Clone 1
Clone 2
Clone 3
Total
0 20 40 60 80
Time (Days)
K
# of invader-derived GCBCs ($\times 10^3$ )
20
16
12
8
4
0
0.4
0.3
0.2
0.1
0.0
0 20 40
Clone type
Clone 1
Clone 2
Clone 3
0 20 40 60 80
Time (Days)
Dosing: Two-week ED
L
Free FDC epitopes ($\times 10^3$ )
5
4
3
2
1
0
0 20 40 60 80
Time (Days)
M
Total # of GCBCs ($\times 10^3$ )
20
16
12
8
4
0
0 20 40 60 80
Time (Days)
N
# of invader-derived GCBCs ($\times 10^3$ )
20
16
12
8
4
0
0 20 40 60 80
Time (Days)
O
% HA founder-cell-derived GCBCs
Clone 2
Clone 3
Two-week ED
100
80
60
40
20
0
16 24 48
Time (days)
P
% HA invader-derived GCBCs
Clone 2
Clone 3
Two-week ED
100
80
60
40
20
0
16 24 48
Time (days)
Q
AUC all GCBCs ($\times 10^7$ cells.hr)
Clone type: 1 2 3
1e+01
1e+00
1e-01
1e-02
1e-03
***
***
***
***
***
Bolus
Two-week ED
Dosing
R
Wtd. Ab. output (nM)
Epitope 1
100
80
60
40
20
0
Dosing
Bolus
Two-week ED
0 20 40 60 80 100
Time (Days)
S
Wtd. Ab. output (nM)
Epitope 2
100
80
60
40
20
0
0 20 40 60 80 100
Time (Days)
T
Wtd. Ab. output (nM)
Epitope 3
100
80
60
40
20
0
0 20 40 60 80 100
Time (Days)

Figure S12: **Simulations in Fig.5 performed with $+20\%$ antigen dose.** (A) Simulation schematic: the three distinct clones constituting the naive B cell repertoire had equal frequencies with distinct epitope specificities and affinities as low ($10\,\mu\mathrm{M}$), intermediate ($0.33\,\mu\mathrm{M}$) or high ($0.1\,\mu\mathrm{M}$). Simulation outputs for bolus and two-week ED immunisation: (B) Free antigen in circulation, (C) ICs formed with nIgMs ($IC_{\mathrm{nIgM}}$), (D) Total ICs formed with antibodies generated by extrafollicular and GC-derived plasma cells ($IC_{\mathrm{EF+GC}}$), (E) Number of B cells in the extrafollicular plasma cell state ($PC_{\mathrm{EF}}$), (F) Antibodies generated by extrafollicular and GC-derived plasma cells ($Ab_{\mathrm{EF+GC}}$), (G) ICs presented by SCS-M$\Phi$ ($IC_{\mathrm{SCM}}$), (H) Influx rate of GC founder B cells ($K_{\mathrm{seed}}$), (I and L) Normalized free FDC epitopes, (J and M) Total GC B cells (derived from founder and invader B cells), (K and N) Number of invader-derived GC B cells, % of high affinity ($\leq 0.007\,\mu\mathrm{M}$) GC B cells derived from clones $2$ and $3$ that are seeded by (O) founder or (P) invader B cells, (Q) AUC of all GC B cells over time and (R-T) Epitope-specific antibody output generated by GC-exiting plasma cells weighted by associated affinities. In panels O-P, each point represents individual GCs, boxes represent the middle $50\%$ of the data, with the centre lines and diamonds as the median and the mean, respectively. Means (lines) and standard deviations (shaded areas) were calculated across $48$ simulations. Colored boxes in A represent classes of the frequencies and affinities of naive B cells and do not reflect actual values or scale. P-values were obtained from the two-sided non-parametric Wilcoxon Rank-Sum (Mann-Whitney U) test, which was performed using the wilcox.test function in R and adjusted for multiple testing using the Benjamini-Hochberg approach. Statistical significance is indicated by asterisks ($^{*}$P$< 0.05$, $^{**}$P$< 0.01$, $^{***}$P$< 0.001$).

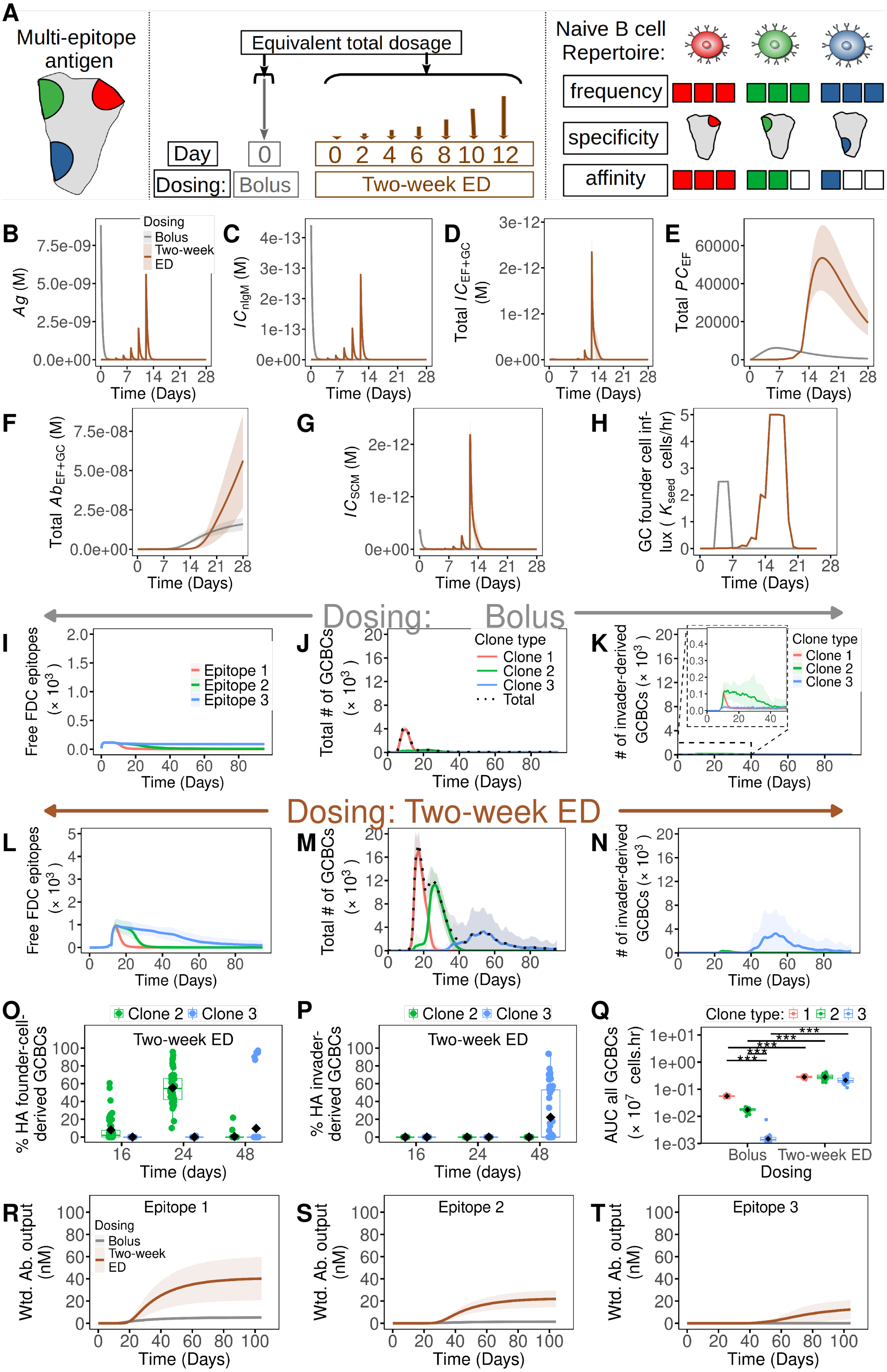

A
Multi-epitope antigen
Equivalent total dosage
Day
0
0 2 4 6 8 10 12
Dosing:
Bolus
Two-week ED
Naive B cell Repertoire:
frequency
specificity
affinity
B
$Ag$ (M)
7.5e-09
5.0e-09
2.5e-09
0.0e+00
Dosing
Bolus
Two-week ED
0 7 14 21 28
Time (Days)
C
$IC_{nIgM}$ (M)
4e-13
3e-13
2e-13
1e-13
0e+00
0 7 14 21 28
Time (Days)
D
Total $IC_{EF+GC}$ (M)
3e-12
2e-12
1e-12
0e+00
0 7 14 21 28
Time (Days)
E
Total $PC_{EF}$
60000
40000
20000
0
0 7 14 21 28
Time (Days)
F
Total $Ab_{EF+GC}$ (M)
7.5e-08
5.0e-08
2.5e-08
0.0e+00
0 7 14 21 28
Time (Days)
G
$IC_{SCM}$ (M)
2e-12
1e-12
0e+00
0 7 14 21 28
Time (Days)
H
GC founder cell influx ( $K_{seed}$ cells/hr)
5
4
3
2
1
0
0 7 14 21 28
Time (Days)
Dosing: Bolus
I
Free FDC epitopes ($\times 10^3$)
2.0
1.5
1.0
0.5
0.0
Epitope 1
Epitope 2
Epitope 3
0 20 40 60 80
Time (Days)
J
Total # of GCBCs ($\times 10^3$)
20
16
12
8
4
0
Clone type
Clone 1
Clone 2
Clone 3
Total
0 20 40 60 80
Time (Days)
K
# of invader-derived GCBCs ($\times 10^3$)
20
16
12
8
4
0
0.4
0.3
0.2
0.1
0.0
0 20 40
Clone type
Clone 1
Clone 2
Clone 3
0 20 40 60 80
Time (Days)
Dosing: Two-week ED
L
Free FDC epitopes ($\times 10^3$)
5
4
3
2
1
0
0 20 40 60 80
Time (Days)
M
Total # of GCBCs ($\times 10^3$)
20
16
12
8
4
0
0 20 40 60 80
Time (Days)
N
# of invader-derived GCBCs ($\times 10^3$)
20
16
12
8
4
0
0 20 40 60 80
Time (Days)
O
Clone 2
Clone 3
Two-week ED
% HA founder-cell-derived GCBCs
100
80
60
40
20
0
16 24 48
Time (days)
P
Clone 2
Clone 3
Two-week ED
% HA invader-derived GCBCs
100
80
60
40
20
0
16 24 48
Time (days)
Q
Clone type: 1 2 3
AUC all GCBCs ($\times 10^7$ cells.hr)
1e+01
1e+00
1e-01
1e-02
1e-03
***
***
***
***
***
Bolus
Two-week ED
Dosing
R
Epitope 1
Wtd. Ab. output (nM)
100
80
60
40
20
0
Dosing
Bolus
Two-week ED
0 20 40 60 80 100
Time (Days)
S
Epitope 2
Wtd. Ab. output (nM)
100
80
60
40
20
0
0 20 40 60 80 100
Time (Days)
T
Epitope 3
Wtd. Ab. output (nM)
100
80
60
40
20
0
0 20 40 60 80 100
Time (Days)

Figure S13: **Simulations in Fig.5 performed with decreased binding affinity of nIgMs (**$-20\%$ $K_{\mathrm{on-nIgM}}$**).** (A) Simulation schematic: the three distinct clones constituting the naive B cell repertoire had equal frequencies with distinct epitope specificities and affinities as low ($10\,\mu\mathrm{M}$), intermediate ($0.33\,\mu\mathrm{M}$) or high ($0.1\,\mu\mathrm{M}$). Simulation outputs for bolus and two-week ED immunisation: (B) Free antigen in circulation, (C) ICs formed with nIgMs ($IC_{\mathrm{nIgM}}$), (D) Total ICs formed with antibodies generated by extrafollicular and GC-derived plasma cells ($IC_{\mathrm{EF+GC}}$), (E) Number of B cells in the extrafollicular plasma cell state ($PC_{\mathrm{EF}}$), (F) Antibodies generated by extrafollicular and GC-derived plasma cells ($Ab_{\mathrm{EF+GC}}$), (G) ICs presented by SCS-M$\Phi$ ($IC_{\mathrm{SCM}}$), (H) Influx rate of GC founder B cells ($K_{\mathrm{seed}}$), (I and L) Normalized free FDC epitopes, (J and M) Total GC B cells (derived from founder and invader B cells), (K and N) Number of invader-derived GC B cells, % of high affinity ($\leq 0.007\,\mu\mathrm{M}$) GC B cells derived from clones $2$ and $3$ that are seeded by (O) founder or (P) invader B cells, (Q) AUC of all GC B cells over time and (R-T) Epitope-specific antibody output generated by GC-exiting plasma cells weighted by associated affinities. In panels O-P, each point represents individual GCs, boxes represent the middle $50\%$ of the data, with the centre lines and diamonds as the median and the mean, respectively. Means (lines) and standard deviations (shaded areas) were calculated across $48$ simulations. Colored boxes in A represent classes of the frequencies and affinities of naive B cells and do not reflect actual values or scale. P-values were obtained from the two-sided non-parametric Wilcoxon Rank-Sum (Mann-Whitney U) test, which was performed using the wilcox.test function in R and adjusted for multiple testing using the Benjamini-Hochberg approach. Statistical significance is indicated by asterisks ($^{*}\mathrm{P} < 0.05$, $^{**}\mathrm{P} < 0.01$, $^{***}\mathrm{P} < 0.001$).

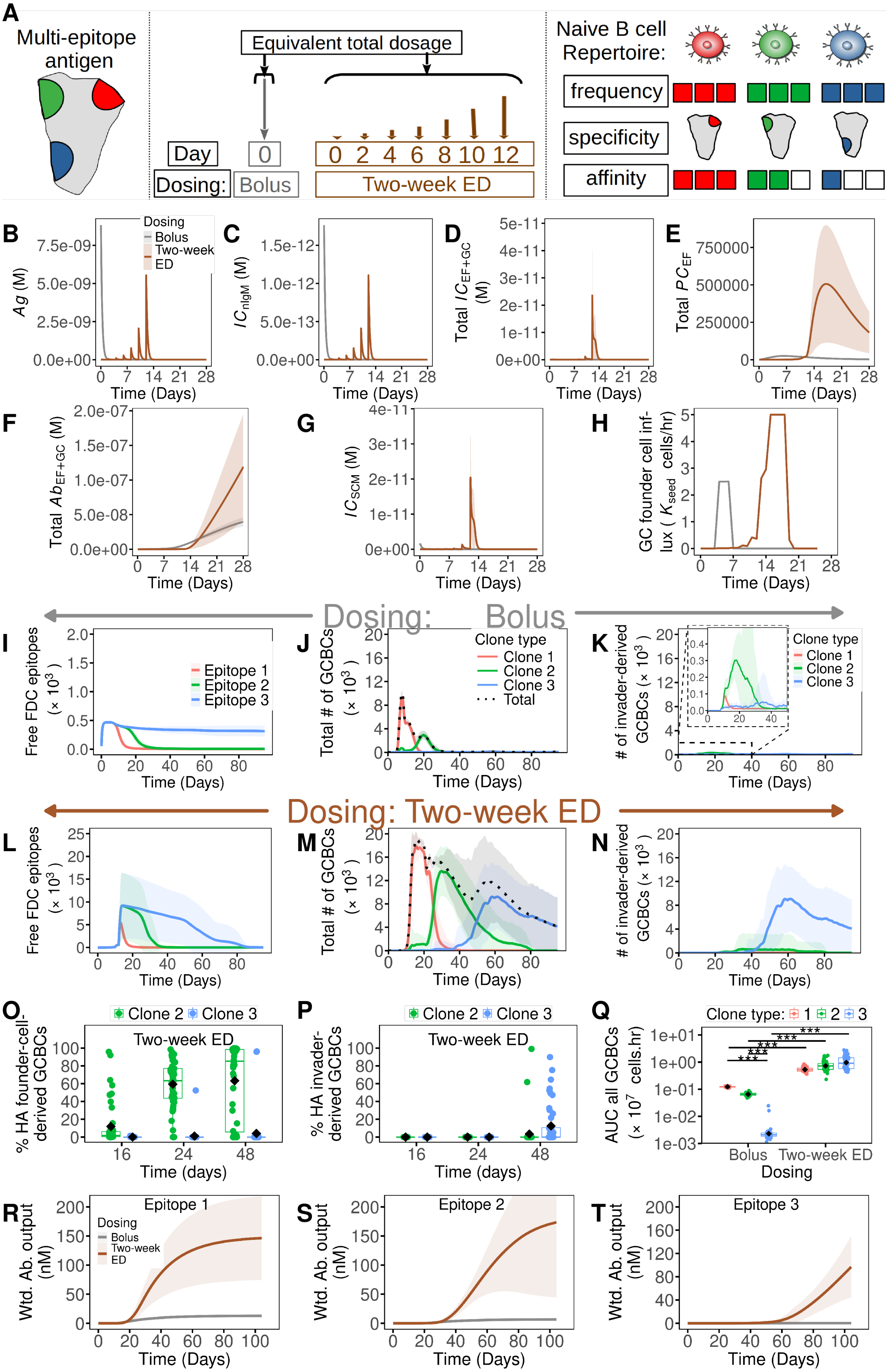

A
Multi-epitope antigen
Equivalent total dosage
Day
0
0 2 4 6 8 10 12
Dosing:
Bolus
Two-week ED
Naive B cell Repertoire:
frequency
specificity
affinity
B
$Ag$ (M)
7.5e-09
5.0e-09
2.5e-09
0.0e+00
Dosing
Bolus
Two-week ED
0 7 14 21 28
Time (Days)
C
$IC_{nIgM}$ (M)
1.5e-12
1.0e-12
5.0e-13
0.0e+00
0 7 14 21 28
Time (Days)
D
Total $IC_{EF+GC}$ (M)
5e-11
4e-11
3e-11
2e-11
1e-11
0e+00
0 7 14 21 28
Time (Days)
E
Total $PC_{EF}$
750000
500000
250000
0
0 7 14 21 28
Time (Days)
F
Total $Ab_{EF+GC}$ (M)
2.0e-07
1.5e-07
1.0e-07
5.0e-08
0.0e+00
0 7 14 21 28
Time (Days)
G
$IC_{SCM}$ (M)
4e-11
3e-11
2e-11
1e-11
0e+00
0 7 14 21 28
Time (Days)
H
GC founder cell influx ( $K_{seed}$ cells/hr)
5
4
3
2
1
0
0 7 14 21 28
Time (Days)
Dosing: Bolus
I
Free FDC epitopes ($\times 10^3$ )
2.0
1.5
1.0
0.5
0.0
Epitope 1
Epitope 2
Epitope 3
0 20 40 60 80
Time (Days)
J
Total # of GCBCs ($\times 10^3$ )
20
16
12
8
4
0
Clone type
Clone 1
Clone 2
Clone 3
Total
0 20 40 60 80
Time (Days)
K
# of invader-derived GCBCs ($\times 10^3$ )
20
16
12
8
4
0
0.4
0.3
0.2
0.1
0.0
0 20 40
Clone type
Clone 1
Clone 2
Clone 3
0 20 40 60 80
Time (Days)
Dosing: Two-week ED
L
Free FDC epitopes ($\times 10^3$ )
25
20
15
10
5
0
0 20 40 60 80
Time (Days)
M
Total # of GCBCs ($\times 10^3$ )
20
16
12
8
4
0
0 20 40 60 80
Time (Days)
N
# of invader-derived GCBCs ($\times 10^3$ )
20
16
12
8
4
0
0 20 40 60 80
Time (Days)
O
% HA founder-cell-derived GCBCs
Clone 2
Clone 3
Two-week ED
100
80
60
40
20
0
16 24 48
Time (days)
P
% HA invader-derived GCBCs
Clone 2
Clone 3
Two-week ED
100
80
60
40
20
0
16 24 48
Time (days)
Q
AUC all GCBCs ($\times 10^7$ cells.hr)
Clone type: 1 2 3
1e+01
1e+00
1e-01
1e-02
1e-03
***
***
***
***
***
Bolus
Two-week ED
Dosing
R
Wtd. Ab. output (nM)
Epitope 1
200
150
100
50
0
Dosing
Bolus
Two-week ED
0 20 40 60 80 100
Time (Days)
S
Wtd. Ab. output (nM)
Epitope 2
200
150
100
50
0
0 20 40 60 80 100
Time (Days)
T
Wtd. Ab. output (nM)
Epitope 3
200
160
120
80
40
0
0 20 40 60 80 100
Time (Days)

Figure S14: **Simulations in Fig.5 performed with increased binding affinity of nIgMs ($+20\%$ $K_{\mathrm{on-nIgM}}$).** (A) Simulation schematic: the three distinct clones constituting the naive B cell repertoire had equal frequencies with distinct epitope specificities and affinities as low ($10\,\mu\mathrm{M}$), intermediate ($0.33\,\mu\mathrm{M}$) or high ($0.1\,\mu\mathrm{M}$). Simulation outputs for bolus and two-week ED immunisation: (B) Free antigen in circulation, (C) ICs formed with nIgMs ($IC_{\mathrm{nIgM}}$), (D) Total ICs formed with antibodies generated by extrafollicular and GC-derived plasma cells ($IC_{\mathrm{EF+GC}}$), (E) Number of B cells in the extrafollicular plasma cell state ($PC_{\mathrm{EF}}$), (F) Antibodies generated by extrafollicular and GC-derived plasma cells ($Ab_{\mathrm{EF+GC}}$), (G) ICs presented by SCS-M$\Phi$ ($IC_{\mathrm{SCM}}$), (H) Influx rate of GC founder B cells ($K_{\mathrm{seed}}$), (I and L) Normalized free FDC epitopes, (J and M) Total GC B cells (derived from founder and invader B cells), (K and N) Number of invader-derived GC B cells, % of high affinity ($\leq 0.007\,\mu\mathrm{M}$) GC B cells derived from clones $2$ and $3$ that are seeded by (O) founder or (P) invader B cells, (Q) AUC of all GC B cells over time and (R-T) Epitope-specific antibody output generated by GC-exiting plasma cells weighted by associated affinities. In panels O-P, each point represents individual GCs, boxes represent the middle $50\%$ of the data, with the centre lines and diamonds as the median and the mean, respectively. Means (lines) and standard deviations (shaded areas) were calculated across $48$ simulations. Colored boxes in A represent classes of the frequencies and affinities of naive B cells and do not reflect actual values or scale. P-values were obtained from the two-sided non-parametric Wilcoxon Rank-Sum (Mann-Whitney U) test, which was performed using the wilcox.test function in R and adjusted for multiple testing using the Benjamini-Hochberg approach. Statistical significance is indicated by asterisks ($^{*}$P$< 0.05$, $^{**}$P$< 0.01$, $^{***}$P$< 0.001$).

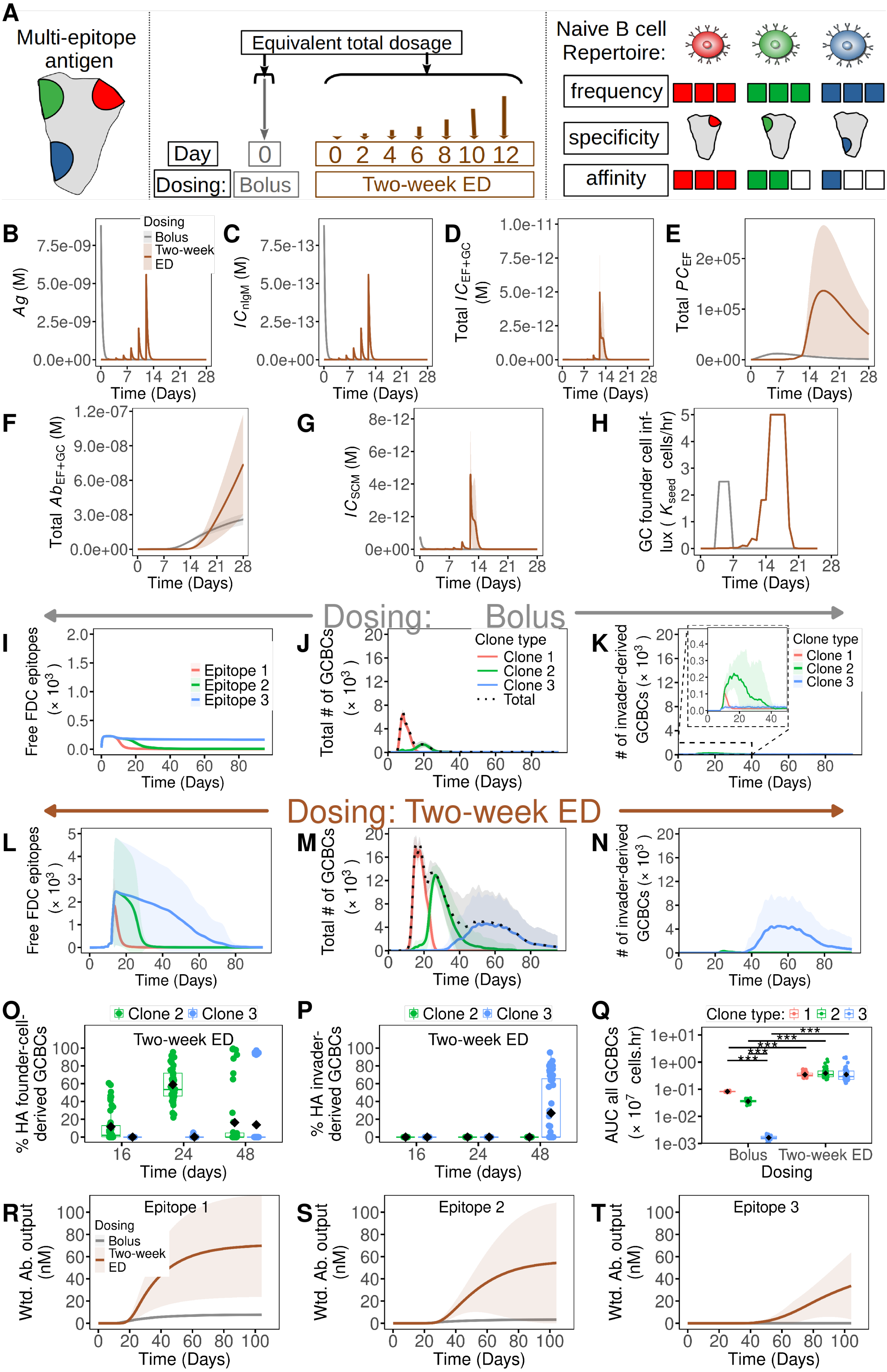

A
Multi-epitope antigen
Equivalent total dosage
Day
0
0 2 4 6 8 10 12
Dosing:
Bolus
Two-week ED
Naive B cell Repertoire:
frequency
specificity
affinity
B
$Ag$ (M)
7.5e-09
5.0e-09
2.5e-09
0.0e+00
0 7 14 21 28
Time (Days)
Dosing
Bolus
Two-week ED
C
$IC_{nIgM}$ (M)
7.5e-13
5.0e-13
2.5e-13
0.0e+00
0 7 14 21 28
Time (Days)
D
Total $IC_{EF+GC}$ (M)
1.0e-11
7.5e-12
5.0e-12
2.5e-12
0.0e+00
0 7 14 21 28
Time (Days)
E
Total $PC_{EF}$
2e+05
1e+05
0e+00
0 7 14 21 28
Time (Days)
F
Total $Ab_{EF+GC}$ (M)
1.2e-07
9.0e-08
6.0e-08
3.0e-08
0.0e+00
0 7 14 21 28
Time (Days)
G
$IC_{SCM}$ (M)
8e-12
6e-12
4e-12
2e-12
0e+00
0 7 14 21 28
Time (Days)
H
GC founder cell inf-lux ($K_{seed}$ cells/hr)
5
4
3
2
1
0
0 7 14 21 28
Time (Days)
Dosing: Bolus
I
Free FDC epitopes ($\times 10^3$)
2.0
1.5
1.0
0.5
0.0
0 20 40 60 80
Time (Days)
Epitope 1
Epitope 2
Epitope 3
J
Total # of GCBCs ($\times 10^3$)
20
16
12
8
4
0
0 20 40 60 80
Time (Days)
Clone type
Clone 1
Clone 2
Clone 3
Total
K
# of invader-derived GCBCs ($\times 10^3$)
20
16
12
8
4
0
0 20 40 60 80
Time (Days)
0.4
0.3
0.2
0.1
0.0
0 20 40
Clone type
Clone 1
Clone 2
Clone 3
Dosing: Two-week ED
L
Free FDC epitopes ($\times 10^3$)
5
4
3
2
1
0
0 20 40 60 80
Time (Days)
M
Total # of GCBCs ($\times 10^3$)
20
16
12
8
4
0
0 20 40 60 80
Time (Days)
N
# of invader-derived GCBCs ($\times 10^3$)
20
16
12
8
4
0
0 20 40 60 80
Time (Days)
O
% HA founder-cell-derived GCBCs
Clone 2
Clone 3
Two-week ED
100
80
60
40
20
0
16 24 48
Time (days)
P
% HA invader-derived GCBCs
Clone 2
Clone 3
Two-week ED
100
80
60
40
20
0
16 24 48
Time (days)
Q
AUC all GCBCs ($\times 10^7$ cells.hr)
Clone type: 1 2 3
1e+01
1e+00
1e-01
1e-02
1e-03
***
***
***
***
***
Bolus
Two-week ED
Dosing
R
Wtd. Ab. output (nM)
Epitope 1
Dosing
Bolus
Two-week ED
100
80
60
40
20
0
0 20 40 60 80 100
Time (Days)
S
Wtd. Ab. output (nM)
Epitope 2
100
80
60
40
20
0
0 20 40 60 80 100
Time (Days)
T
Wtd. Ab. output (nM)
Epitope 3
100
80
60
40
20
0
0 20 40 60 80 100
Time (Days)

Figure S15: **Simulations in Fig.5 performed with decreased production rate ($-33\%$) of $Ab_{\mathrm{EF}}$.** (A) Simulation schematic: the three distinct clones constituting the naive B cell repertoire had equal frequencies with distinct epitope specificities and affinities as low ($10\,\mu\mathrm{M}$), intermediate ($0.33\,\mu\mathrm{M}$) or high ($0.1\,\mu\mathrm{M}$). Simulation outputs for bolus and two-week ED immunisation: (B) Free antigen in circulation, (C) ICs formed with nIgMs ($IC_{\mathrm{nIgM}}$), (D) Total ICs formed with antibodies generated by extrafollicular and GC-derived plasma cells ($IC_{\mathrm{EF+GC}}$), (E) Number of B cells in the extrafollicular plasma cell state ($PC_{\mathrm{EF}}$), (F) Antibodies generated by extrafollicular and GC-derived plasma cells ($Ab_{\mathrm{EF+GC}}$), (G) ICs presented by SCS-M$\Phi$ ($IC_{\mathrm{SCM}}$), (H) Influx rate of GC founder B cells ($K_{\mathrm{seed}}$), (I and L) Normalized free FDC epitopes, (J and M) Total GC B cells (derived from founder and invader B cells), (K and N) Number of invader-derived GC B cells, % of high affinity ($\leq 0.007\,\mu\mathrm{M}$) GC B cells derived from clones $2$ and $3$ that are seeded by (O) founder or (P) invader B cells, (Q) AUC of all GC B cells over time and (R-T) Epitope-specific antibody output generated by GC-exiting plasma cells weighted by associated affinities. In panels O-P, each point represents individual GCs, boxes represent the middle $50\%$ of the data, with the centre lines and diamonds as the median and the mean, respectively. Means (lines) and standard deviations (shaded areas) were calculated across $48$ simulations. Colored boxes in A represent classes of the frequencies and affinities of naive B cells and do not reflect actual values or scale. P-values were obtained from the two-sided non-parametric Wilcoxon Rank-Sum (Mann-Whitney U) test, which was performed using the wilcox.test function in R and adjusted for multiple testing using the Benjamini-Hochberg approach. Statistical significance is indicated by asterisks ($^{*}\mathrm{P} < 0.05$, $^{**}\mathrm{P} < 0.01$, $^{***}\mathrm{P} < 0.001$).

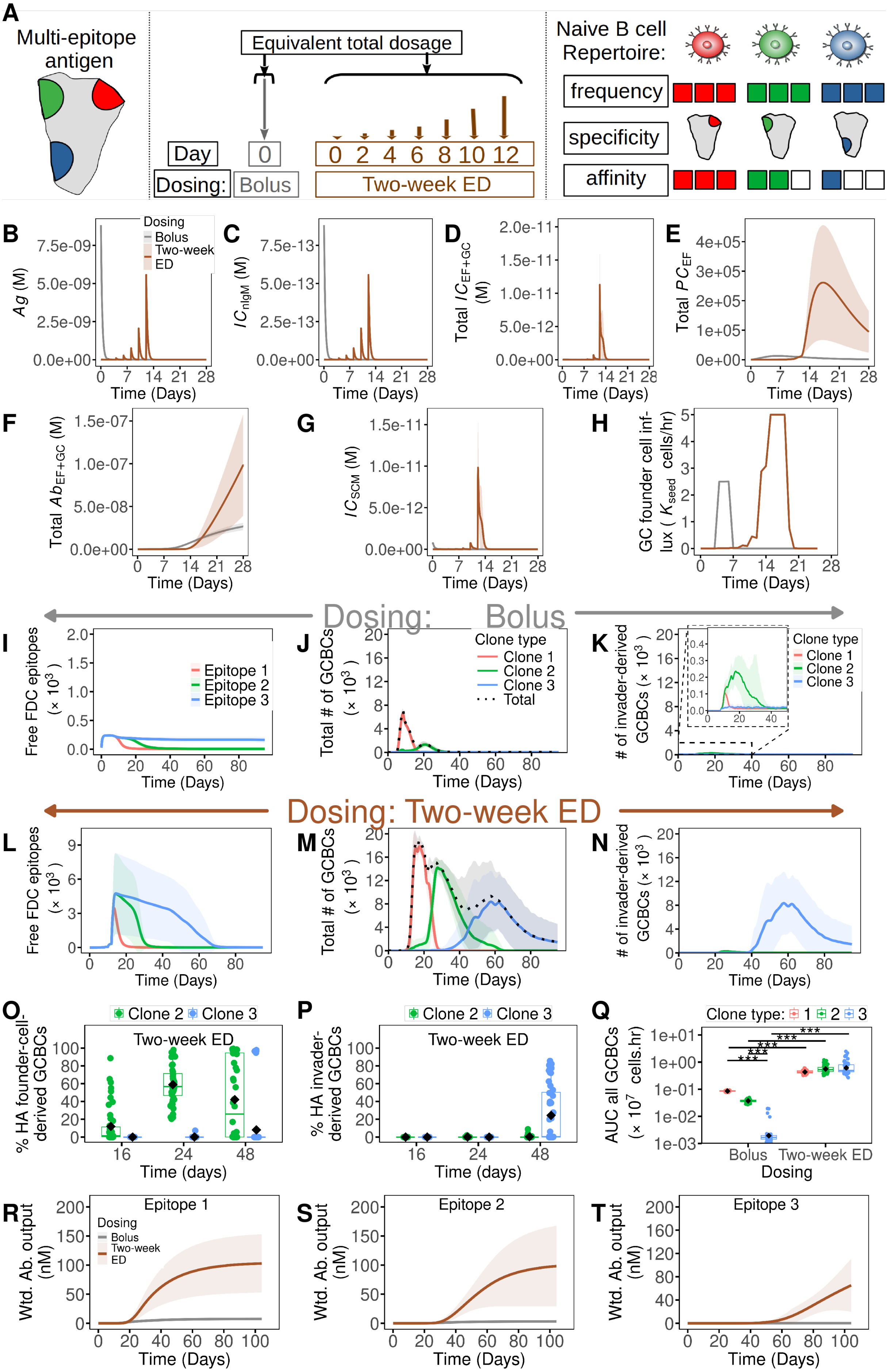


A
Multi-epitope antigen
Equivalent total dosage
Day
0
0 2 4 6 8 10 12
Dosing:
Bolus
Two-week ED
Naive B cell Repertoire:
frequency
specificity
affinity
B
$Ag$ (M)
7.5e-09
5.0e-09
2.5e-09
0.0e+00
Dosing
Bolus
Two-week ED
0 7 14 21 28
Time (Days)
C
$IC_{nIgM}$ (M)
7.5e-13
5.0e-13
2.5e-13
0.0e+00
0 7 14 21 28
Time (Days)
D
Total $IC_{EF+GC}$ (M)
2.0e-11
1.5e-11
1.0e-11
5.0e-12
0.0e+00
0 7 14 21 28
Time (Days)
E
Total $PC_{EF}$
4e+05
3e+05
2e+05
1e+05
0e+00
0 7 14 21 28
Time (Days)
F
Total $Ab_{EF+GC}$ (M)
1.5e-07
1.0e-07
5.0e-08
0.0e+00
0 7 14 21 28
Time (Days)
G
$IC_{SCM}$ (M)
1.5e-11
1.0e-11
5.0e-12
0.0e+00
0 7 14 21 28
Time (Days)
H
GC founder cell inf-lux ( $K_{seed}$ cells/hr)
5
4
3
2
1
0
0 7 14 21 28
Time (Days)
Dosing: Bolus
I
Free FDC epitopes ($\times 10^3$ )
2.0
1.5
1.0
0.5
0.0
Epitope 1
Epitope 2
Epitope 3
0 20 40 60 80
Time (Days)
J
Total # of GCBCs ($\times 10^3$ )
20
16
12
8
4
0
Clone type
Clone 1
Clone 2
Clone 3
Total
0 20 40 60 80
Time (Days)
K
# of invader-derived GCBCs ($\times 10^3$ )
20
16
12
8
4
0
0.4
0.3
0.2
0.1
0.0
0 20 40
Clone type
Clone 1
Clone 2
Clone 3
0 20 40 60 80
Time (Days)
Dosing: Two-week ED
L
Free FDC epitopes ($\times 10^3$ )
9
6
3
0
0 20 40 60 80
Time (Days)
M
Total # of GCBCs ($\times 10^3$ )
20
16
12
8
4
0
0 20 40 60 80
Time (Days)
N
# of invader-derived GCBCs ($\times 10^3$ )
20
16
12
8
4
0
0 20 40 60 80
Time (Days)
O
% HA founder-cell-derived GCBCs
Clone 2 Clone 3
Two-week ED
100
80
60
40
20
0
16 24 48
Time (days)
P
% HA invader-derived GCBCs
Clone 2 Clone 3
Two-week ED
100
80
60
40
20
0
16 24 48
Time (days)
Q
AUC all GCBCs ($\times 10^7$ cells.hr)
Clone type: 1 2 3
1e+01
1e+00
1e-01
1e-02
1e-03
***
***
***
***
***
Bolus Two-week ED
Dosing
R
Wtd. Ab. output (nM)
Epitope 1
200
150
100
50
0
Dosing
Bolus
Two-week ED
0 20 40 60 80 100
Time (Days)
S
Wtd. Ab. output (nM)
Epitope 2
200
150
100
50
0
0 20 40 60 80 100
Time (Days)
T
Wtd. Ab. output (nM)
Epitope 3
200
160
120
80
40
0
0 20 40 60 80 100
Time (Days)

Figure S16: **Simulations in Fig.5 performed with increased production rate ($+33\%$) of $Ab_{\mathrm{EF}}$.** (A) Simulation schematic: the three distinct clones constituting the naive B cell repertoire had equal frequencies with distinct epitope specificities and affinities as low ($10\,\mu\mathrm{M}$), intermediate ($0.33\,\mu\mathrm{M}$) or high ($0.1\,\mu\mathrm{M}$). Simulation outputs for bolus and two-week ED immunisation: (B) Free antigen in circulation, (C) ICs formed with nIgMs ($IC_{\mathrm{nIgM}}$), (D) Total ICs formed with antibodies generated by extrafollicular and GC-derived plasma cells ($IC_{\mathrm{EF+GC}}$), (E) Number of B cells in the extrafollicular plasma cell state ($PC_{\mathrm{EF}}$), (F) Antibodies generated by extrafollicular and GC-derived plasma cells ($Ab_{\mathrm{EF+GC}}$), (G) ICs presented by SCS-M$\Phi$ ($IC_{\mathrm{SCM}}$), (H) Influx rate of GC founder B cells ($K_{\mathrm{seed}}$), (I and L) Normalized free FDC epitopes, (J and M) Total GC B cells (derived from founder and invader B cells), (K and N) Number of invader-derived GC B cells, % of high affinity ($\leq 0.007\,\mu\mathrm{M}$) GC B cells derived from clones $2$ and $3$ that are seeded by (O) founder or (P) invader B cells, (Q) AUC of all GC B cells over time and (R-T) Epitope-specific antibody output generated by GC-exiting plasma cells weighted by associated affinities. In panels O-P, each point represents individual GCs, boxes represent the middle $50\%$ of the data, with the centre lines and diamonds as the median and the mean, respectively. Means (lines) and standard deviations (shaded areas) were calculated across $48$ simulations. Colored boxes in A represent classes of the frequencies and affinities of naive B cells and do not reflect actual values or scale. P-values were obtained from the two-sided non-parametric Wilcoxon Rank-Sum (Mann-Whitney U) test, which was performed using the wilcox.test function in R and adjusted for multiple testing using the Benjamini-Hochberg approach. Statistical significance is indicated by asterisks ($^{*}\mathrm{P}< 0.05$, $^{**}\mathrm{P}< 0.01$, $^{***}\mathrm{P}< 0.001$).

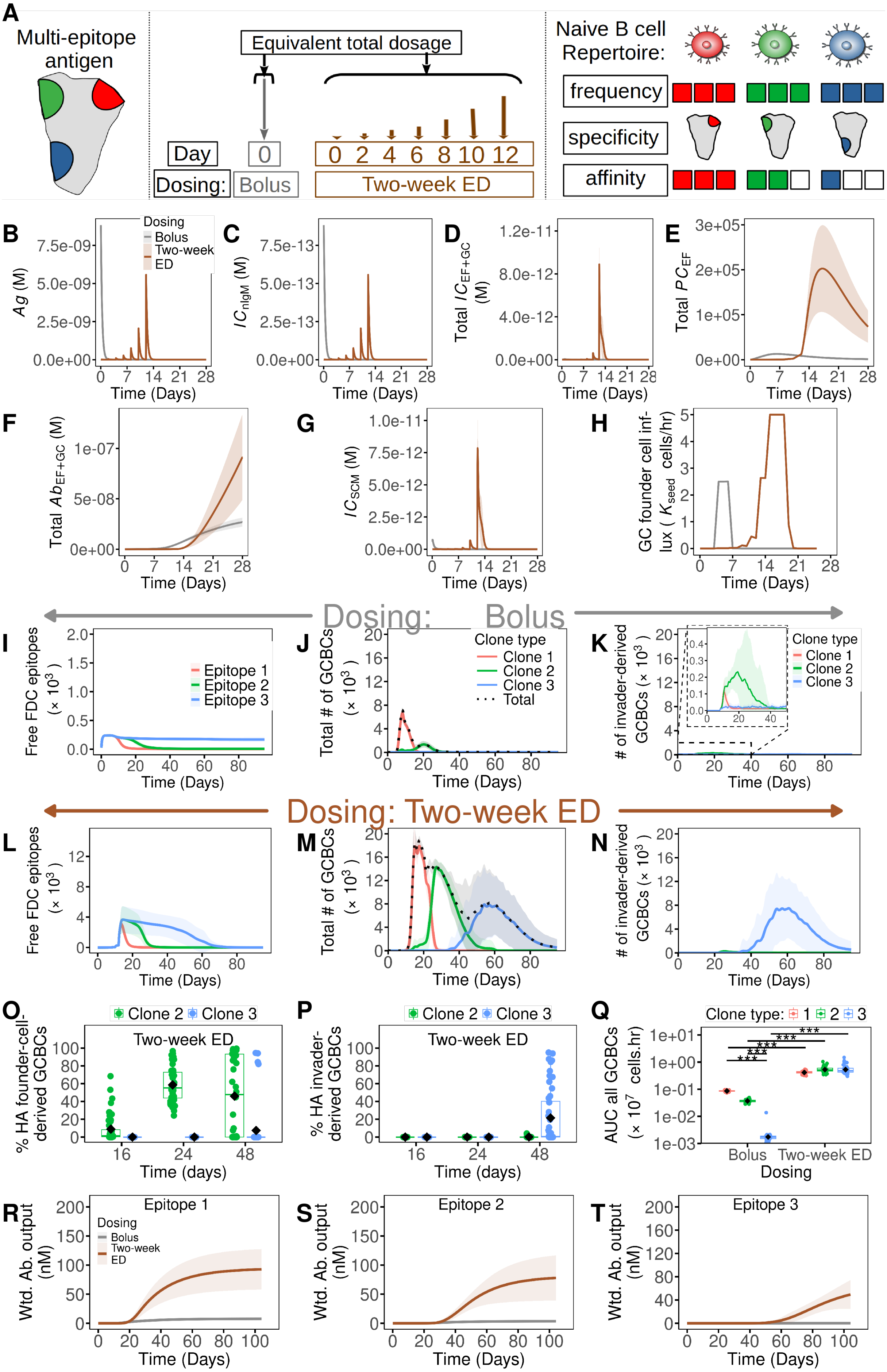

A
Multi-epitope antigen
Equivalent total dosage
Day
0
0 2 4 6 8 10 12
Dosing:
Bolus
Two-week ED
Naive B cell Repertoire:
frequency
specificity
affinity
B
$Ag$ (M)
7.5e-09
5.0e-09
2.5e-09
0.0e+00
0 7 14 21 28
Time (Days)
Dosing
Bolus
Two-week ED
C
$IC_{nIgM}$ (M)
7.5e-13
5.0e-13
2.5e-13
0.0e+00
0 7 14 21 28
Time (Days)
D
Total $IC_{EF+GC}$ (M)
1.2e-11
8.0e-12
4.0e-12
0.0e+00
0 7 14 21 28
Time (Days)
E
Total $PC_{EF}$
3e+05
2e+05
1e+05
0e+00
0 7 14 21 28
Time (Days)
F
Total $Ab_{EF+GC}$ (M)
1e-07
5e-08
0e+00
0 7 14 21 28
Time (Days)
G
$IC_{SCM}$ (M)
1.0e-11
7.5e-12
5.0e-12
2.5e-12
0.0e+00
0 7 14 21 28
Time (Days)
H
GC founder cell inf-lux ( $K_{seed}$ cells/hr)
5
4
3
2
1
0
0 7 14 21 28
Time (Days)
Dosing: Bolus
I
Free FDC epitopes ($\times 10^3$)
2.0
1.5
1.0
0.5
0.0
0 20 40 60 80
Time (Days)
Epitope 1
Epitope 2
Epitope 3
J
Total # of GCBCs ($\times 10^3$)
20
16
12
8
4
0
0 20 40 60 80
Time (Days)
Clone type
Clone 1
Clone 2
Clone 3
Total
K
# of invader-derived GCBCs ($\times 10^3$)
20
16
12
8
4
0
0 20 40 60 80
Time (Days)
0.4
0.3
0.2
0.1
0.0
0 20 40
Clone type
Clone 1
Clone 2
Clone 3
Dosing: Two-week ED
L
Free FDC epitopes ($\times 10^3$)
12
8
4
0
0 20 40 60 80
Time (Days)
M
Total # of GCBCs ($\times 10^3$)
20
16
12
8
4
0
0 20 40 60 80
Time (Days)
N
# of invader-derived GCBCs ($\times 10^3$)
20
16
12
8
4
0
0 20 40 60 80
Time (Days)
O
Clone 2
Clone 3
Two-week ED
% HA founder-cell-derived GCBCs
100
80
60
40
20
0
16 24 48
Time (days)
P
Clone 2
Clone 3
Two-week ED
% HA invader-derived GCBCs
100
80
60
40
20
0
16 24 48
Time (days)
Q
Clone type: 1 2 3
AUC all GCBCs ($\times 10^7$ cells.hr)
1e+01
1e+00
1e-01
1e-02
1e-03
***
***
***
***
***
Bolus
Two-week ED
Dosing
R
Epitope 1
Wtd. Ab. output (nM)
200
150
100
50
0
0 20 40 60 80 100
Time (Days)
Dosing
Bolus
Two-week ED
S
Epitope 2
Wtd. Ab. output (nM)
200
150
100
50
0
0 20 40 60 80 100
Time (Days)
T
Epitope 3
Wtd. Ab. output (nM)
200
160
120
80
40
0
0 20 40 60 80 100
Time (Days)

Figure S17: **Simulations in Fig.5 performed with decreased production rate ($-50\%$) of $PC_{\mathrm{EF}}$.** (A) Simulation schematic: the three distinct clones constituting the naive B cell repertoire had equal frequencies with distinct epitope specificities and affinities as low ($10\,\mu\mathrm{M}$), intermediate ($0.33\,\mu\mathrm{M}$) or high ($0.1\,\mu\mathrm{M}$). Simulation outputs for bolus and two-week ED immunisation: (B) Free antigen in circulation, (C) ICs formed with nIgMs ($IC_{\mathrm{nIgM}}$), (D) Total ICs formed with antibodies generated by extrafollicular and GC-derived plasma cells ($IC_{\mathrm{EF+GC}}$), (E) Number of B cells in the extrafollicular plasma cell state ($PC_{\mathrm{EF}}$), (F) Antibodies generated by extrafollicular and GC-derived plasma cells ($Ab_{\mathrm{EF+GC}}$), (G) ICs presented by SCS-M$\Phi$ ($IC_{\mathrm{SCM}}$), (H) Influx rate of GC founder B cells ($K_{\mathrm{seed}}$), (I and L) Normalized free FDC epitopes, (J and M) Total GC B cells (derived from founder and invader B cells), (K and N) Number of invader-derived GC B cells, % of high affinity ($\leq 0.007\,\mu\mathrm{M}$) GC B cells derived from clones $2$ and $3$ that are seeded by (O) founder or (P) invader B cells, (Q) AUC of all GC B cells over time and (R-T) Epitope-specific antibody output generated by GC-exiting plasma cells weighted by associated affinities. In panels O-P, each point represents individual GCs, boxes represent the middle $50\%$ of the data, with the centre lines and diamonds as the median and the mean, respectively. Means (lines) and standard deviations (shaded areas) were calculated across $48$ simulations. Colored boxes in A represent classes of the frequencies and affinities of naive B cells and do not reflect actual values or scale. P-values were obtained from the two-sided non-parametric Wilcoxon Rank-Sum (Mann-Whitney U) test, which was performed using the wilcox.test function in R and adjusted for multiple testing using the Benjamini-Hochberg approach. Statistical significance is indicated by asterisks ($^{*}$P$< 0.05$, $^{**}$P$< 0.01$, $^{***}$P$< 0.001$).

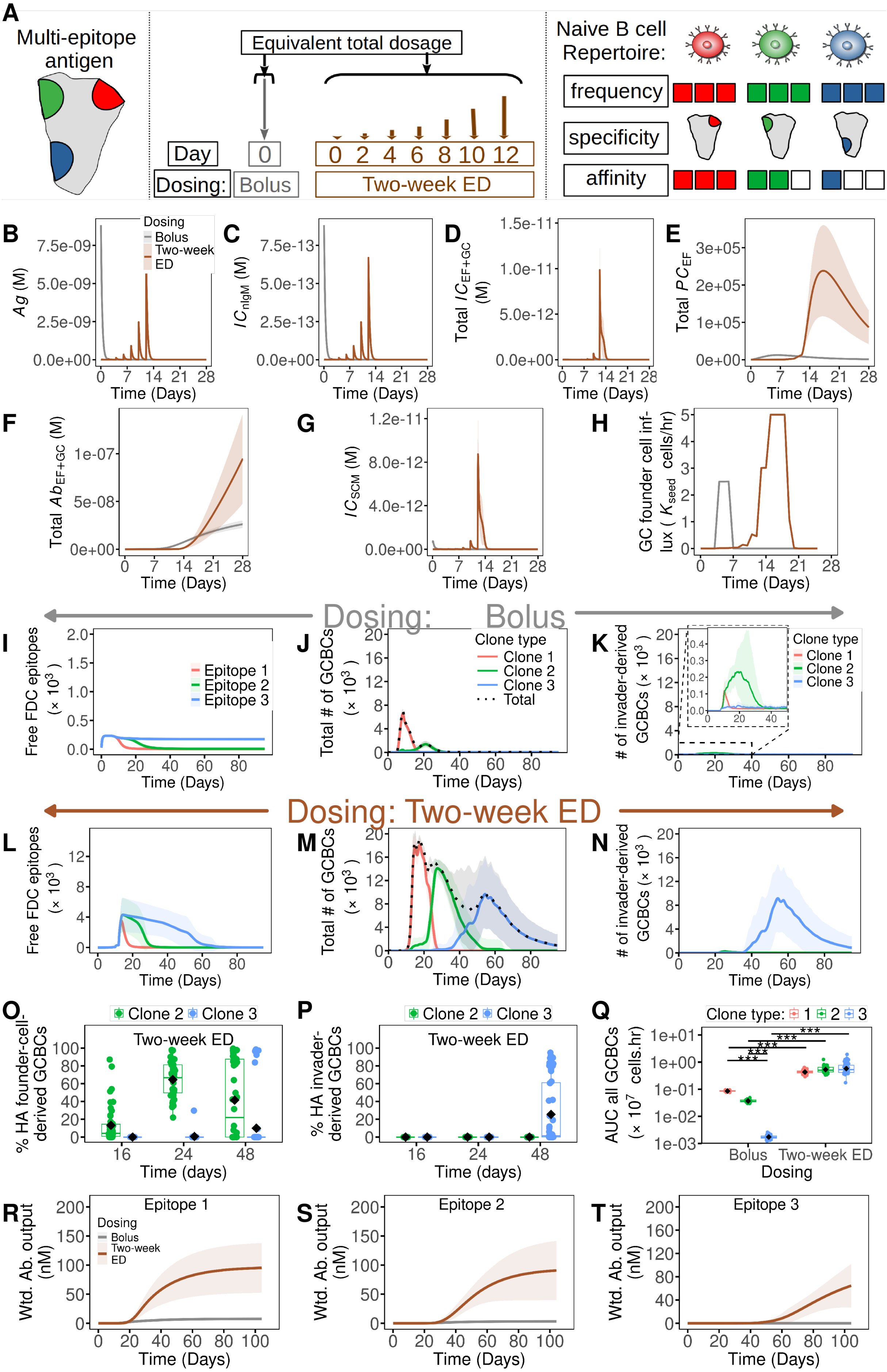

A
Multi-epitope antigen
Equivalent total dosage
Day
0
0 2 4 6 8 10 12
Dosing:
Bolus
Two-week ED
Naive B cell Repertoire:
frequency
specificity
affinity
B
$Ag$ (M)
7.5e-09
5.0e-09
2.5e-09
0.0e+00
Dosing
Bolus
Two-week ED
0 7 14 21 28
Time (Days)
C
$IC_{nIgM}$ (M)
7.5e-13
5.0e-13
2.5e-13
0.0e+00
0 7 14 21 28
Time (Days)
D
Total $IC_{EF+GC}$ (M)
1.5e-11
1.0e-11
5.0e-12
0.0e+00
0 7 14 21 28
Time (Days)
E
Total $PC_{EF}$
3e+05
2e+05
1e+05
0e+00
0 7 14 21 28
Time (Days)
F
Total $Ab_{EF+GC}$ (M)
1e-07
5e-08
0e+00
0 7 14 21 28
Time (Days)
G
$IC_{SCM}$ (M)
1.2e-11
8.0e-12
4.0e-12
0.0e+00
0 7 14 21 28
Time (Days)
H
GC founder cell influx ($K_{seed}$ cells/hr)
5
4
3
2
1
0
0 7 14 21 28
Time (Days)
Dosing: Bolus
I
Free FDC epitopes ($\times 10^3$)
2.0
1.5
1.0
0.5
0.0
Epitope 1
Epitope 2
Epitope 3
0 20 40 60 80
Time (Days)
J
Total # of GCBCs ($\times 10^3$)
20
16
12
8
4
0
Clone type
Clone 1
Clone 2
Clone 3
Total
0 20 40 60 80
Time (Days)
K
# of invader-derived GCBCs ($\times 10^3$)
20
16
12
8
4
0
0.4
0.3
0.2
0.1
0.0
0 20 40
Clone type
Clone 1
Clone 2
Clone 3
0 20 40 60 80
Time (Days)
Dosing: Two-week ED
L
Free FDC epitopes ($\times 10^3$)
12
8
4
0
0 20 40 60 80
Time (Days)
M
Total # of GCBCs ($\times 10^3$)
20
16
12
8
4
0
0 20 40 60 80
Time (Days)
N
# of invader-derived GCBCs ($\times 10^3$)
20
16
12
8
4
0
0 20 40 60 80
Time (Days)
O
Clone 2
Clone 3
Two-week ED
% HA founder-cell-derived GCBCs
100
80
60
40
20
0
16 24 48
Time (days)
P
Clone 2
Clone 3
Two-week ED
% HA invader-derived GCBCs
100
80
60
40
20
0
16 24 48
Time (days)
Q
Clone type: 1 2 3
AUC all GCBCs ($\times 10^7$ cells.hr)
1e+01
1e+00
1e-01
1e-02
1e-03
***
***
***
***
***
Bolus
Two-week ED
Dosing
R
Epitope 1
Wtd. Ab. output (nM)
200
150
100
50
0
Dosing
Bolus
Two-week ED
0 20 40 60 80 100
Time (Days)
S
Epitope 2
Wtd. Ab. output (nM)
200
150
100
50
0
0 20 40 60 80 100
Time (Days)
T
Epitope 3
Wtd. Ab. output (nM)
200
160
120
80
40
0
0 20 40 60 80 100
Time (Days)

Figure S18: **Simulations in Fig.5 performed with increased production rate ($+50\%$) of $PC_{\mathrm{EF}}$.** (A) Simulation schematic: the three distinct clones constituting the naive B cell repertoire had equal frequencies with distinct epitope specificities and affinities as low ($10\,\mu\mathrm{M}$), intermediate ($0.33\,\mu\mathrm{M}$) or high ($0.1\,\mu\mathrm{M}$). Simulation outputs for bolus and two-week ED immunisation: (B) Free antigen in circulation, (C) ICs formed with nIgMs ($IC_{\mathrm{nIgM}}$), (D) Total ICs formed with antibodies generated by extrafollicular and GC-derived plasma cells ($IC_{\mathrm{EF+GC}}$), (E) Number of B cells in the extrafollicular plasma cell state ($PC_{\mathrm{EF}}$), (F) Antibodies generated by extrafollicular and GC-derived plasma cells ($Ab_{\mathrm{EF+GC}}$), (G) ICs presented by SCS-M$\Phi$ ($IC_{\mathrm{SCM}}$), (H) Influx rate of GC founder B cells ($K_{\mathrm{seed}}$), (I and L) Normalized free FDC epitopes, (J and M) Total GC B cells (derived from founder and invader B cells), (K and N) Number of invader-derived GC B cells, % of high affinity ($\leq 0.007\,\mu\mathrm{M}$) GC B cells derived from clones $2$ and $3$ that are seeded by (O) founder or (P) invader B cells, (Q) AUC of all GC B cells over time and (R-T) Epitope-specific antibody output generated by GC-exiting plasma cells weighted by associated affinities. In panels O-P, each point represents individual GCs, boxes represent the middle $50\%$ of the data, with the centre lines and diamonds as the median and the mean, respectively. Means (lines) and standard deviations (shaded areas) were calculated across $48$ simulations. Colored boxes in A represent classes of the frequencies and affinities of naive B cells and do not reflect actual values or scale. P-values were obtained from the two-sided non-parametric Wilcoxon Rank-Sum (Mann-Whitney U) test, which was performed using the wilcox.test function in R and adjusted for multiple testing using the Benjamini-Hochberg approach. Statistical significance is indicated by asterisks ($^{*}$P$< 0.05$, $^{**}$P$< 0.01$, $^{***}$P$< 0.001$).

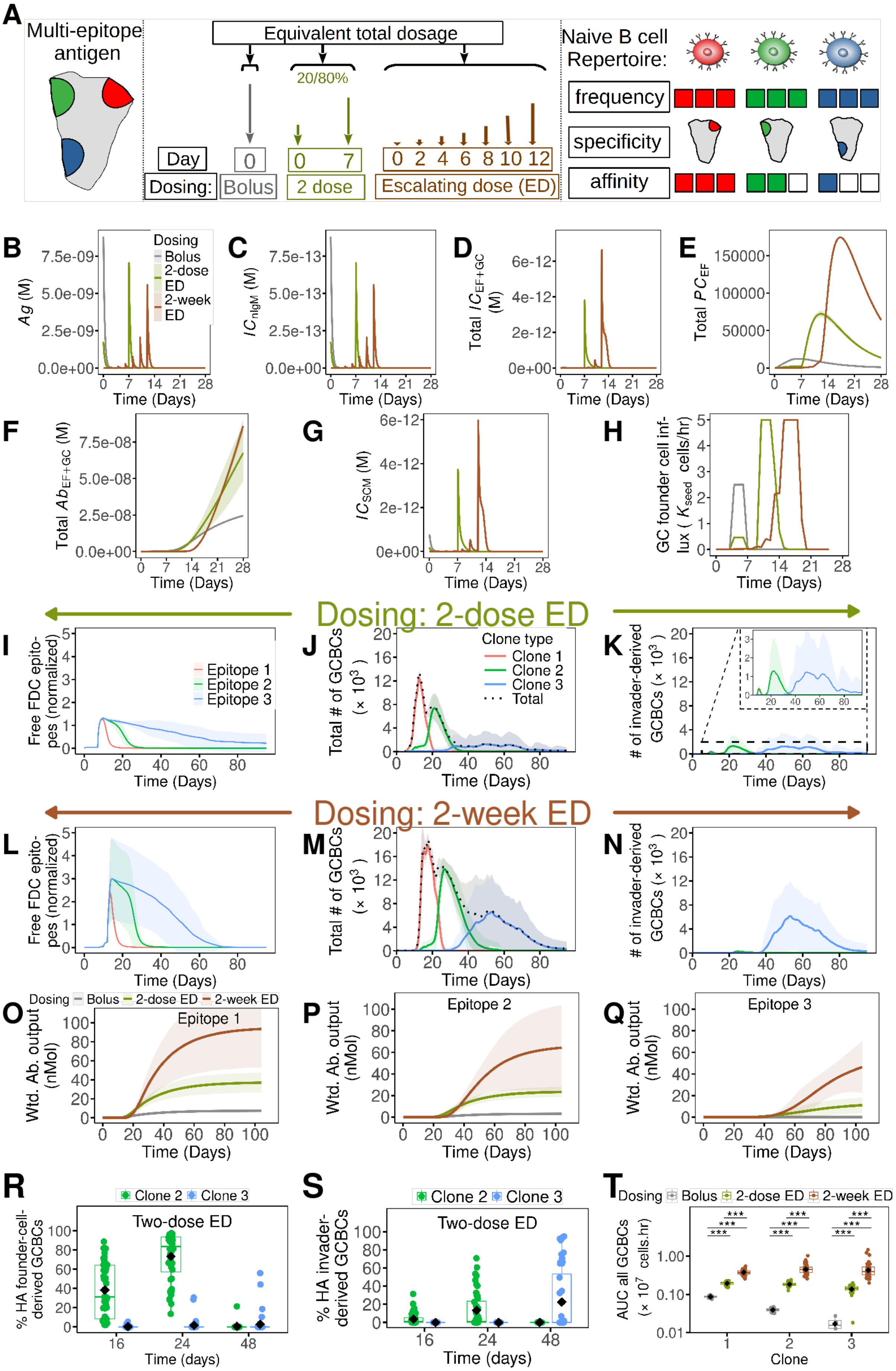

A
Multi-epitope antigen
Equivalent total dosage
20/80%
Day
0
0 7
0 2 4 6 8 10 12
Dosing:
Bolus
2 dose
Escalating dose (ED)
Naive B cell Repertoire:
frequency
specificity
affinity
B
$Ag$ (M)
7.5e-09
5.0e-09
2.5e-09
0.0e+00
Dosing
Bolus
2-dose ED
2-week ED
0 7 14 21 28
Time (Days)
C
$IC_{nIgM}$ (M)
7.5e-13
5.0e-13
2.5e-13
0.0e+00
0 7 14 21 28
Time (Days)
D
Total $IC_{EF+GC}$ (M)
6e-12
4e-12
2e-12
0e+00
0 7 14 21 28
Time (Days)
E
Total $PC_{EF}$
150000
100000
50000
0
0 7 14 21 28
Time (Days)
F
Total $Ab_{EF+GC}$ (M)
7.5e-08
5.0e-08
2.5e-08
0.0e+00
0 7 14 21 28
Time (Days)
G
$IC_{SCM}$ (M)
6e-12
4e-12
2e-12
0e+00
0 7 14 21 28
Time (Days)
H
GC founder cell influx ($K_{seed}$ cells/hr)
5 4 3 2 1 0
0 7 14 21 28
Time (Days)
Dosing: 2-dose ED
I
Free FDC epitopes (normalized)
5 4 3 2 1 0
Epitope 1
Epitope 2
Epitope 3
0 20 40 60 80
Time (Days)
J
Total # of GCBCs ($\times 10^3$)
20 16 12 8 4 0
Clone type
Clone 1
Clone 2
Clone 3
Total
0 20 40 60 80
Time (Days)
K
# of invader-derived GCBCs ($\times 10^3$)
20 16 12 8 4 0
3 2 1 0
20 40 60 80
0 20 40 60 80
Time (Days)
Dosing: 2-week ED
L
Free FDC epitopes (normalized)
5 4 3 2 1 0
0 20 40 60 80
Time (Days)
M
Total # of GCBCs ($\times 10^3$)
20 16 12 8 4 0
0 20 40 60 80
Time (Days)
N
# of invader-derived GCBCs ($\times 10^3$)
20 16 12 8 4 0
0 20 40 60 80
Time (Days)
O
Dosing Bolus 2-dose ED 2-week ED
Epitope 1
Wtd. Ab. output (nMol)
100 80 60 40 20 0
0 20 40 60 80 100
Time (Days)
P
Epitope 2
Wtd. Ab. output (nMol)
100 80 60 40 20 0
0 20 40 60 80 100
Time (Days)
Q
Epitope 3
Wtd. Ab. output (nMol)
100 80 60 40 20 0
0 20 40 60 80 100
Time (Days)
R
Clone 2 Clone 3
Two-dose ED
% HA founder-cell-derived GCBCs
100 80 60 40 20 0
16 24 48
Time (days)
S
Clone 2 Clone 3
Two-dose ED
% HA invader-derived GCBCs
100 80 60 40 20 0
16 24 48
Time (days)
T
Dosing Bolus 2-dose ED 2-week ED
AUC all GCBCs ($\times 10^7$ cells.hr)
1.00
0.10
0.01
*** *** ***
*** *** ***
*** *** ***
1 2 3
Clone

Figure S19: ***In silico* two-dose escalating dose (ED) immunisation increases antigen trafficking to FDCs and GC B cell responses targeting subdominant epitopes.** (A) Simulation schematic: the three distinct clones constituting the naive B cell repertoire had equal frequencies with distinct epitope specificities and affinities as low ($10\,\mu\mathrm{M}$), intermediate ($1\,\mu\mathrm{M}$) or high ($0.1\,\mu\mathrm{M}$). Simulation outputs for the two-dose and the two-week ED immunisation: (B) Free antigen in circulation, (C) ICs formed with nIgMs ($IC_{\mathrm{nIgM}}$), (D) Total ICs formed with antibodies generated by extrafollicular and GC-derived plasma cells ($IC_{\mathrm{EF+GC}}$), (E) Number of B cells in the extrafollicular plasma cell state ($PC_{\mathrm{EF}}$), (F) Antibodies generated by extrafollicular and GC-derived plasma cells ($Ab_{\mathrm{EF+GC}}$), (G) ICs presented by SCS-M$\Phi$ ($IC_{\mathrm{SCM}}$), (H) Influx rate of GC founder B cells ($K_{\mathrm{seed}}$), (I and L) Normalized free FDC epitopes, (J and M) Total GC B cells (derived from founder and invader B cells), (K and N) Number of invader-derived GC B cells, % of high affinity ($\leq 0.007\,\mu\mathrm{M}$) GC B cells derived from clones $2$ and $3$ that are seeded by (O) founder or (P) invader B cells, (Q) AUC of all GC B cells over time and (R-T) Epitope-specific antibody output generated by GC-exiting plasma cells weighted by associated affinities. In panels O-P, each point represents individual GCs, boxes represent the middle $50\%$ of the data, with the centre lines and diamonds as the median and the mean, respectively. Means (lines) and standard deviations (shaded areas) were calculated across $48$ simulations. Colored boxes in A represent classes of the frequencies and affinities of naive B cells and do not reflect actual values or scale. P-values were obtained from the two-sided non-parametric Wilcoxon Rank-Sum (Mann-Whitney U) test, which was performed using the wilcox.test function in R and adjusted for multiple testing using the Benjamini-Hochberg approach. Statistical significance is indicated by asterisks ($^{*}$P$< 0.05$, $^{**}$P$< 0.01$, $^{***}$P$< 0.001$).

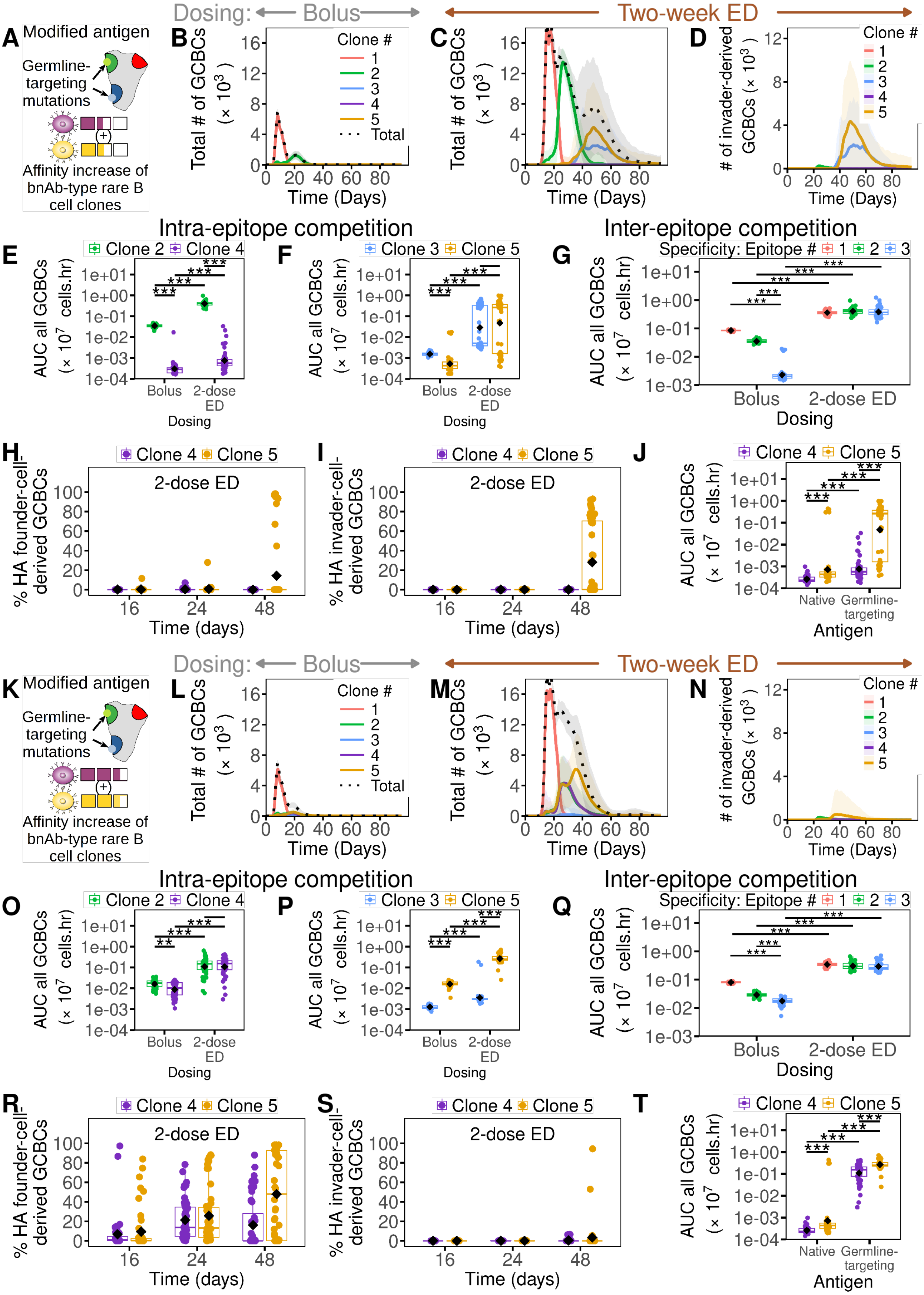

Dosing: Bolus
Two-week ED
A
Modified antigen
Germline-targeting mutations
Affinity increase of bnAb-type rare B cell clones
B
Total # of GCBCs ($\times 10^3$)
0 4 8 12 16
Time (Days)
0 20 40 60 80
Clone #
1
2
3
4
5
Total
C
Total # of GCBCs ($\times 10^3$)
0 4 8 12 16
Time (Days)
0 20 40 60 80
D
# of invader-derived GCBCs ($\times 10^3$)
0 4 8 12
Time (Days)
0 20 40 60 80
Clone #
1
2
3
4
5
Intra-epitope competition
Inter-epitope competition
E
Clone 2 Clone 4
AUC all GCBCs ($\times 10^7$ cells.hr)
1e+01 1e+00 1e-01 1e-02 1e-03 1e-04
*** *** *** ***
Bolus 2-dose ED
Dosing
F
Clone 3 Clone 5
AUC all GCBCs ($\times 10^7$ cells.hr)
1e+01 1e+00 1e-01 1e-02 1e-03 1e-04
*** *** ***
Bolus 2-dose ED
Dosing
G
Specificity: Epitope # 1 2 3
AUC all GCBCs ($\times 10^7$ cells.hr)
1e+01 1e+00 1e-01 1e-02 1e-03
*** *** *** *** ***
Bolus 2-dose ED
Dosing
H
Clone 4 Clone 5
2-dose ED
% HA founder-cell-derived GCBCs
0 20 40 60 80 100
16 24 48
Time (days)
I
Clone 4 Clone 5
2-dose ED
% HA invader-cell-derived GCBCs
0 20 40 60 80 100
16 24 48
Time (days)
J
Clone 4 Clone 5
AUC all GCBCs ($\times 10^7$ cells.hr)
1e+01 1e+00 1e-01 1e-02 1e-03 1e-04
*** *** *** ***
Native Germline-targeting
Antigen
Dosing: Bolus
Two-week ED
K
Modified antigen
Germline-targeting mutations
Affinity increase of bnAb-type rare B cell clones
L
Total # of GCBCs ($\times 10^3$)
0 4 8 12 16
Time (Days)
0 20 40 60 80
Clone #
1
2
3
4
5
Total
M
Total # of GCBCs ($\times 10^3$)
0 4 8 12 16
Time (Days)
0 20 40 60 80
N
# of invader-derived GCBCs ($\times 10^3$)
0 4 8 12
Time (Days)
0 20 40 60 80
Clone #
1
2
3
4
5
Intra-epitope competition
Inter-epitope competition
O
Clone 2 Clone 4
AUC all GCBCs ($\times 10^7$ cells.hr)
1e+01 1e+00 1e-01 1e-02 1e-03 1e-04
** *** ***
Bolus 2-dose ED
Dosing
P
Clone 3 Clone 5
AUC all GCBCs ($\times 10^7$ cells.hr)
1e+01 1e+00 1e-01 1e-02 1e-03 1e-04
*** *** *** ***
Bolus 2-dose ED
Dosing
Q
Specificity: Epitope # 1 2 3
AUC all GCBCs ($\times 10^7$ cells.hr)
1e+01 1e+00 1e-01 1e-02 1e-03
*** *** *** *** ***
Bolus 2-dose ED
Dosing
R
Clone 4 Clone 5
2-dose ED
% HA founder-cell-derived GCBCs
0 20 40 60 80 100
16 24 48
Time (days)
S
Clone 4 Clone 5
2-dose ED
% HA invader-cell-derived GCBCs
0 20 40 60 80 100
16 24 48
Time (days)
T
Clone 4 Clone 5
AUC all GCBCs ($\times 10^7$ cells.hr)
1e+01 1e+00 1e-01 1e-02 1e-03 1e-04
*** *** *** ***
Native Germline-targeting
Antigen

Figure S20: ***In silico* GC B cell responses consisting of bnAb lineages generated by the two-week ED and bolus immunisation using germline-targeting antigen (related to Fig.6).** The naive B cell repertoire was assumed to consist of three non-bnAb-type clones (clones $1$, $2$ and $3$) which had equal frequencies and distinct epitope specificities and affinities as low ($10\,\mu\mathrm{M}$), intermediate ($1\,\mu\mathrm{M}$) or high ($0.1\,\mu\mathrm{M}$) and two bnAb-type clones, i.e., clones $4$ and $5$ with a $10$-fold lower frequency and specificity for epitopes $2$ and $3$, respectively. These two clones had (A-J) int. low affinity ($3.33\,\mu\mathrm{M}$) or (K-T) int. high affinity ($0.33\,\mu\mathrm{M}$) for germline-targeting antigen. (A and K) Simulation schematic. Simulation outputs for bolus and the two-week ED immunisation: (B, C, L and M) Total GC B cells (derived from founder and invader B cells), (D and N) Number of invader-derived GC B cells, (E and O) AUC of GC B cells specific for epitope $2$ (clones $2$ and $4$) and (F and P) epitope $3$ (clones $3$ and $5$), (G and Q) AUCs of all GC B cells classified by epitope specificity, % of high affinity ($\leq 0.007\,\mu\mathrm{M}$) GC B cells derived from clones $4$ and $5$ that are seeded by (H and R) founder or (I and S) invader B cells and (J and T) AUC of bnAb-type GC B cells generated by the two-week ED immunisation for native-like (from Fig.6) or germline-targeting antigen. In panels E-J and O-T, each point represents individual GCs, boxes represent the middle $50\%$ of the data, with the centre lines and diamonds as the median and the mean, respectively. Means (lines) and standard deviations (shaded areas) were calculated across $48$ simulations. Colored boxes in A and K represent classes of the frequencies and affinities of naive B cells and do not reflect actual values or scale. P-values were obtained from the two-sided non-parametric Wilcoxon Rank-Sum (Mann-Whitney U) test, which was performed using the wilcox.test function in R and adjusted for multiple testing using the Benjamini-Hochberg approach. Statistical significance is indicated by asterisks ($^{*}P < 0.05$, $^{**}P < 0.01$, $^{***}P < 0.001$).

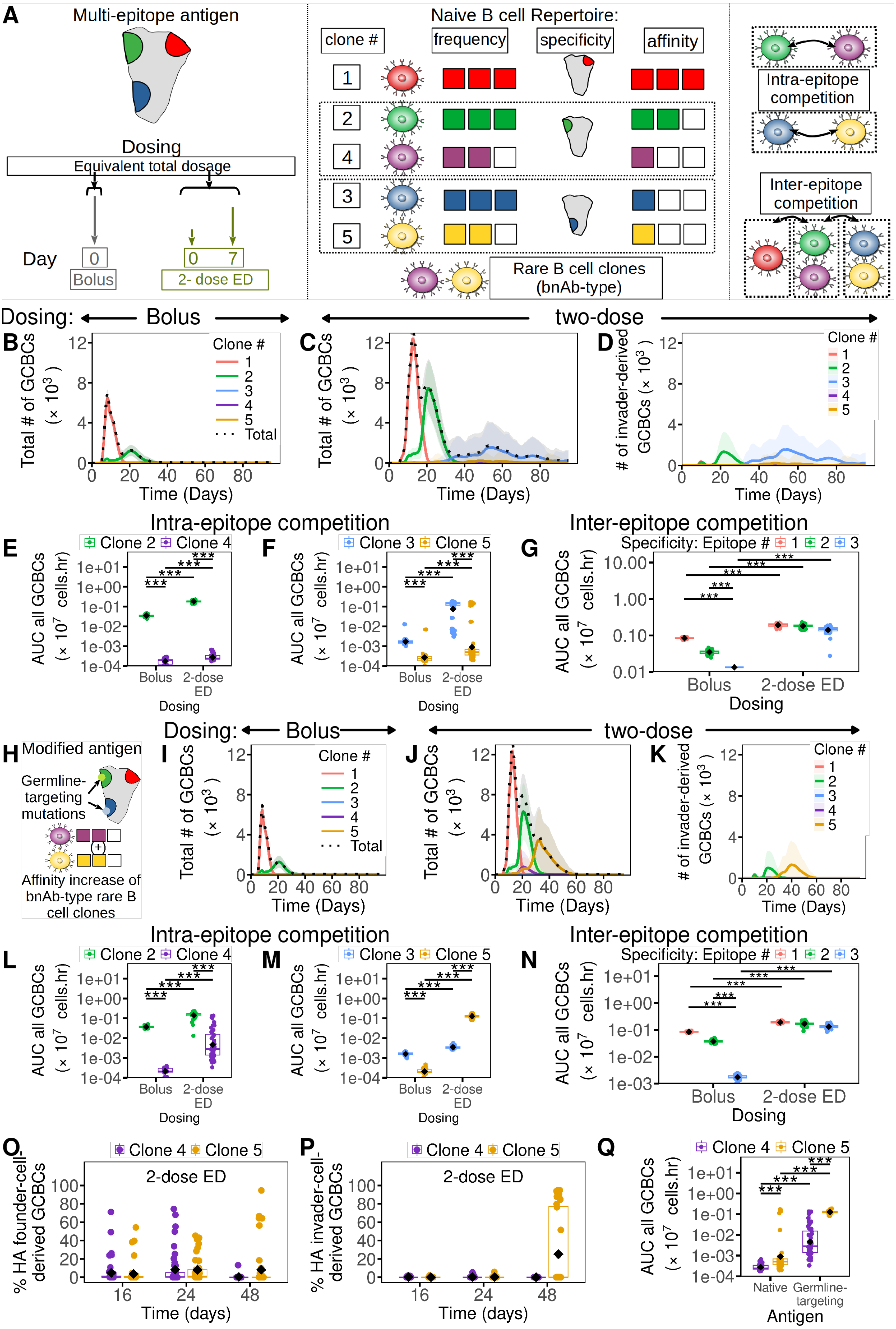

A
Multi-epitope antigen
Dosing
Equivalent total dosage
Day
0
Bolus
0 7
2- dose ED
Naive B cell Repertoire:
clone #
frequency
specificity
affinity
1
2
4
3
5
Rare B cell clones (bnAb-type)
Intra-epitope competition
Inter-epitope competition
Dosing: Bolus
two-dose
B
Total # of GCBCs ($\times 10^3$)
12 8 4 0
0 20 40 60 80
Time (Days)
Clone #
1
2
3
4
5
Total
C
Total # of GCBCs ($\times 10^3$)
12 8 4 0
0 20 40 60 80
Time (Days)
D
# of invader-derived GCBCs ($\times 10^3$)
12 8 4 0
0 20 40 60 80
Time (Days)
Clone #
1
2
3
4
5
Intra-epitope competition
E
Clone 2 Clone 4
AUC all GCBCs ($\times 10^7$ cells.hr)
1e+01 1e+00 1e-01 1e-02 1e-03 1e-04
*** *** *** ***
Bolus 2-dose ED
Dosing
F
Clone 3 Clone 5
AUC all GCBCs ($\times 10^7$ cells.hr)
1e+01 1e+00 1e-01 1e-02 1e-03 1e-04
*** *** *** ***
Bolus 2-dose ED
Dosing
Inter-epitope competition
G
Specificity: Epitope # 1 2 3
AUC all GCBCs ($\times 10^7$ cells.hr)
10.00 1.00 0.10 0.01
*** *** *** *** ***
Bolus 2-dose ED
Dosing
H
Modified antigen
Germline-targeting mutations
+
Affinity increase of bnAb-type rare B cell clones
Dosing: Bolus
two-dose
I
Total # of GCBCs ($\times 10^3$)
12 8 4 0
0 20 40 60 80
Time (Days)
Clone #
1
2
3
4
5
Total
J
Total # of GCBCs ($\times 10^3$)
12 8 4 0
0 20 40 60 80
Time (Days)
K
# of invader-derived GCBCs ($\times 10^3$)
12 8 4 0
0 20 40 60 80
Time (Days)
Clone #
1
2
3
4
5
Intra-epitope competition
L
Clone 2 Clone 4
AUC all GCBCs ($\times 10^7$ cells.hr)
1e+01 1e+00 1e-01 1e-02 1e-03 1e-04
*** *** *** ***
Bolus 2-dose ED
Dosing
M
Clone 3 Clone 5
AUC all GCBCs ($\times 10^7$ cells.hr)
1e+01 1e+00 1e-01 1e-02 1e-03 1e-04
*** *** *** ***
Bolus 2-dose ED
Dosing
Inter-epitope competition
N
Specificity: Epitope # 1 2 3
AUC all GCBCs ($\times 10^7$ cells.hr)
1e+01 1e+00 1e-01 1e-02 1e-03
*** *** *** *** ***
Bolus 2-dose ED
Dosing
O
Clone 4 Clone 5
2-dose ED
% HA founder-cell-derived GCBCs
100 80 60 40 20 0
16 24 48
Time (days)
P
Clone 4 Clone 5
2-dose ED
% HA invader-cell-derived GCBCs
100 80 60 40 20 0
16 24 48
Time (days)
Q
Clone 4 Clone 5
AUC all GCBCs ($\times 10^7$ cells.hr)
1e+01 1e+00 1e-01 1e-02 1e-03 1e-04
*** *** *** ***
Native Germline-targeting
Antigen
